# A consensus kinetic model for yeast alcohol dehydrogenase ADH1

**DOI:** 10.64898/2026.12.17.775023

**Authors:** Daniel G. Olson

**Affiliations:** Thayer School of Engineering, Dartmouth College, Hanover, NH, USA

**Keywords:** *Saccharomyces cerevisiae*, alcohol dehydrogenase 1 (ADH1), enzyme kinetics, ordered Bi-Bi mechanism, Haldane relation, equilibrium constant, eQuilibrator, BioModels, STRENDA

## Abstract

Yeast alcohol dehydrogenase 1 (*Saccharomyces cerevisiae* ADH1, EC 1.1.1.1; UniProt P00330) is one of the most studied enzymes in biochemistry. Yet its published kinetic data remain hard to combine because papers use different rate equations, different ways of counting active sites, poorly characterized commercial enzyme lots, and narrow assay conditions. Here, 57 primary and secondary yeast ADH1 studies (1954–2024) were synthesized into a thermodynamically consistent consensus kinetic model (ADH1_Sc). The model predicts forward and reverse reaction rates across pH 6.0–9.2 and 15–43 °C (with temperature scaling anchored to pH 7.05 data and inhibition terms fitted at 25–30 °C). Primary studies were graded for experimental quality, and a consensus equilibrium constant (K_eq_) and reaction enthalpy were reconciled against the NIST and eQuilibrator databases. Diagnostic checks combining the Haldane relation with Ordered Bi-Bi physical bounds were used to spot inconsistent parameter sets. Published kinetic constants and primary rate curves were converted into uniform Cleland notation and adjusted to common pH and temperature conditions. Existing kinetic models were then benchmarked, high-ethanol inhibition was refined, and the inhibition terms were globally refitted to digitized historical rate data. Near the standard assay conditions (neutral pH, 25–30 °C, moderate ethanol), ADH1_Sc improves modestly on existing reversible models (∼10% vs. 13–22% RMS fold error). Its largest gains appear outside that narrow window, across varying pH, temperature, equilibria, and high ethanol concentrations (23% overall RMS fold error vs. 67–108% for existing models). The Antimony and SBML models are provided alongside curated datasets. In addition, open experimental questions are identified, and practical guidelines for ADH assays, global fitting, and expected reproducibility are provided.

## 1. Introduction

Alcohol dehydrogenase from baker’s yeast (*Saccharomyces cerevisiae* ADH1; gene ADH1/ ADC1, systematic name YOL086C; EC 1.1.1.1; UniProt P00330) catalyzes the reversible nicotinamide-dependent interconversion of acetaldehyde and ethanol:

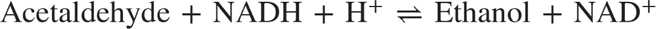

Because *S. cerevisiae* relies heavily on alcoholic fermentation even under aerobic glucose excess (the Crabtree effect), ADH1 is an abundant constitutive cytoplasmic enzyme that regenerates NAD⁺ to sustain glycolysis [1,2]. Structurally, yeast ADH1 is a homotetramer of 347-residue subunits, with a subunit molecular mass of 36,760 Da (147,040 Da per tetramer) [3] and two tetrahedral zinc ions per subunit. Each subunit holds one catalytic zinc (coordinated by Cys44, His67, Cys154, and either substrate/water or Glu68) and one structural zinc (coordinated by four cysteines) [2]. Throughout this work, residue numbers follow the canonical UniProt P00330 precursor sequence starting at Met1 for consistency with protein databases and systems-biology models [4]. Mature wild-type yeast ADH1 lacks the initiator methionine and starts with N-terminal Acetyl-Ser1 (Ser2 in P00330), so literature using mature numbering shifts positions down by 1 and reports a 347-residue length instead of UniProt’s 348 residues [3,5–8]. Although several detailed reviews cover the structure and mechanism of yeast ADH1 [1,2,9,10], none provide a unified quantitative comparison of the historical kinetic literature in a form directly usable by non-specialists or pathway modelers. Biochemists have long agreed on the elementary reaction steps of yeast ADH1, which are usually simplified into a reversible Ordered Bi-Bi steady-state rate law. However, those simplifications were typically justified one at a time instead of tested together, and published parameter sets across laboratories have never been reconciled. This work unites existing studies into consensus kinetic constants and an executable model that predicts yeast ADH1 rates across a wide range of pH, temperature, and substrate conditions.

### 1.1 Seven decades of yeast ADH1 enzymology

Quantitative enzymology of yeast ADH began with Racker’s crystallization of the baker’s yeast enzyme [11] and the landmark biophysical study of Hayes and Velick [12], who determined molecular weight, competitive NAD⁺/NADH binding by analytical ultracentrifugation, and an early direct equilibrium constant. Nygaard and Theorell [13] shortly thereafter introduced fluorometric initial-rate measurements to overcome the rapid approach to equilibrium during ethanol oxidation. A decisive mechanistic milestone arrived in 1963 when Wratten and Cleland [14] applied Cleland’s systematic product-inhibition formalism to establish the predominantly Ordered Bi-Bi mechanism of yeast ADH. Around the same time, Müller-Hill and Wallenfels [15] showed using biphasic rapid-depletion experiments at 0 °C that only free (unhydrated) acetaldehyde, and not its hydrated gem-diol form in water, acts as a substrate.

During the 1970s, two long-running research programs greatly expanded quantitative data on yeast ADH. At the University of Hull (UK), F. M. Dickinson and C. J. Dickenson published a large series of steady-state, stopped-flow, pH (4.9–9.9), temperature (14.8–43.5 °C), and product-inhibition studies using Dalziel’s φ-coefficient notation (their stopped-flow measurements also directly constrain individual binding and release rates for elementary-step models; Section 2.4.4) [16–23]. Concurrently, J. P. Klinman and colleagues probed the chemical hydride-transfer step by comparing reaction rates with hydrogen versus heavier deuterium isotopes (both on the substrate and in heavy water, D₂O) and across series of substituted aromatic substrates [24–28], while Cook and Cleland used pH-dependent isotope studies with 2-propanol and acetone to identify which catalytic steps limit the overall rate [29–31].

Following the cloning of the yeast ADH1 (ADC1) structural gene by genetic complementation [32], a major modern era opened in the late 1980s when B. V. Plapp’s laboratory at the University of Iowa expressed cloned, genetically defined *S. cerevisiae* ADH1, ADH2, and ADH3 isozymes in ADH-null yeast hosts [33–36]. Over nearly four decades, the Iowa group defined complete Cleland steady-state parameter sets, characterized dozens of active-site and coenzyme-binding mutants [37–45], and solved high-resolution X-ray crystal structures (PDB 4W6Z at 2.4 Å and 5ENV at 3.0 Å, superseding the earlier 2HCY coordinates) [3,7] followed by four single-particle cryo-EM structures (PDB 7KCQ, 7KJY, 7KC2, and 7KCB) [8].

### 1.2 Isozyme heterogeneity and the true identity of commercial Sigma A3263

Understanding of yeast ADH developed gradually as researchers separated yeast species and ADH isozymes and determined their amino acid sequences. This work eventually showed that commercial crystalline “baker’s yeast ADH” differs slightly from laboratory-strain *S. cerevisiae* ADH1. *S. cerevisiae* encodes four homologous medium-chain zinc-dependent alcohol dehydrogenases (ADH1, ADH2, ADH3, and ADH5) plus the evolutionarily distinct iron-activated-family isozyme ADH4 [1,2]. ADH1 is the constitutive fermentative isozyme, whereas ADH2 (differing from ADH1 at ∼15–24 residues, ∼95% sequence identity [6]) is glucose-repressed, exhibits ∼10–25-fold lower K_m_ values for ethanol and acetaldehyde, and displays 10–100-fold higher catalytic efficiency on branched, long-chain, and aromatic alcohols such as benzyl alcohol [33,46]. ADH3 is mitochondrial, while ADH4 and ADH5 are minor isozymes.

Commercial crystalline yeast ADH preparations, including the widely used Sigma A3263 and A7011 (note, that the A3263 version is free of bound NAD^+^ and NADH, which is preferred for enzyme cycling assays), Boehringer Mannheim, and Worthington Biochemicals preparations, are not pure *S. cerevisiae* ADH1. Early peptide sequencing of commercial yeast ADH by Jörnvall [5] and Wills and Jörnvall [6] noted minor sequence heterogeneity (mixed amino acids at specific positions) (such as Thr/Ile at position 236 in UniProt P00330 numbering) consistent with predominantly ADH1 plus variable ADH2-like material. Subsequently, Pal, Park, and Plapp [46] cloned and sequenced the *ADH1* gene from brewer’s yeast *Saccharomyces carlsbergensis* (GenBank FJ195977; also annotated as UniProt B6UQD0 in [8]) and performed LC/MS tryptic peptide mapping on a high-quality crystalline commercial yeast ADH preparation (while using Sigma and Boehringer preparations for electrophoresis and selected kinetic assays). They demonstrated that commercial yeast ADH matches the *S. carlsbergensis* ADH1 sequence at all four positions where it differs from laboratory *S. cerevisiae* ADH1 (**Table 1**): V59T, Q128E, Q148E, and I152V in canonical UniProt P00330 numbering (V58T, Q127E, Q147E, and I151V in mature Acetyl-Ser1 numbering [8,46]). Mass spectrometry of Sigma A3263 commercial yeast ADH confirmed intact homotetramer assembly (denaturing ESI-MS zinc-free subunit mass 36,751.5 Da ± 0.01%; nondenaturing holotetramer mass 147,541 ± 20 Da with 8 Zn²⁺, whose ±20–40 Da resolution is too coarse to distinguish the four single-residue *S. carlsbergensis* substitutions) [47], and Worthington commercial yeast ADH used for cryo-EM likewise matched the four-substitution *S. carlsbergensis* ADH1 sequence [8].

**Table 1.** Sequence and kinetic comparison of recombinant S. cerevisiae ADH1 and S. carlsbergensis ADH1 (commercial yeast ADH sequence) at pH 7.3, 30 °C (83 mM K-phosphate, 40 mM KCl, 0.25 mM EDTA).

| **Property / Constant** | ***S. cerevisiae* ADH1 ([36])** | ***S. carlsbergensis* ADH1 ([46])** | **Ratio (Scb / Sce)** |
|---|---|---|---|
| Sequence vs. SceADH1 | Reference (UniProt P00330) | 4 mutations: V59T, Q128E, Q148E, I152V (UniProt P00330 numbering; GenBank FJ195977) | 98.8% identical |
| V<sub>1</sub>, ethanol oxidation (s<sup>−1</sup>) | 360 | 480 | 1.3× |
| V<sub>2</sub>, acetaldehyde reduction (s<sup>−1</sup>) | 1800 | 3500 | 1.9× |
| K<sub>a</sub>, NAD<sup>+</sup> (µM) | 160 | 190 | 1.2× |
| K<sub>b</sub>, ethanol (mM) | 21 | 18 | 0.9× |
| K<sub>p</sub>, acetaldehyde (mM) | 0.74 | 1.08 | 1.5× |
| K<sub>q</sub>, NADH (µM) | 94 | 210 | 2.2× |
| K<sub>ia</sub>, NAD<sup>+</sup> (µM) | 950 | 1300 | 1.4× |
| K<sub>iq</sub>, NADH (µM) | 31 | 50 | 1.6× |

For ethanol and acetaldehyde, *S. carlsbergensis* ADH1 behaves very similarly to *S. cerevisiae* ADH1, differing by only ∼1.4-fold on average across all eight kinetic constants (ratios 0.86–2.2×, **Table 1**) [46]. Because commercial *S. carlsbergensis* ADH1 accounts for a substantial share of existing kinetic data (including the sole multi-temperature series), both variants were pooled in this synthesis. For aromatic or long-chain alcohols, the ∼3% ADH2 contamination typically present in commercial lots contributes roughly 75% of the observed benzyl-alcohol oxidation activity [46]. Consequently, classic aromatic-substrate and solvent-isotope studies that relied on commercial yeast ADH [24,26–28] may have measured mostly ADH2 instead of ADH1. For ethanol and acetaldehyde, however, this ∼3% ADH2 impurity has little effect because ADH1 dominates activity on the natural substrates. I therefore pooled kinetic parameters across published “yeast ADH1” preparations for historical continuity; as assay and modeling precision improve, future studies should eliminate this minor sequence variance by using purified recombinant *S. cerevisiae* ADH1.

### 1.3 Purpose of this study and intended audiences

This review was written to inform a broad range of audiences, including: **ADH enzymology specialists:** Researchers seeking a quantitative synthesis of published steady-state, pre-steady-state, and thermodynamic knowledge, remaining gaps in scientific understanding, and potential discrepancies among existing datasets. **Kinetic/pathway modelers and database curators:** Modelers who want curated, gold-standard datasets and validated Antimony/SBML models to incorporate into larger-scale models or to benchmark alternative modeling approaches. This group also includes curators of kinetic and thermodynamic resources (such as BRENDA, SABIO-RK, BioModels, eQuilibrator, and EnzymeML) seeking an audited case study of how thermodynamic outliers, active-site normalization differences, and unarchived primary data affect automated model reuse. **Multi-enzyme pathway engineers and coupled-assay developers:** Engineers and biochemists operating yeast ADH1 alongside other enzymes in multi-enzyme pathways or using ADH1 as a coupled-assay reagent across non-standard pH, temperature, high-substrate, or compromise-buffer conditions, who need to reliably predict ADH1 activity under a range of conditions. **Students and researchers new to yeast ADH1:** Investigators entering the field who want clear best practices for assay design, reagent handling, and global kinetic fitting, together with quantitative reproducibility benchmarks to judge whether newly collected data agree with gold-standard studies.

## 2. Results

### 2.1 Determining K_eq_ for thermodynamic consistency

A reversible kinetic model must satisfy the Haldane relationship so that net flux vanishes at the thermodynamic equilibrium regardless of starting substrate or product concentrations. For the ethanol-oxidation direction, the pH-independent equilibrium constant K_eq_ (dimensionally in M, reported below in picomolar, pM, where 1 pM = 10⁻¹² M) is defined in Eq. 1:

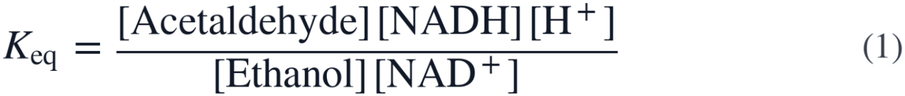

The apparent (dimensionless) equilibrium constant at a given pH (with K_eq_ in M) is given by Eq. 2:

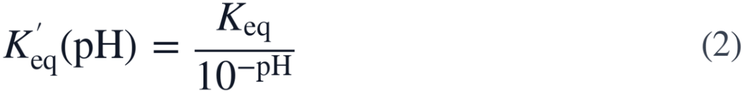

#### 2.1.1 Audit of experimental K_eq_ and reaction enthalpy measurements

Direct spectrophotometric equilibrium measurements of the yeast ADH reaction date back to Hayes and Velick [12], who reported K_eq_ = 13 ± 1 pM at 26 °C (pH 7.78–7.91 at low enzyme concentrations). Four years later, Bäcklin [48] carried out a detailed study across 15–35 °C, pH 7–10, and ionic strengths I = 0.05–0.75 M. He found K_eq_ = 9.8 pM at 25 °C and 12 pM at 30 °C (I = 0.1 M), confirmed pH invariance across pH 7–10, and showed that K_eq_ increases ∼1.6-fold as ionic strength rises from 0.05 to 0.75 M (to ∼11 pM at 25 °C, I = 0.25 M). Goldberg et al.’s NIST thermodynamic compilation both compiled these results and assigned letter grades (A-D) to various studies based on thermodynamic consistency [49,50]. Goldberg’s A–D letter grades were applied directly when evaluating equilibrium-constant measurements here, and the same multi-tier grading methodology was adapted to evaluate kinetic studies (Section 2.3).

#### 2.1.2 Identification and correction of a 2-fold error in eQuilibrator

Internally consistent thermodynamic calculations are important for many aspects of biochemical modeling. The eQuilibrator database uses a component contribution method, which estimates Gibbs energies from measured equilibrium constants where available and from fitted chemical group contributions otherwise, so that all estimates derive from one consistent set of formation energies and obey the first law of thermodynamics [51,52]. Values are reported with uncertainties and transformed to the specified pH, ionic strength, and pMg, but are fixed at 25 °C. The eQuilibrator database is widely used in the biochemical modeling community, and consistency with this database is important. Initial queries to equilibrator-api v0.6.0 (eQuilibrator 3.0) [52] predicted Δ_r_G′° = 18.1 ± 0.6 kJ mol⁻¹ at 25 °C, pH 7.5, and I = 0.25 M, corresponding to K_eq_ ≈ 21 pM. This is roughly 2-fold higher than Bäcklin’s Grade-A measurement of 11 pM (19.7 kJ mol⁻¹).

Inspecting eQuilibrator’s underlying component-contribution training report (equilibrator_adh_training_data.csv for the alcohol dehydrogenase reaction (KEGG reaction R00754: ethanol + NAD⁺ ⇌ acetaldehyde + NADH + H⁺) revealed the cause (**Supplementary Figure S1**). A cluster of erroneous high-pressure observations (K_eq_ values 200-700 fold higher than consensus) from a single 1989 paper (89JEE/SHI: Jee and Shin, Bull. Korean Chem. Soc. 10:50, 1989, as compiled in Goldberg 1999 and not independently verified from the original article [53]) pulled the global estimate downward by 1.80 kJ mol⁻¹. This discrepancy was subsequently identified by NIST, where the Jee and Shin entries were graded as grade D and explicitly noted that they *“are considered to be in error.”* [50]

Removing those outlier points analytically from the least-squares training weights shifted eQuilibrator’s transformed estimate at 25 °C, pH 7.5, and I = 0.25 M from 18.1 to 19.9 kJ mol⁻¹, yielding K_eq_ = 10.3 pM at 25 °C and I = 0.25 M (consistent with Bäcklin’s direct ∼11 pM measurement at I = 0.25 M; an extended Debye–Hückel fit across Bäcklin’s ionic-strength data gives 12.7 pM, **Figure 1B**). ADH1_Sc was anchored to this corrected eQuilibrator value (10.3 pM) to maintain direct compatibility with eQuilibrator and genome-scale thermodynamic workflows. (The upcoming eQuilibrator 4.0 release corrects this ADH equilibrium-constant error and adds entropy-based temperature scaling predicting Δ_r_H° = 37 ± 6 kJ mol⁻¹, or 38.3 kJ mol⁻¹ transformed at pH 7.5 and I = 0.25 M; E. Noor, personal communication.) An accurate value of reaction enthalpy (ΔH°) is needed to calculate K_eq_ at different temperatures. Bäcklin derived ΔH° ≈ 30 kJ mol⁻¹ from his van ’t Hoff slope [48], whereas Burton [54] (also Grade A in [49]) measured equilibrium across 10.6–42.8 °C in low-salt phosphate buffer (I = 0.013 M) and obtained ΔH° = 46.9 ± 1.0 kJ mol⁻¹. Independent isothermal calorimetry (Brattlie 1983 Pennsylvania State University thesis, Grade A entry 83BRA in Goldberg et al. 1993; not independently verified from the original thesis) yielded ΔH° = 49.8 kJ mol⁻¹ [55], and standard enthalpies of formation agree closely. Burton concluded that Bäcklin’s 30 kJ mol⁻¹ value was wrong (Burton attributed this to a buffer-ionization enthalpy error), while confirming Bäcklin’s 25 °C equilibrium constant [54]. I therefore set the consensus model’s K_eq_ temperature dependence to ΔH° = 47 kJ mol⁻¹ (reasonable range 44–50 kJ mol⁻¹).

**Figure 1.**
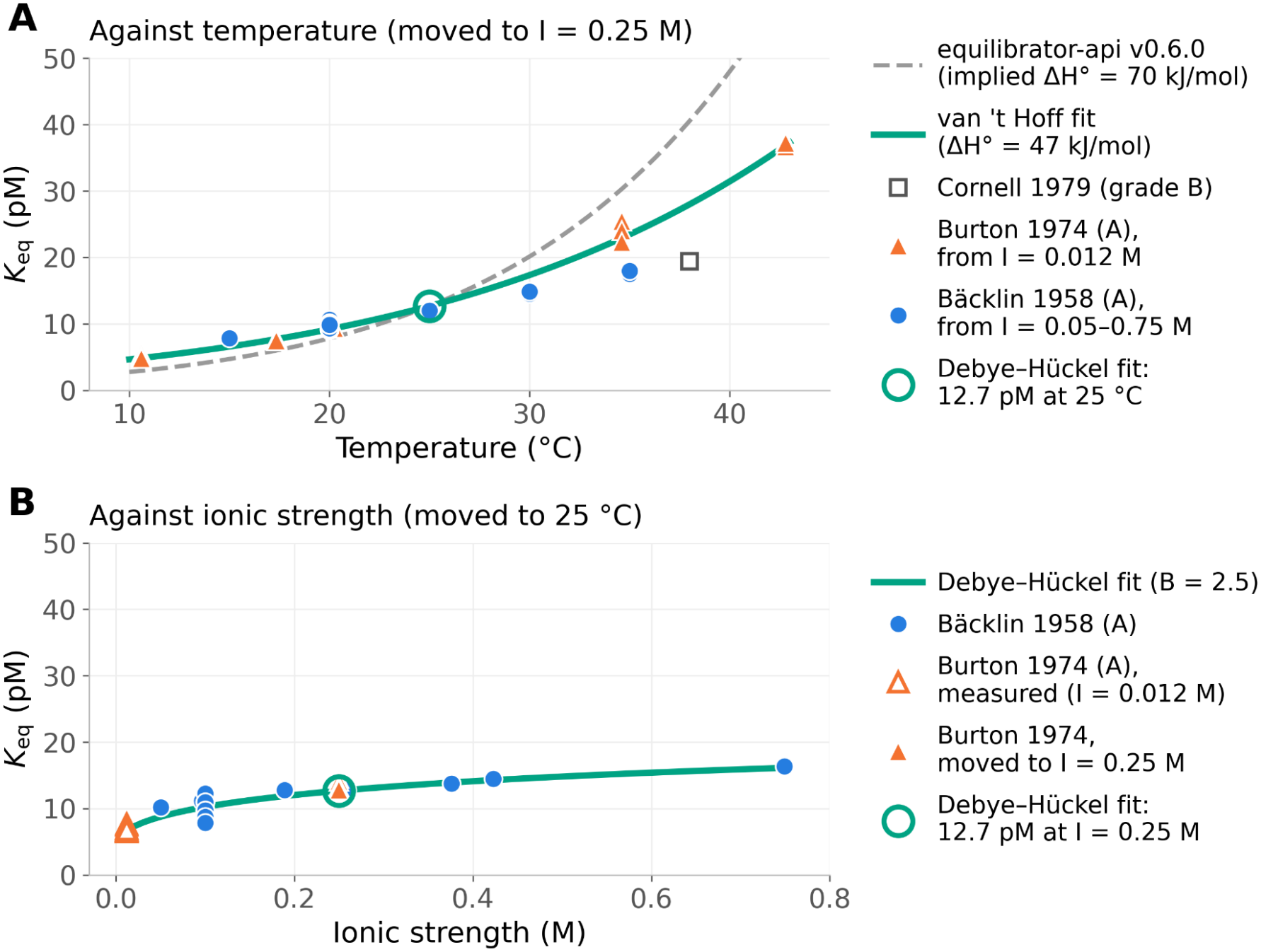
Equilibrium constant of the yeast ADH1 reaction against temperature (A) and ionic strength **(B)**. K_eq_ = [acetaldehyde][NADH][H⁺]/[ethanol][NAD⁺], in pM. Points are measurements graded A or B by Goldberg et al. [49]: Bäcklin 1958 (grade A, blue circles; I = 0.05–0.75 M) [48], Burton 1974 (grade A, orange triangles; I = 0.012 M in Goldberg’s tabulation, 0.013 M as reported by Burton) [54], and Cornell 1979 (GPO workshop book chapter, grade B, open square; I = 0.25 M; as compiled by Goldberg et al. 1993 [49]). Measurements whose ionic strength was not reported cannot be corrected and are not shown. **(A)** Points shifted to I = 0.25 M on a linear scale. Solid green curve: van’t Hoff scaling with ΔH° = 47 kJ mol⁻¹ [54]. Grey dashed curve: equilibrator-api v0.6.0 (eQuilibrator 3.0) at I = 0.25 M and pH 7 [52], anchored to 12.7 pM at 25 °C (implied ΔH° = 70 kJ mol⁻¹). **(B)** Points shifted to 25 °C with ΔH° = 47 kJ mol⁻¹. Solid green curve: extended Debye–Hückel fit to Bäcklin’s data (B = 2.5; drawn from I = 0.01 to 0.75 M). Burton’s points are plotted as measured (open triangles, I = 0.012 M) and shifted to I = 0.25 M (filled triangles). Open green circle in both panels: Debye–Hückel fit at 25 °C and I = 0.25 M (12.7 pM; ADH1_Sc uses the 10.3 pM corrected eQuilibrator anchor). [typesetting note: 2-column width]

#### 2.1.3 Temperature scaling

The consensus model is consistent with equilibrator-api v0.6.0 (eQuilibrator 3.0) at 25 °C and uses the same extended Debye–Hückel ionic-strength and pH-transformation framework, predicting Burton’s low-salt measurements within 1% on average (**Figure 1B**). Because temperature scaling is not (yet) fully implemented in equilibrator-api v0.6.0 (holding Δ_r_G° constant at 25 °C implies an apparent van ’t Hoff ΔH° ≈ 70 kJ mol⁻¹, much steeper than measured; **Figure 1A**), ADH1_Sc applies Burton’s measured ΔH° = 47 kJ mol⁻¹ for temperature scaling. Once eQuilibrator 4.0 is finalized, future versions of ADH1_Sc should compare this 47 kJ mol⁻¹ slope against eQuilibrator 4.0’s entropy-based estimate (37 ± 6 kJ mol⁻¹). Combining the corrected K_eq_ value (10.3 pM at I = 0.25 M) with Burton’s ΔH° = 47 kJ mol⁻¹ gives K_eq_ = 14.1 pM at 30 °C (K′_eq_ = 2.81 × 10⁻⁴ at pH 7.3) and 21.5 pM at 37 °C, matching Grade-A experimental measurements across both temperature and ionic strength (**Figure 1**) and the Haldane K_eq_ calculated across pH 6.7–9.2 from the Plapp 2023/2024 wild-type supplements (10–18 pM, constant within experimental error) [43,45].

### 2.2 Enzyme mechanism, model structure, and comparison with existing yeast ADH1 kinetic models

#### 2.2.1 Catalytic mechanism: from preferred-order (k₁–k₁₈) to Ordered Bi-Bi

In a single catalytic turnover converting ethanol to acetaldehyde, free yeast ADH1 (E) first binds NAD⁺ (A) to form an open binary complex (EA_open_), which closes around the catalytic zinc ion (EA_closed_) to shape the alcohol-binding pocket (**Figure 2A**). Ethanol (B) then binds to form EAB, a hydride ion transfers from ethanol to NAD⁺ (with proton release) to form EQP, acetaldehyde (P) dissociates first, and NADH (Q) leaves last to regenerate free enzyme. In the reverse direction (acetaldehyde reduction), NADH binds first, followed by acetaldehyde, hydride transfer, ethanol release, and NAD⁺ release. In Cleland’s terminology, this sequential pathway (two substrates entering and two products leaving in a fixed order) is called an Ordered Bi-Bi mechanism. Here I label the elementary steps with sequential integers k₁–k₁₈, extending Cleland’s 1963 and Plapp’s 1973 central-complex numbering k₁–k₁₀ [56,57] and the minor EB loop introduced by Dickenson & Dickinson (1978) and numbered k₁₁–k₁₄ by Leskovac et al. [2]. Uncompetitive inhibition by trifluoroethanol versus NAD⁺ and equilibrium isotope-exchange data confirm that binding is mostly ordered: under typical assay conditions, an alternative ethanol-first loop (E ⇌ EB ⇌ EAB, k₁₁–k₁₄) carries only ∼1–2% of catalytic flux, though minor partial randomness (i.e. taking either the EA or EB pathway) can appear when hydride transfer slows [14,16,33–36]. A non-productive abortive complex (E·NADH·ethanol, EQB, k₁₇/k₁₈) has also been proposed at high ethanol, whereas kinetic data do not require a dead-end E·NAD⁺·acetaldehyde (EAP) complex. Collapsing the EA isomerization into a single EA state and omitting the minor EB loop and abortive EQB branch produces the simplified 5-species Ordered Bi-Bi core (**Figure 2B**), whose King–Altman steady-state rate law is Cleland’s standard reversible Ordered Bi-Bi equation (Eqs. 3–5; Table 2).

**Figure 2.**
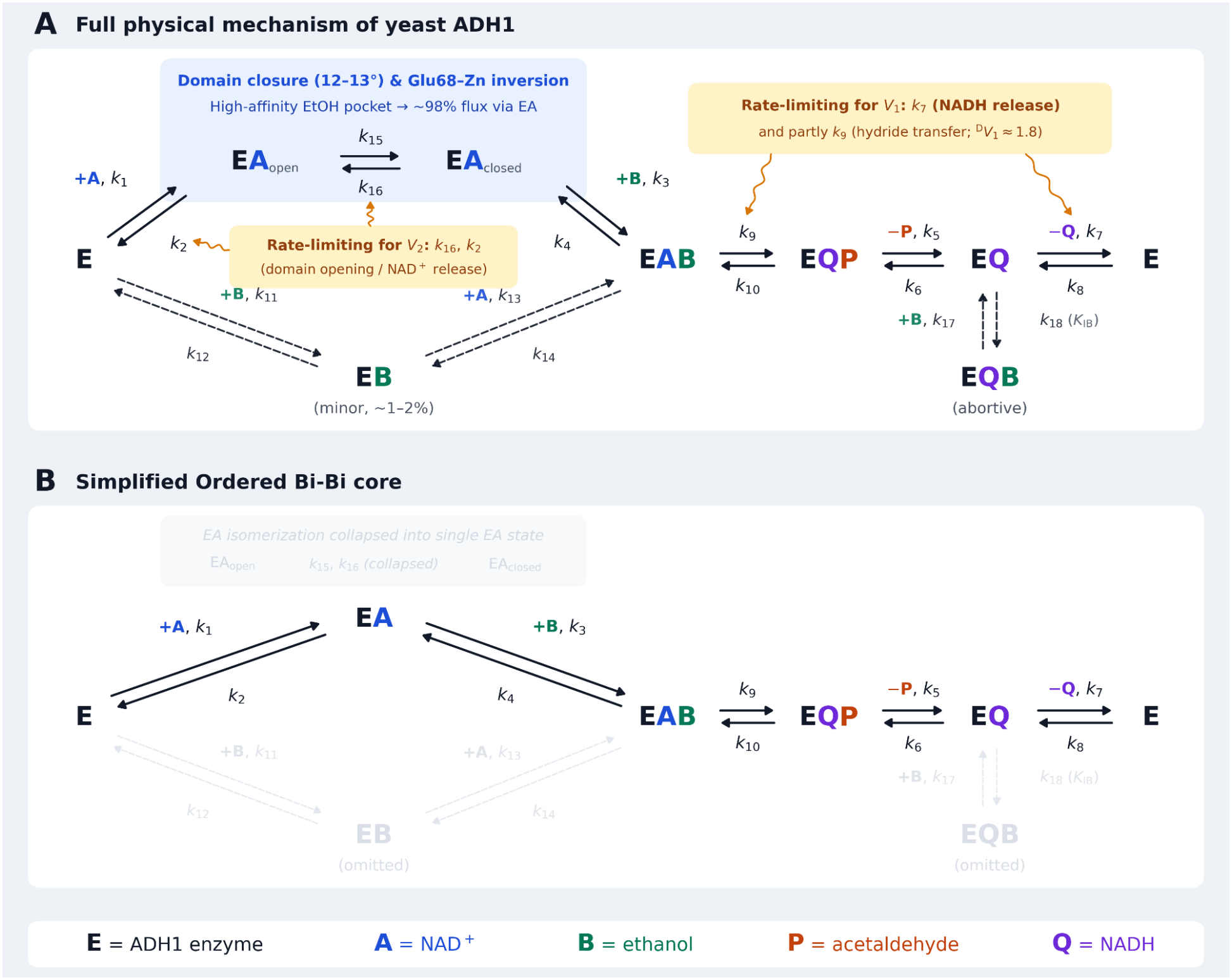
Catalytic mechanism of yeast ADH1 and its Ordered Bi-Bi steady-state reduction. Species are color-coded in the bottom legend (E = ADH1 enzyme, black; A = NAD⁺, blue; B = ethanol, green; P = acetaldehyde, orange; Q = NADH, purple). (A) Full physical mechanism of wild-type yeast ADH1 using sequential integer elementary rate constants k₁–k₁₈ (extending Cleland 1963, Plapp 1973, Dickenson & Dickinson 1978, and [2]; no abortive EAP complex). Sequential integer subscripts are used rather than signed (k₁/k₋₁) or primed (k′₁) conventions because plain integer indices are unambiguous for computer parsing and avoid minus signs and primes frequently lost during notation transcription. Binding of NAD⁺ (A) to open apoenzyme (E) triggers a conformational change (EA_open_⇄ EA_closed_, k₁₅/k₁₆, blue shading), forming the high-affinity alcohol pocket that channels ∼98% of catalytic flux through EA rather than the minor E ⇄ EB ⇄ EAB loop (k₁₁–k₁₄, dashed). Amber callouts with wavy annotation arrows highlight the primary rate-limiting steps for ethanol oxidation; the proposed abortive EQB complex (k₁₇/k₁₈, K_IB_) is also shown dashed. (B) Simplified 5-species Ordered Bi-Bi core (k₁–k₁₀) in the identical spatial layout, with the collapsed EA isomerization, minor EB loop, and abortive EQB branch greyed out. [typesetting note: 2-column width]

**Table 2.** Translation of major yeast ADH1 kinetic notation systems into Cleland notation for the 5-species Ordered Bi-Bi core (Figure 2B; Eqs. 3–5). Parameter definitions for the full Figure 2A mechanism (Eqs. 6–9) appear in Supplementary Table S2.*

| **Cleland / Consensus** | **Physical Meaning (Units)** | **BioModels / SBML (Smallbone 2013; Eqs. 3–5)** | **Dalziel φ (Dickinson & Monger 1973)** | **Elementary Rate Constants (k<sub>1</sub>–k<sub>10</sub>; Plapp 1973 / Fig. 2B)** | **Dickinson & Dickenson (1978) (k±1; k'±1; k/k')** |
|---|---|---|---|---|---|
| V<sub>1</sub>/E<sub>t</sub> (text: V<sub>1</sub>) | Primary turnover: max ethanol oxidation per active site (s<sup>−1</sup>) | Implied from kcat_red, K'<sub>eq</sub> | 1 / φ<sub>0</sub> | k<sub>5</sub>k<sub>7</sub>k<sub>9</sub> / D<sub>1</sub> | k'<sub>−3</sub>k'<sub>−1</sub>k / D<sub>1</sub> |
| V<sub>2</sub>/E<sub>t</sub> (text: V<sub>2</sub>) | Primary turnover: max acetaldehyde reduction per active site (s<sup>−1</sup>) | kcat_red (or V<sub>max</sub>) | 1 / φ'<sub>0</sub> | k<sub>2</sub>k<sub>4</sub>k<sub>10</sub> / D<sub>2</sub> | k<sub>−1</sub>k<sub>−3</sub>k' / D<sub>2</sub> |
| V<sub>1</sub>/(E<sub>t</sub>·K<sub>a</sub>) | Primary specificity: apparent NAD<sup>+</sup> on-rate (mM<sup>−1</sup> s<sup>−1</sup>) | Implied V<sub>1</sub> / K_NAD | 1 / φ<sub>1</sub> | k<sub>1</sub> | k<sub>+1</sub> |
| V<sub>1</sub>/(E<sub>t</sub>·K<sub>b</sub>) | Primary specificity: ethanol V/K (mM<sup>−1</sup> s<sup>−1</sup>) | Implied V<sub>1</sub> / K_EtOH | 1 / φ<sub>2</sub> | k<sub>3</sub>k<sub>5</sub>k<sub>9</sub> / (k<sub>4</sub>k<sub>5</sub> + k<sub>4</sub>k<sub>10</sub> + k<sub>5</sub>k<sub>9</sub>) | k<sub>+3</sub>k'<sub>−3</sub>k / (k<sub>−3</sub>k'<sub>−3</sub> + k<sub>−3</sub>k' + k'<sub>−3</sub>k) |
| V<sub>2</sub>/(E<sub>t</sub>·K<sub>q</sub>) | Primary specificity: apparent NADH on-rate (mM<sup>−1</sup> s<sup>−1</sup>) | kcat_red / K_NADH | 1 / φ'<sub>1</sub> | k<sub>8</sub> | k'<sub>+1</sub> |
| V<sub>2</sub>/(E<sub>t</sub>·K<sub>p</sub>) | Primary specificity: acetaldehyde V/K (mM<sup>−1</sup> s<sup>−1</sup>) | kcat_red / K_AcAld | 1 / φ'<sub>2</sub> | k<sub>4</sub>k<sub>6</sub>k<sub>10</sub> / (k<sub>4</sub>k<sub>5</sub> + k<sub>4</sub>k<sub>10</sub> + k<sub>5</sub>k<sub>9</sub>) | k<sub>−3</sub>k'<sub>+3</sub>k' / (k<sub>−3</sub>k'<sub>−3</sub> + k<sub>−3</sub>k' + k'<sub>−3</sub>k) |
| K<sub>a</sub> | K<sub>m</sub> for NAD<sup>+</sup> (mM) | K_NAD | φ<sub>1</sub> / φ<sub>0</sub> | k<sub>5</sub>k<sub>7</sub>k<sub>9</sub> / (k<sub>1</sub>·D<sub>1</sub>) | k'<sub>−3</sub>k'<sub>−1</sub>k / (k<sub>+1</sub>·D<sub>1</sub>) |
| K<sub>b</sub> | K<sub>m</sub> for ethanol (mM) | K_EtOH | φ<sub>2</sub> / φ<sub>0</sub> | k<sub>7</sub>(k<sub>4</sub>k<sub>5</sub> + k<sub>4</sub>k<sub>10</sub> + k<sub>5</sub>k<sub>9</sub>) / (k<sub>3</sub>·D<sub>1</sub>) | k'<sub>−1</sub>(k<sub>−3</sub>k'<sub>−3</sub> + k<sub>−3</sub>k' + k'<sub>−3</sub>k) / (k<sub>+3</sub>·D<sub>1</sub>) |
| K<sub>p</sub> | K<sub>m</sub> for acetaldehyde (mM) | K_AcAld | φ'<sub>2</sub> / φ'<sub>0</sub> | k<sub>2</sub>(k<sub>4</sub>k<sub>5</sub> + k<sub>4</sub>k<sub>10</sub> + k<sub>5</sub>k<sub>9</sub>) / (k<sub>6</sub>·D<sub>2</sub>) | k<sub>−1</sub>(k<sub>−3</sub>k'<sub>−3</sub> + k<sub>−3</sub>k' + k'<sub>−3</sub>k) / (k'<sub>+3</sub>·D<sub>2</sub>) |
| K<sub>q</sub> | K<sub>m</sub> for NADH (mM) | K_NADH | φ'<sub>1</sub> / φ'<sub>0</sub> | k<sub>2</sub>k<sub>4</sub>k<sub>10</sub> / (k<sub>8</sub>·D<sub>2</sub>) | k<sub>−1</sub>k<sub>−3</sub>k' / (k'<sub>+1</sub>·D<sub>2</sub>) |
| K<sub>ia</sub> | Coenzyme K<sub>d</sub>: E·NAD<sup>+</sup> (mM; Haldane-linked) | Ki_NAD | φ<sub>12</sub> / φ<sub>2</sub> | k<sub>2</sub> / k<sub>1</sub> | k<sub>−1</sub> / k<sub>+1</sub> (= K<sub>1</sub>) |
| K<sub>iq</sub> | Coenzyme K<sub>d</sub>: E·NADH (mM) | Ki_NADH | φ'<sub>12</sub> / φ'<sub>2</sub> | k<sub>7</sub> / k<sub>8</sub> | k'<sub>−1</sub> / k'<sub>+1</sub> (= K'<sub>1</sub>) |
| K<sub>ip</sub> | Central-complex AcH inhibition constant (mM; NOT a K<sub>d</sub>) | Ki_AcAld | Product inhibition | D<sub>1</sub> / [k<sub>6</sub>(k<sub>9</sub> + k<sub>10</sub>)] | D<sub>1</sub> / [k'<sub>+3</sub>(k + k')] |
| K<sub>ib</sub> | Central-complex EtOH inhibition constant (mM; NOT a K<sub>d</sub>) | Ki_EtOH (complete only) | Product inhib. (K_denom, K_num for partial, 1978) | D<sub>2</sub> / [k<sub>3</sub>(k<sub>9</sub> + k<sub>10</sub>)] | D<sub>2</sub> / [k<sub>+3</sub>(k + k')] |
| Omitted Fig. 2A steps | EA isom. (k<sub>15</sub>, k<sub>16</sub>); minor EB loop (k<sub>11</sub>–k<sub>14</sub>); abortive EQB (k<sub>17</sub>, k<sub>18</sub>; K<sub>IB</sub>) | Omitted (ADH1_Sc uses empirical Kib2, Keb; Eqs. 10–12) | Omitted in initial-rate φ (partial EtOH exit k<sub>−4</sub>, 1978) | k<sub>15</sub>, k<sub>16</sub> (collapse into K<sub>ia</sub>, V<sub>2</sub>); k<sub>11</sub>–k<sub>14</sub>; k<sub>17</sub>, k<sub>18</sub> (K<sub>IB</sub> = k<sub>18</sub>/k<sub>17</sub>) | k<sub>+2</sub>, k<sub>−2</sub>, k<sub>+4</sub>, k<sub>−4</sub> (K<sub>2</sub>, K<sub>4</sub>; EB loop) + EA isom., EQB |

*\*Throughout the text, V<sub>1</sub> and V<sub>2</sub> denote per-active-site turnover numbers (V<sub>1</sub>/E<sub>t</sub>, V<sub>2</sub>/E<sub>t</sub>, s<sup>−1</sup>). Central-complex denominators: D<sub>1</sub> = k<sub>5</sub>k<sub>7</sub> + k<sub>5</sub>k<sub>9</sub> + k<sub>7</sub>k<sub>9</sub> + k<sub>7</sub>k<sub>10</sub> and D<sub>2</sub> = k<sub>2</sub>k<sub>4</sub> + k<sub>2</sub>k<sub>9</sub> + k<sub>2</sub>k<sub>10</sub> + k<sub>4</sub>k<sub>10</sub> (in Dickinson notation: D<sub>1</sub> = k'<sub>−3</sub>k'<sub>−1</sub> + k'<sub>−3</sub>k + k'<sub>−1</sub>k + k'<sub>−1</sub>k' and D<sub>2</sub> = k<sub>−1</sub>k<sub>−3</sub> + k<sub>−1</sub>k + k<sub>−1</sub>k' + k<sub>−3</sub>k'). In Cleland's Ordered Bi-Bi derivation (Cleland 1963; Plapp 1973), K<sub>ip</sub> and K<sub>ib</sub> are composite central-complex inhibition constants rather than substrate dissociation constants (Plapp 1973 proved that K<sub>ib</sub> and K<sub>ip</sub> cannot both approximate dissociation constants simultaneously because k<sub>10</sub> ≫ k<sub>9</sub> and k<sub>9</sub> ≫ k<sub>10</sub> are mutually exclusive); true dead-end dissociation constants are denoted K<sub>IX</sub> (e.g., K<sub>IB</sub> = k<sub>18</sub>/k<sub>17</sub> for EQB). Smallbone (2013) uses the same Standard Ordered Bi-Bi equation (Eqs. 3–5) with acetaldehyde reduction positive and V<sub>1</sub> eliminated via K'<sub>eq</sub>.*

In this scheme, coenzyme release largely controls maximum turnover in both directions. Experiments with deuterium-labeled ethanol show that the rate of ethanol oxidation (V₁) is largely limited by NADH release, expressed in the model’s constants as K_iq_·V₂/K_q_, while acetaldehyde reduction (V₂) is nearly limited by NAD⁺ release, given by K_ia_·V₁/K_a_ [16,36,45]. Physically, coenzyme binding causes the enzyme to close around its catalytic zinc ion, creating the pocket that binds ethanol or acetaldehyde in the right orientation for hydride transfer [3,7,8]. Because the reaction also transfers a proton (H⁺) to or from solution through a hydrogen-bonded chain of active-site groups, the enzyme’s activity shifts markedly around neutral pH (pK_a_ ≈ 7.3–7.8) [7,43].

Above ∼200 mM ethanol (and especially above 1 M ethanol, noting that yeast has been shown to achieve titers of 23.8% v/v, just over 4M [58]), yeast ADH1 departs from simple Ordered Bi-Bi kinetics, including nonlinear Eadie–Hofstee plots at high ethanol (Gould 1988). Both reaction directions show consistent experimental trends. In the acetaldehyde-reduction direction, ethanol inhibits V₂ partially rather than completely, reducing the rate ∼3.4-fold at 1 M ethanol and plateauing near one-quarter of the uninhibited value [22]. In the ethanol-oxidation direction, substrate inhibition is absent across typical assay concentrations and appears only above ∼1 M ethanol [16,33]. Two minor disagreements in the literature remain unresolved above 200 mM ethanol: (1) whether high ethanol causes modest substrate activation during ethanol oxidation, as seen by Ganzhorn et al. [33] and Gould and Plapp [36] but not up to 1 M by Dickinson and Monger [16]; and (2) whether high-ethanol deviations reflect partial randomness through the minor EB loop (proposed by Dickenson & Dickinson to explain hyperbolic partial inhibition) or an abortive EQB (E·NADH·ethanol) complex (considered alongside partial randomness by Gould & Plapp) [22,36].

Applying the King–Altman method to the simplified 5-species Ordered Bi-Bi core (**Figure 2B**) yields Cleland’s standard steady-state rate law (Eqs. 3–5; Table 2), whereas retaining the full **Figure 2A** mechanism (EA_open_ ⇄ EA_closed_ isomerization, minor EB loop, and abortive EQB complex) adds the numerator and denominator factors in Eqs. 6–9 (with r from Eq. 4; parameter definitions in **Supplementary Table S2**):

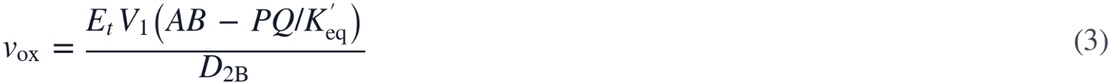

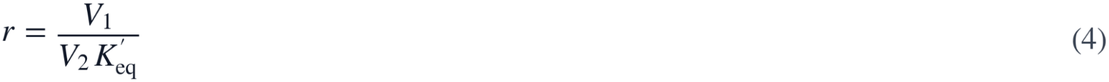

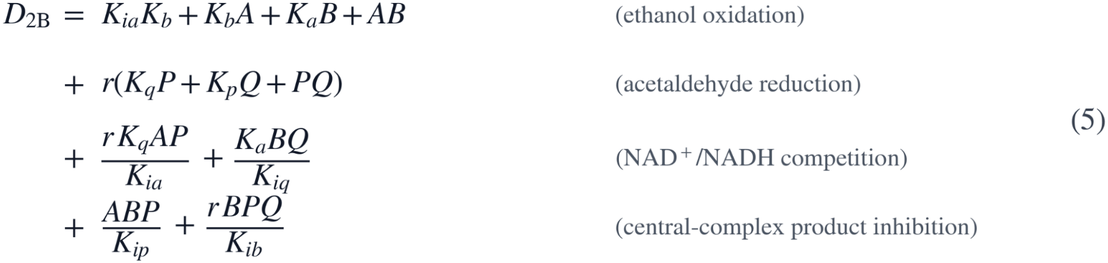

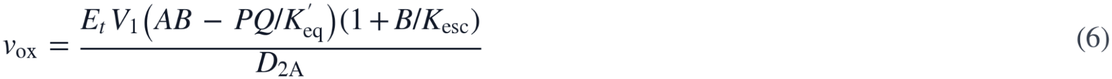

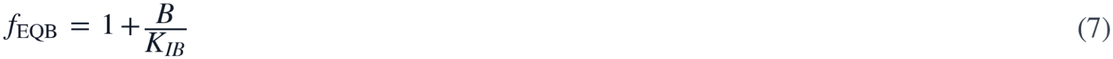

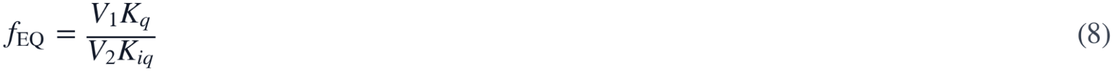

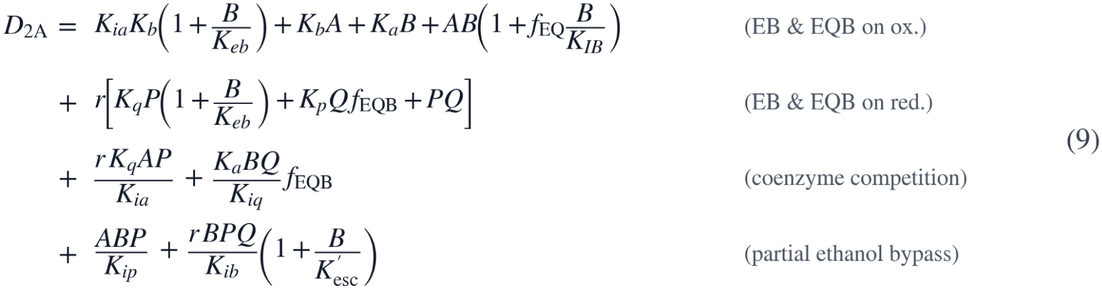

#### 2.2.2 Proliferation of rate-law notation systems across the ADH1 literature

Even when laboratories agree on the underlying Ordered Bi-Bi mechanism (**Figure 2**, Panel B), comparing calculated kinetic constants across papers is surprisingly difficult because the same elementary scheme has been written in several incompatible notation systems:

##### 1. Sequential elementary micro-rate constants (Cleland / Plapp / Leskovac notation)

Leskovac et al. [2] extended Cleland’s k₁–k₈ and Plapp’s central-complex k₉/k₁₀ sequential numbering [56,57] to 14 elementary steps by adding k₁₁–k₁₄ for the minor EB branch (further extended here with k₁₅/k₁₆ for EA isomerization and k₁₇/k₁₈ for abortive EQB; **Figure 2A**).

##### 2. Alternative micro-rate constants and Dalziel φ notation (Hull / Dickinson group)

Dickinson and Monger [16] and Dickinson and Dickenson [23] assign different elementary rate-constant labels (k₊₁/k₋₁ for E ⇌ EA, k₊₃/k₋₃ for EA ⇌ EAB, k/k′ for hydride transfer, k′₊₃/k′₋₃ for EQ ⇌ EPQ, k′₊₁/k′₋₁ for E ⇌ EQ, and k₊₂/k₋₂, k₊₄/k₋₄ for the EB branch) and collapse steady-state initial velocities into Dalziel’s reciprocal φ notation (φ₀, φ₁, φ₂, φ₁₂ for ethanol oxidation; φ′₀, φ′₁, φ′₂, φ′₁₂ for acetaldehyde reduction).

##### 3. Cleland macroscopic steady-state notation (Wisconsin / Iowa & BioModels)

Wratten and Cleland [14], Ganzhorn et al. [33], Gould and Plapp [36], Plapp et al. [43,45], and the major yeast glycolysis models in BioModels express the Ordered Bi-Bi equation in macroscopic per-active-site turnover numbers (V₁/E_t_, V₂/E_t_; written V₁, V₂ in text for brevity), primary specificity constants (V/K), Michaelis constants (K_a_, K_b_, K_p_, K_q_), coenzyme dissociation constants (K_ia_, K_iq_), and central-complex product-inhibition constants (K_ip_ and K_ib_, which are not dissociation constants; [56,57]).

##### 4. Rapid-equilibrium random vs. steady-state Ordered Bi-Bi assumptions

Early studies assumed rapid-equilibrium random binding (instead of the ordered bi-bi mechanism) [12]. Although both mechanisms yield the same initial-velocity algebraic form (allowing initial-velocity K_a_, K_b_, K_ia_, K_p_, K_q_, and K_iq_ to be mapped onto Cleland notation), rapid-equilibrium random assumptions treat K_m_ and K_i_ as equilibrium dissociation constants and omit the central-complex product-inhibition terms (ABP/K_ip_ and BPQ/K_ib_).

##### 5. Reaction-direction sign conventions

Classic enzymology studies generally define ethanol oxidation as the forward (positive) direction, whereas BioModels glycolysis implementations commonly define acetaldehyde reduction as positive.

##### 6. Single-V_max_ vs. explicit two-direction V₁/V₂ parameterizations

BioModels glycolysis implementations commonly fold both directions into a single V_max_ coupled through a fixed K′_eq_, which hides the implied V₂/V₁ ratio until the equations are converted onto a shared basis.

#### 2.2.3 Existing yeast ADH1 kinetic models in public repositories

Existing systems-biology models of yeast central carbon metabolism have largely avoided the problems associated with this notational complexity by adopting single primary parameter sets. To place the consensus model in context, yeast ADH1 kinetic models were surveyed across BioModels [59], JWS Online / Physiome, SABIO-RK, and published enzymology studies, extracting verbatim SBML MathML kinetic laws and parameter sets from official BioModels depositions (BIOMD0000000064, BIOMD0000000061, BIOMD0000000172, BIOMD0000000176, MODEL1011010000, MODEL1403250001, MODEL1303260014, BIOMD0000000503, MODEL1209060000) alongside single-enzyme models [2,18,36]. This audit showed that many yeast systems-biology models share a single source of kinetic constants (**Table 3**; full audit in **Supplementary Table S3).** One of the most widely used lineages: Teusink et al. [60] → Pritchard and Kell [61] → Smallbone et al. [62], together with derivatives by Conant and Wolfe [63], Bruck et al. (MODEL1011010000) [64], van Eunen et al. [65], and Messiha et al. [66], all use Cleland’s reversible Ordered Bi-Bi rate equation populated with the same Ganzhorn et al. [33] constants (K_a_ = 0.17, K_b_ = 17, K_ia_ = 0.92, K_q_ = 0.11, K_iq_ = 0.031, K_ip_ = 1.1, K_ib_ = 90 mM, plus K_p_ = 1.11 mM in the five Teusink–van Eunen models and K_p_ = 0.4622 mM in Smallbone et al. and Messiha et al.), measured at pH 7.3 and 30 °C (which are close to, and only slightly revised by, Gould and Plapp [36] three years later). Although Ganzhorn’s constants themselves are accurate near pH 7.3, all seven BioModels models paired those pH 7.3 binding constants with a pH 6.8 K′_eq_ inside a single-V_max_ equation, introducing a hidden V₂/V₁ distortion detailed below.

**Table 3.** Comparison of yeast ADH1 kinetic models available from public repositories and published literature.

| **Model (Reference)** | **Repository** | **Repository ID** | **Citations<sup>\*</sup>** | **Rate-Law Structure** | **Underlying Data Source** | **Key Limitations & Benchmark Notes** |
|---|---|---|---|---|---|---|
| Teusink et al. (2000) [60] | BioModels | BIOMD0000000064 | 829 | Reversible Ordered Bi-Bi (single V<sub>max</sub>, Cleland) | Ganzhorn et al. (1987) pH 7.3 constants + pH 6.8 K'<sub>eq</sub> = 6.9×10<sup>−5</sup> | Forces V<sub>2</sub>/V<sub>1</sub> = 31.9 (6.4× too high); no pH/T scaling; complete EtOH inhib. |
| Rizzi et al. (1997) [67] | BioModels | MODEL1209060000 | 382 | Reversible Ordered Bi-Bi (Cleland) | Literature compilation (pH 6.8, 30 °C) | Fixed pH/T; complete EtOH inhibition. |
| Hynne et al. (2001) [68] | BioModels | BIOMD0000000061 | 338 | Irreversible Michaelis–Menten Bi-Bi | Fitted for glycolytic oscillations | Irreversible (fails EtOH ox.); zero product inhibition; 38% error on Gould red. |
| Conant & Wolfe (2007) [63] | BioModels | BIOMD0000000176 | 272 | Reversible Ordered Bi-Bi (single V<sub>max</sub>, Cleland) | Copied verbatim from Pritchard & Kell (2002) / Teusink (2000) / Ganzhorn (1987) | Inherits V<sub>2</sub>/V<sub>1</sub> = 31.9 distortion and complete EtOH inhibition. |
| Leskovac et al. (2002) [2] | Literature (FEMS Yeast Res.) | (KINSIM/FITSIM) | 239 | Elementary rate constants k<sub>1</sub>–k<sub>10</sub> (+ E·NAD<sup>+</sup> isom.) | Published parameters from unpublished progress-curve fit + Dickinson & Dickenson (1978) | Underlying progress-curve data unpublished; K<sub>iq</sub>·V<sub>2</sub>/K<sub>q</sub> < V<sub>1</sub> and K<sub>ia</sub>·V<sub>1</sub>/K<sub>a</sub> < V<sub>2</sub> violate ordered bounds; K<sub>eq</sub> 2.8× off. |
| Smallbone et al. (2013) [62] | BioModels | MODEL1303260014 | 176 | Reversible Ordered Bi-Bi (single k<sub>cat,red</sub>, Cleland) | Re-measured k<sub>cat,red</sub> = 176 s<sup>−1</sup>, K<sub>p</sub> = 0.46 mM (pH 6.8); 7 constants from Ganzhorn (1987) | Recent, widely used reference; k<sub>cat,red</sub> ~14–18× below consensus (implied V<sub>1</sub> = 13.3 s<sup>−1</sup>); no pH/T scaling. |
| van Eunen et al. (2012) [65] | BioModels | MODEL1403250001 | 123 | Reversible Ordered Bi-Bi (single V<sub>max</sub>, Cleland) | In vivo-like V<sub>max</sub>; all K<sub>m</sub>/K<sub>i</sub>/K<sub>eq</sub> copied from Teusink (2000) / Ganzhorn (1987) | Inherits V<sub>2</sub>/V<sub>1</sub> = 31.9 distortion; no pH/T scaling. |
| Pritchard & Kell (2002) [61] | BioModels | BIOMD0000000172 | 121 | Reversible Ordered Bi-Bi (single V<sub>max</sub>, Cleland) | Copied verbatim from Teusink (2000) / Ganzhorn (1987); rescaled V<sub>max</sub> | Inherits V<sub>2</sub>/V<sub>1</sub> = 31.9 distortion and complete EtOH inhibition. |
| Messiha et al. (2013) [66] | BioModels | BIOMD0000000503 | 10 | Reversible Ordered Bi-Bi (single k<sub>cat,red</sub>, Cleland) | Inherits Smallbone et al. (2013) ADH1 block | Same limitations as Smallbone et al. (2013). |
| Bruck et al. (2008) [64] | BioModels | MODEL1011010000 | — | Reversible Ordered Bi-Bi (single V<sub>max</sub>, Cleland) | Copied verbatim from Teusink (2000) / Ganzhorn (1987) | Same limitations as Teusink et al. (2000). |
| Consensus (this study) | GitHub / Zenodo / BioModels (MODEL2612160001) | ADH1_Sc | — | Reversible Ordered Bi-Bi (Cleland + partial EtOH inhib. K<sub>ib</sub>/K<sub>ib2</sub> + phenomenological high-EtOH term K<sub>eb</sub>) | Multi-study hierarchical fit (Tier A/B studies) + global inhibition refit (Section 2.5) + corrected K<sub>eq</sub> (ΔH° = 47 kJ/mol) | Extends Smallbone (2013) with explicit V<sub>1</sub>/V<sub>2</sub> Haldane K<sub>ia</sub>, pH 6.0–9.2, 15–43 °C, pH-dependent partial EtOH inhib. & K<sub>eb</sub> (23% RMS error across the literature benchmark). |

*\*Citations reported as OpenAlex citation counts, December 2026*

Three important problems emerged from this cross-model comparison (**Figure 3**):

**Figure 3.**
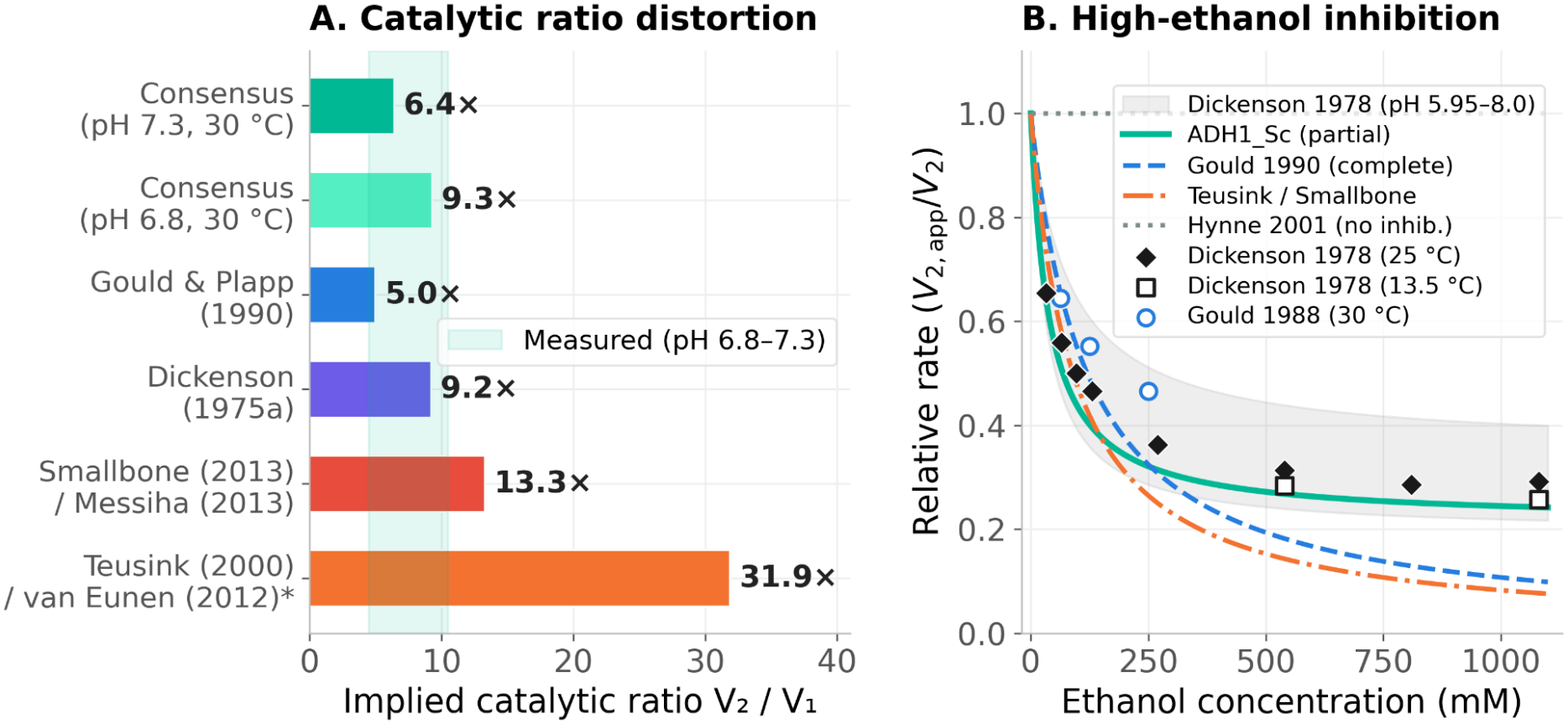
Quantitative comparison of published yeast ADH1 kinetic models against the consensus model. (A) Implied ratio of acetaldehyde-reduction to ethanol-oxidation maximum turnover (V₂/V₁) forced by each model’s rate law and parameters; shaded band marks the experimentally measured range across pH 6.8–7.3. (B) Predicted relative maximum acetaldehyde-reduction rate (V₂_,app_ / V₂, saturating substrates) from 0 to 1.1 M ethanol (model curves evaluated at pH 7.3, 30 °C for ADH1_Sc and Gould & Plapp 1990, pH 6.8, 30 °C for Teusink/Smallbone, and pH 6.8, 25 °C for Hynne 2001; at saturating substrates, relative ethanol inhibition is temperature-independent in all models) compared with experimental measurements from Dickenson & Dickinson (1978) [22] at pH 7.05, 25 °C (black diamonds, Fig. 3a), pH 7.05, 13.5 °C (open squares, **Table 2**), and the physiological pH 5.95–8.0 envelope at 25 °C (shaded band, **Table 1**), together with Gould (1988) [35] raw initial-rate data at pH 7.3, 30 °C (blue circles, thesis Fig. 5C / experiment KPADH1C, corrected for fixed 0.212 mM NADH). *[60] constants are inherited identically by [61,63–65]. [typesetting note: 2-column width]

##### 1. Hidden distortion of the forward/reverse speed ratio (V₂/V₁) in the Teusink–van Eunen–Smallbone lineage (**Figure 3A**)

To enforce thermodynamics, these models specify only one maximum rate (V₁ or V₂) and let the Haldane relation calculate the opposite direction’s speed from the binding constants and K′_eq_. However, Teusink et al. (and its direct descendants) paired Ganzhorn’s pH 7.3 binding constants with a pH 6.8 equilibrium constant. Because the rate law has to absorb both that pH mismatch and a ∼2-fold Haldane offset already present in Ganzhorn’s constants, it inflates V₂/V₁ to 31.9×, compared with Ganzhorn’s measured 5.0× at pH 7.3. Smallbone et al. [62] lowered this ratio to 13.3× by reducing K_p_ to 0.4622 mM, but paired it with a much lower reduction turnover number (k_cat,red_ = 176 s⁻¹, ∼14-fold below consensus V₂; this may reflect their in-vivo-like buffer, untitrated protein concentration, or per-tetramer normalization). That choice forces the implied ethanol-oxidation rate down to 13.3 s⁻¹. In glycolysis models running far from equilibrium at a fixed pH, these V₂/V₁ errors can go unnoticed. However, they distort predictions whenever the reaction nears equilibrium, runs backward (oxidizing ethanol), or experiences intracellular pH changes. In living *S. cerevisiae*, cytosolic pH stays near 7.2 ± 0.2 during exponential growth on glucose (close to the Iowa group’s pH 7.3 assays), but falls to ∼6.0–6.2 under weak-acid stress and to ∼5.7 when glucose runs out [69], which shows why continuous pH scaling is needed to simulate fermentation.

##### 2. Overestimated high-ethanol inhibition (**Figure 3B**)

All Ordered Bi-Bi systems-biology models in BioModels treat ethanol product inhibition as complete (K_ib_ = 90–120 mM), predicting that saturating acetaldehyde reduction drops 9- to 13-fold (to 0.08–0.11× its uninhibited rate) at 1 M ethanol. In contrast, experiments up to 1.08 M ethanol across pH 5.95–8.0 and 13.5–25 °C (corroborated up to 250 mM at pH 7.3, 30 °C) [22,35] show hyperbolic partial inhibition that plateaus near one-quarter to one-third of V₂ (∼3.4-fold drop at 1 M ethanol, pH 7.05). Since industrial fermentation conditions can exceed 4M ethanol [70], complete-inhibition models severely underpredict ADH1 capacity (note that **Figure 3B** and **Table 3** benchmark steady-state initial velocities and high-ethanol product-inhibition curves, as full fermentation time courses with continuously rising ethanol are not yet available in the literature).

##### 3. Inability of irreversible or simplified laws to capture reversibility and product accumulation

Hynne et al.’s [68] irreversible Bi-Bi equation (BIOMD0000000061) cannot simulate ethanol oxidation at all and ignores ethanol and NAD⁺ product inhibition (flat line in **Figure 3B**; 38% prediction error even on Gould’s reduction-only raw rates, **Table 3**). Similarly, convenience or modular rate laws [71] enforce thermodynamic consistency cleanly but omit the ternary dead-end/product-inhibition terms required for accurate high-substrate or product-inhibited dynamics.

#### 2.2.4 Architecture of the proposed consensus model (ADH1_Sc)

Although the standard Ordered Bi-Bi rate law (Eqs. 3–5) captures low-ethanol kinetics at a fixed pH and temperature, and the full **Figure 2A** mass-action equation (Eqs. 6–9) introduces tightly coupled high-ethanol parameters (Section 2.5), Smallbone et al. [62] (MODEL1303260014) provides a widely used Cleland Ordered Bi-Bi SBML foundation. Here, I built the consensus model (ADH1_Sc.ant, Eqs. 10–12, Table 4) directly on that structure and diverged from the standard Bi-Bi form in several ways to match the consensus mechanism across broader operating conditions:

**Table 4.**
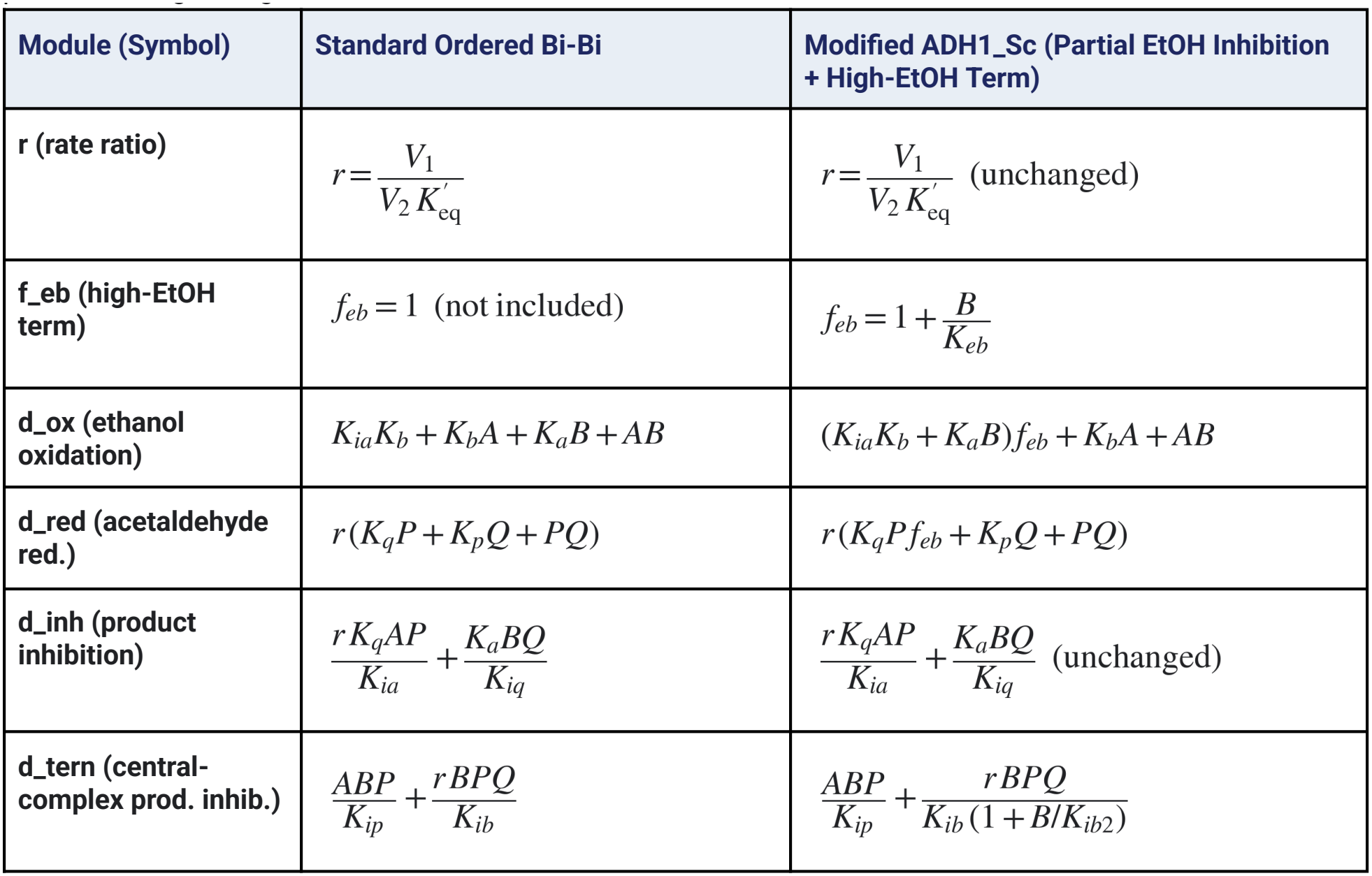
Modular denominator terms of the reversible Ordered Bi-Bi rate law (matching ADH1_Sc.ant): standard Ordered Bi-Bi form versus the modified ADH1_Sc form incorporating partial high-ethanol inhibition and a phenomenological high-ethanol inhibition term.

| **Module (Symbol)** | **Standard Ordered Bi-Bi** | **Modified ADH1_Sc (Partial EtOH Inhibition + High-EtOH Term)** |
|---|---|---|
| **r (rate ratio)** | $r = \frac{V_1}{V_2 K_{\mathrm{eq}}^{'}}$ | $r = \frac{V_1}{V_2 K_{\mathrm{eq}}^{'}}$ (unchanged) |
| **f_eb (high-EtOH term)** | *f<sub>eb</sub>* = 1 (not included) | $f_{eb} = 1 + \frac{B}{K_{eb}}$ |
| **d_ox (ethanol oxidation)** | *K<sub>ia</sub>K<sub>b</sub>* + *K<sub>b</sub>A* + *K<sub>a</sub>B* + *AB* | (*K<sub>ia</sub>K<sub>b</sub>* + *K<sub>a</sub>B*)*f<sub>eb</sub>* + *K<sub>b</sub>A* + *AB* |
| **d_red (acetaldehyde red.)** | *r*(*K<sub>q</sub>P* + *K<sub>p</sub>Q* + *PQ*) | *r*(*K<sub>q</sub>Pf<sub>eb</sub>* + *K<sub>p</sub>Q* + *PQ*) |
| **d_inh (product inhibition)** | $\frac{r K_q A P}{K_{ia}} + \frac{K_a B Q}{K_{iq}}$ | $\frac{r K_q A P}{K_{ia}} + \frac{K_a B Q}{K_{iq}}$ (unchanged) |
| **d_tern (central-complex prod. inhib.)** | $\frac{A B P}{K_{ip}} + \frac{r B P Q}{K_{ib}}$ | $\frac{A B P}{K_{ip}} + \frac{r B P Q}{K_{ib} (1 + B/K_{ib2})}$ |

##### 1. Multi-laboratory consensus parameterization

Replacing the single-study [33] and low-k_cat_ Smallbone constants with hierarchical consensus parameters synthesized across all Tier A/B literature studies (Sections 2.3–2.4).

##### 2. Explicit two-direction V₁/V₂ with Haldane-enforced K_ia_

Eliminating the single-V_max_ pH-mismatch distortion (V₂/V₁ = 13.3–31.9) by retaining independent V₁ and V₂ and computing K_ia_ = V₁·K_p_·K_iq_ / (V₂·K_b_·K′_eq_) dynamically across pH and temperature.

##### 3. Continuous pH (6.0–9.2) and temperature (15–43 °C) scaling

Scaling the seven independent log₁₀ quantities (V₁, V₁/K_a_, V₁/K_b_, V₂, V₂/K_q_, V₂/K_p_, K_iq_) relative to pH 7.3 with 3-knot natural cubic splines in pH (**Supplementary Table S4**) and Arrhenius activation energies fitted to Dickenson and Dickinson [18], paired with ΔH° = 47 kJ mol⁻¹ for K_eq_ [54]. Model assumptions and temperature caveats are described in detail below.

##### 4. Partial high-ethanol inhibition and phenomenological high-ethanol term

Extending the standard ethanol product-inhibition term with a second saturation constant (K_ib2_ alongside a pH-dependent K_ib_) prevents V₂ from collapsing to zero and reproduces the ∼3.4-fold plateau measured at 1 M ethanol by Dickenson and Dickinson [22], while a weak phenomenological high-ethanol inhibition term (K_eb_) captures high-ethanol inhibition without altering equilibrium (all inhibition parameters globally refitted in Section 2.5). Mechanistically, the standard Ordered Bi-Bi terms ABP/K_ip_ and BPQ/K_ib_ in d_tern (**Table 4**) come from the productive central complex (EAB/EQP), not from abortive complexes. As shown in Eqs. 6–9, a true abortive EQB complex multiplies Q, BQ, and the EQ fraction of AB (f_EQ_ = V₁·K_q_/(V₂·K_iq_)) by (1 + B/K_IB_), whereas the empirical K_ib2_ and Keb terms in Eqs. 10–12 fit high-ethanol data more accurately with fewer coupled parameters (Section 2.5). Structurally, nothing sterically blocks NAD⁺ from binding an E·ethanol complex (EB), though displacing the catalytic zinc-bound water could shift the pH dependence of NAD⁺ binding. This is similar to how active-site H49Q (H48Q in mature numbering) substitutions alter the pH profile of V₁/(E_t_·K_a_) via the zinc-water pK in yeast ADH1 (Plapp 2024; Jacobi et al. 2024), and how imidazole binding to the catalytic zinc removes the pK 6.9 transition in horse liver ADH [72].

Writing A = [NAD⁺], B = [ethanol], P = [acetaldehyde] (total: free plus hydrated), Q = [NADH], and E_t_ = active-site concentration (mM; rates in mM s⁻¹; ethanol oxidation shown positive, while the Antimony/SBML module defines acetaldehyde reduction as positive) gives the modified ADH1_Sc rate law (Eqs. 10–12, with r from Eq. 4; modular denominator terms in Table 4):

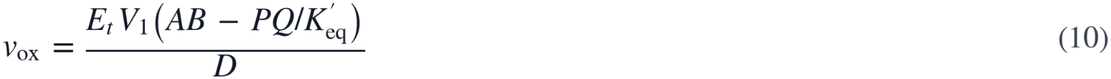

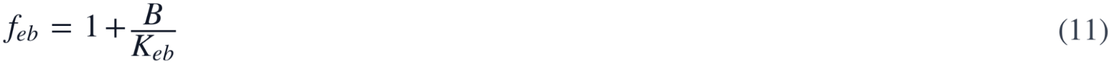

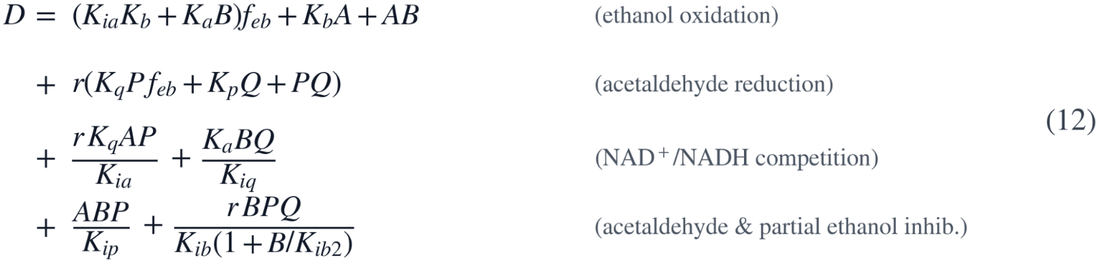

### 2.3 Cross-study comparison before normalization, quality criteria, and outlier identification

#### 2.3.1 Apparent disagreement across literature sources before normalization

Using the algebraic conversions summarized in Section 2.2.2 and **Table 2**, all Dalziel reciprocal coefficients reported by the Hull group [16,18,21] and Cleland constants reported by the Wisconsin, Iowa, and other laboratories [14,33,36,43,45] were mapped without loss of information onto a single Cleland parameter set in unified modeling units (s⁻¹ and mM; curated entry point data/summary/constants.csv). Yet resolving the notation problem does not by itself produce inter-laboratory agreement. When wild-type ethanol/acetaldehyde studies are plotted chronologically as published (**Figure 4**; as-published pH trends in **Supplementary Figure S5**), reported constants scatter across one to two orders of magnitude: 23- to 170-fold across all sources, and 9- to 125-fold even within the highest-quality primary studies.

**Figure 4.**
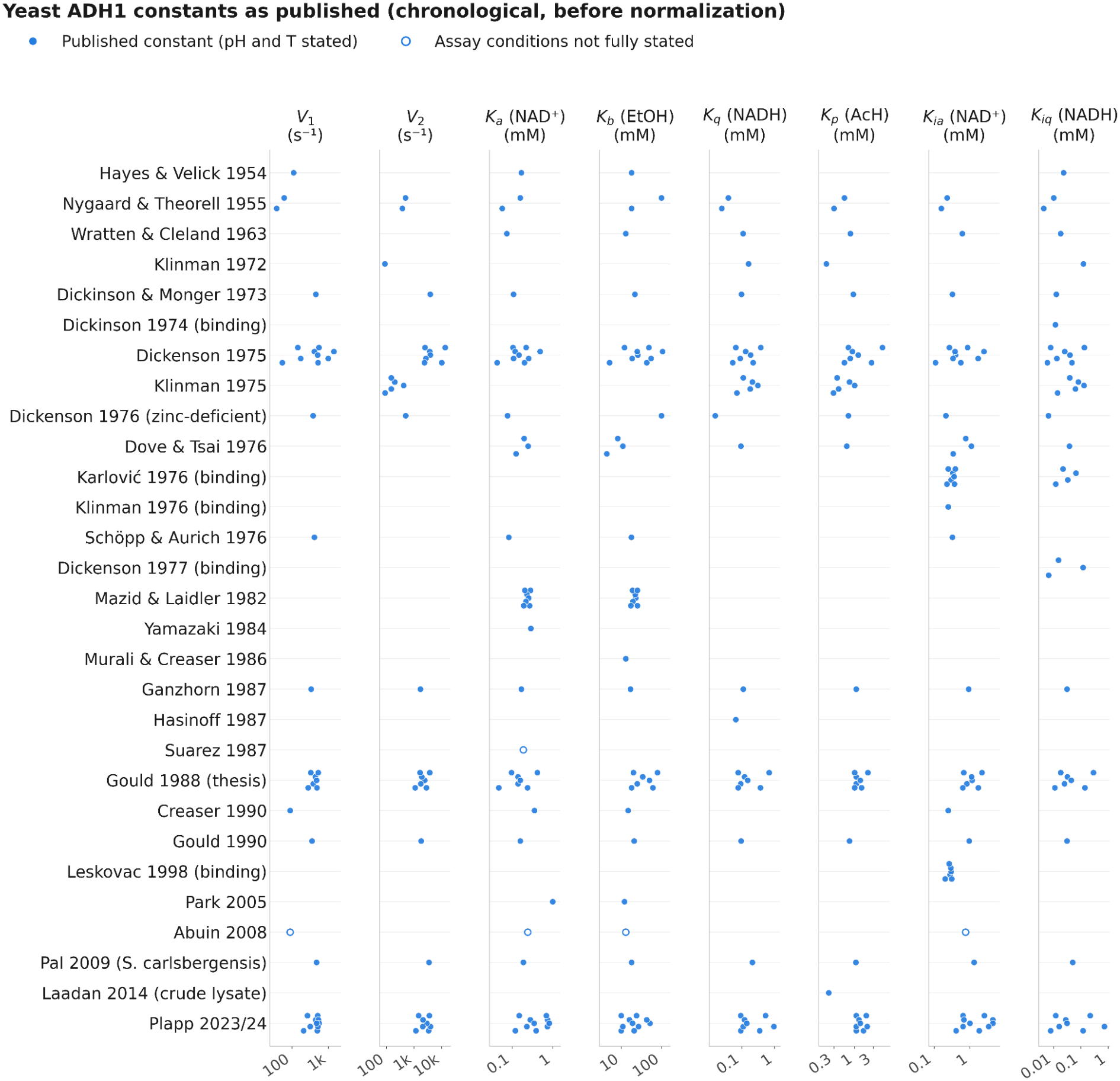
Published steady-state kinetic constants for wild-type yeast ADH1 before condition normalization, sorted chronologically from oldest (top) to newest (bottom). Reported values are converted into unified Cleland notation and common units (s⁻¹ and mM; Table 2) without pH, temperature, or active-site adjustment; open circles mark studies with incompletely stated assay conditions. As-published pH trends appear in Supplementary Figure S5. [typesetting note: 2-column width]

This apparent chaos reflects measurement across inconsistent experimental conditions rather than irreproducible enzymology. Across the published corpus, assays span more than four pH units (pH 5.7–10.2), nearly 30 °C in temperature (13.5–43.5 °C), diverse buffer and salt systems, and incompatible active-site counting conventions (1, 2, 2.7, or 4 sites per tetramer). Even individual laboratories display wide horizontal scatter in **Figure 4** because their pH-profile and temperature-series rows were collected across markedly different conditions.

#### 2.3.2 Objective criteria for grading literature sources

Before quantitative normalization, each reviewed paper was assigned a quality tier (A, B, or C) alongside its compiled assay conditions (temperature, pH, buffers, ionic strength, enzyme source, and substrates) in data/summary/assay_conditions.csv and data/screening/paper_quality.csv (overview in **Supplementary Table S6**) using the following criteria:

##### Tier A (core model inputs)

Measured complete wild-type ethanol/acetaldehyde steady-state constants (or high-ethanol product inhibition) with well-documented assay conditions, verifiable primary tables, and Haldane K_eq_ consistency within 1.2–3-fold [18,21,22,35,36,43,45]. **Tier B (specialized or partial inputs):** Reliable for a focused purpose, such as equilibrium constants [12,49], mechanism and K_m_/K_i_ constants [14,73,74], direct coenzyme binding [17,47,75–77], isotope effects [27,29–31], *S. carlsbergensis* characterization [46], or 3D structure [3,7,8]. Four independent Tier B papers contributed K_m_ and K_i_ values (but not turnover numbers) to the consensus fit. **Tier C (excluded from wild-type constants):** Studies reporting only mutants while quoting wild type second-hand, missing critical conditions (temperature, units, or buffer), using crude lysates or zinc-deficient enzyme forms, or displaying severe systematic kinetic outliers.

##### Note

citation count was evaluated and rejected as a proxy for kinetic reliability. The two most recent Tier A sources [43,45] have fewer than 10 citations each yet provide the cleanest Haldane-consistent wild-type pH profiles across pH 6.0–9.2. Conversely, Klinman (1975) [25] is cited by 10 other laboratories in the curated corpus (45 total citations) yet reports V₂ values 4- to 7-fold lower than any Tier A study (likely in part because enzyme concentration was normalized to an assumed 300 U mg⁻¹ ethanol standard rather than titrated, whereas the Iowa standard ethanol assay yields ∼400 s⁻¹; B. V. Plapp, personal communication), and Klinman (1972) [24] (118 citations) assayed all reactions in 20% glycerol and had its acetaldehyde constants superseded by the 1975 paper.

Even before condition normalization, **Figure 4** and the quality audit identified several outlier groups that were excluded from the consensus fit. These include severe reduction-rate outliers [24,25] and Nygaard & Theorell [13], non-standard preparations such as zinc-deficient enzyme [20] and crude yeast lysates [78], and untitrated total-protein V₁ studies including Hayes & Velick [12], Creaser et al. [79], and Abuín et al. [80]. Each outlier and methodological anomaly is cataloged in **Supplementary Table S7**.

### 2.4 Normalizing data across sources and consensus parameterization

Reconciling the wide pre-normalization spread among the Tier A and Tier B studies in **Figure 4** requires systematically correcting three remaining condition-driven sources of variation: active-site stoichiometry conventions, pH, and temperature.

#### 2.4.1 Active-site stoichiometry conventions

Much of the 2- to 5-fold disagreement among published ADH1 turnover numbers is due to how enzyme concentration is determined and reported by different groups:

##### 1 site per tetramer

Rates normalized to the intact ∼147 kDa tetramer concentration rather than individual subunits [13,80]. (Separately, the Klinman group assumed 4 active sites per 150 kDa tetramer but rescaled enzyme mass to a nominal specific activity of 100 or 300 U mg⁻¹ instead of performing active-site titrations; see [24–27]).

##### 2 active sites per 141 kDa tetramer

Before the amino acid sequence established the ∼147.5 kDa holotetramer mass, laboratories used differing hydrodynamic estimates (150 kDa in Hayes & Velick; 141 kDa from Bühner & Sund). The University of Hull series ([16,18,21,22]) assumed two functional sites per tetramer based on NADH-binding stoichiometry [17], though this may simply reflect ∼50% inactive enzyme in commercial preparations.

##### 4 sites per ∼147–150 kDa tetramer (total subunits) or directly titrated active sites (max 4 per tetramer)

Some studies divided rates by total subunit concentration from protein mass without titration (4 subunits per tetramer; [12,14,79]), or assumed 2.7 sites per tetramer [73]. By contrast, the Iowa series from 1987 onward ([3,33,36]) started from total protein (4 potential sites per tetramer) and measured the fraction of functional active sites directly by NAD⁺ + pyrazole difference titration, finding that 50–90% of subunits (mean ∼72%, or ∼2.9 of 4 sites per tetramer) are active. Even in rapidly purified overexpressed yeast preparations, this incomplete occupancy may reflect loss of catalytic or structural zinc, thiol oxidation, or minor proteolytic clipping (B. V. Plapp, personal communication) (see also [74]).

For illustration, the published value of V₂ is ∼3850 s⁻¹ in [16] (25 °C, pH 7.05, 2 sites/tetramer) versus 1800 s⁻¹ in [36] (30 °C, pH 7.3, titrated sites). Converting both to a per-subunit basis narrows the 2.1-fold gap to ∼1925 vs. ∼1260 s⁻¹ (1.5-fold before pH and temperature adjustment), resolving much of the apparent conflict. In the ADH1_Sc consensus model, turnover numbers (V₁, V₂) are defined per functional active site: starting from total protein gives 4 sites per tetramer, multiplied by the active-site occupancy factor (site_frac, equal to 1 when titrated active sites are entered directly). In the consensus fit, absolute rates were anchored to the Iowa titrated active-site basis and Hull rates were scaled (∼1.9-fold) to match. Because buffer, enzyme sequence, and titration method vary together across labs, this empirical factor absorbs net inter-lab turnover offsets (in fact, the fitted 1.88-fold factor also matches the 1.9-fold *S. carlsbergensis* vs. *S. cerevisiae* V₂ ratio in **Table 1**, so sequence differences between commercial ScbADH1 and recombinant SceADH1 may contribute as well; regression details in **Supplementary Text S8**).

#### 2.4.2 Hierarchical log-scale regression across pH and temperature

To combine curated constants from Tier A and Tier B sources, specifically three large pH/temperature series ([43,45] (treated as one Plapp series), [18], and [35]) plus single-condition studies ([36], sharing pH 7.3 measurements with the 1988 thesis, and K_m_/K_i_ values from [12,14,73,74]), constants were fitted jointly on a log₁₀ scale (Eq. 13; analysis/02_hierarchical_fit/fitlib.py), where y_i,q_ denotes an individual measured kinetic constant of type q (V₁, V₁/K_a_, V₁/K_b_, V₂, V₂/K_q_, V₂/K_p_, or K_iq_) from study i. Working on a log scale turns multiplicative differences between laboratories (such as a 20% offset or a 2-fold scaling factor) into simple additive terms:

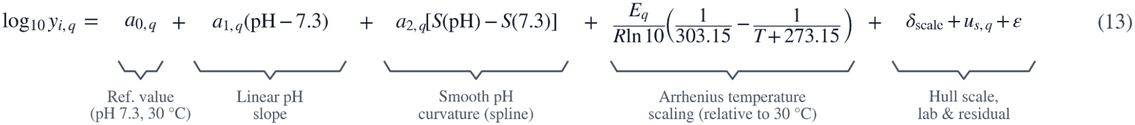

Each term captures one physical or experimental source of variation:

##### Reference value and pH curve (a₀, a₁, a₂)

a₀ is the consensus log₁₀ value at pH 7.3 and 30 °C, and S(pH) is a 3-knot natural cubic spline anchored at pH 6.2, 7.4, and 8.8. (Conceptually, cubic spline fitting is directly analogous to the older engineering technique of bending thin, flexible strips of wood to draw smooth curves through plotted data points, capturing curved pH profiles without artificial oscillations at the ends; **Figure 5**.)

**Figure 5.**
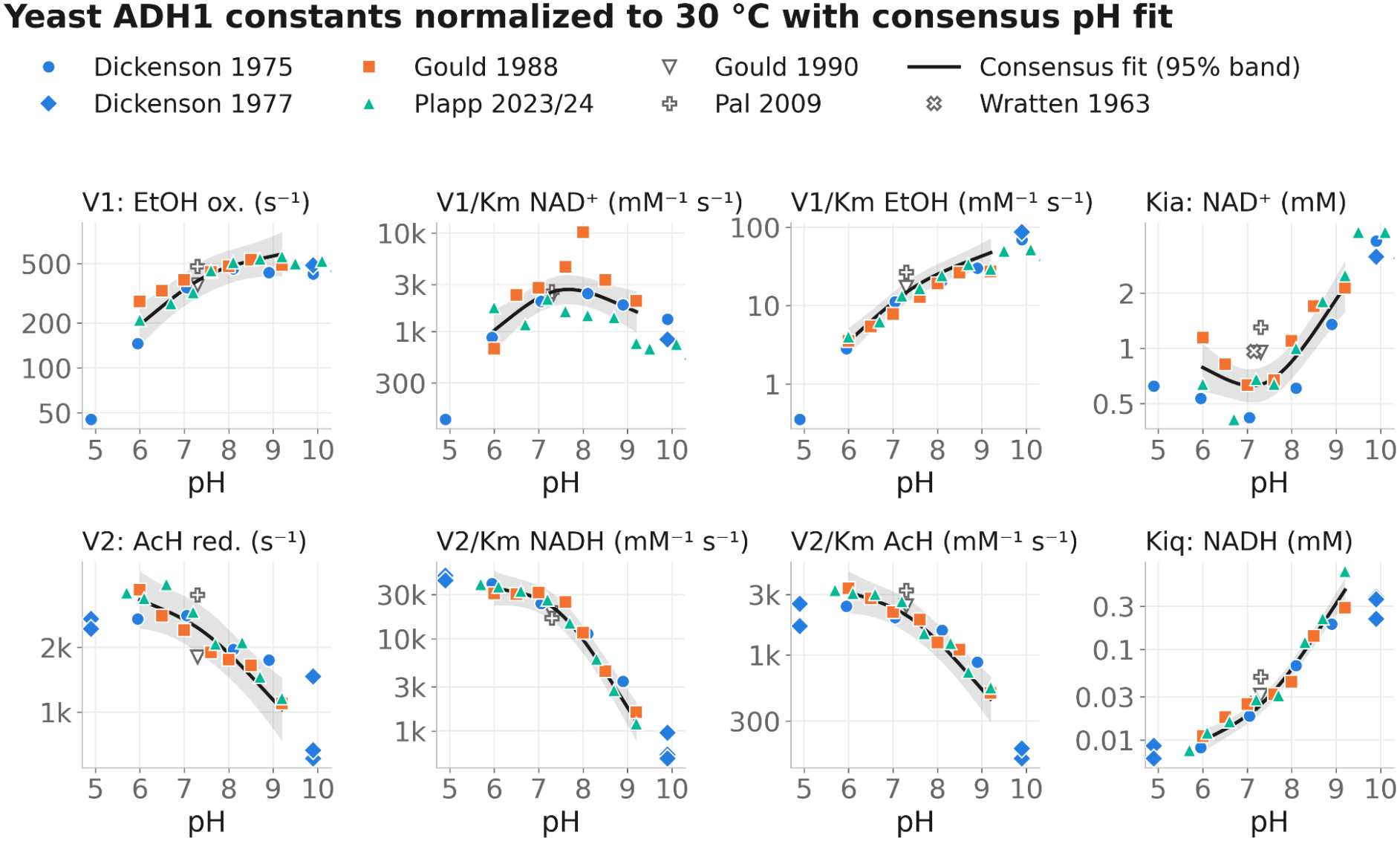
Normalized steady-state kinetic constants of yeast ADH1 across pH 6.0–9.2 with the 3-knot natural cubic spline consensus fit. Data from [18,21] (i.e. Hull series; shifted to 30 °C and divided by the 1.9-fold active-site scale factor), [35,36,43,45]. Solid black curves show the consensus fit with shaded 95% confidence bands; unadjusted as-published values appear in **Supplementary Figure S11**. [typesetting note: 2-column width]

##### Temperature scaling (E_q_)

**E**_q_ is an apparent Arrhenius activation energy (kJ mol⁻¹) that shifts measurements from temperature T (°C) onto 30 °C (303.15 K) in Eq. 13. Because multi-temperature kinetic data come from a single pH 7.05 series (**Figure 6**), the model assumes pH–temperature separability, leaves inhibition constants unscaled at 25–30 °C, and treats apparent E(K_p_) as combining free-acetaldehyde binding with temperature-dependent acetaldehyde hydration. As an independent external check excluded from the fit, fluorescence coenzyme-binding data from Karlović et al. [75] closely match the steady-state temperature slope for K_iq_ (NADH) but show a much shallower slope for K_ia_ (NAD⁺), underscoring why independent multi-temperature kinetics on recombinant ADH1 are needed (Section 3.1).

**Figure 6.**
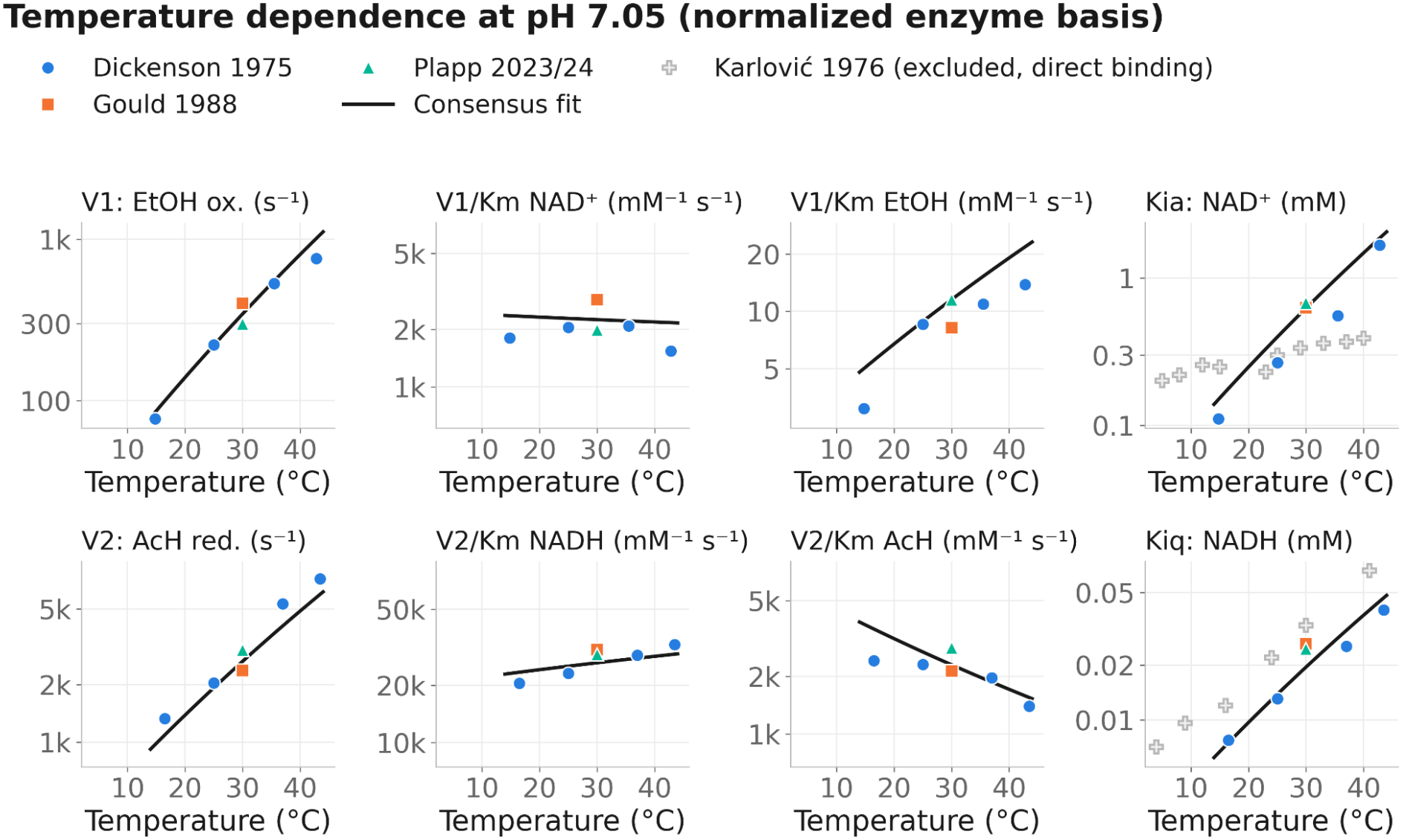
Arrhenius temperature dependence of yeast ADH1 steady-state constants at pH 7.05 (shifted onto the common active-site basis). Blue circles are measured steady-state rows from Dickenson & Dickinson (1975a) [18] (Tables 1–3, 14.8–43.5 °C), which provide the sole multi-temperature steady-state kinetic dataset driving all fitted Arrhenius slopes (black lines). Orange squares [35] and green triangles [43,45] show single-temperature (30 °C) measurements adjusted to pH 7.05 for comparison. Light-grey plus symbols in the K_ia_ and K_iq_ panels show independent equilibrium coenzyme-binding measurements from Karlović et al. (1976) [75] (fluorescence titration at pH 7.0, 4–41 °C), intentionally excluded from the regression fit. [typesetting note: 2-column width]

##### Active-site scaling (δ_scale_)

A single shared scale factor is needed to align the Hull turnover numbers (2 sites per tetramer) to the Iowa titrated active-site convention (Section 2.4.1; mathematical details in **Supplementary Text S8**).

##### Balancing multi-point and single-point studies

**(u_study,q_ and ε):** Without a study-level offset, three large pH series (56–60 points each) would drown out single-condition studies such as [36] or [14]. A random per-paper offset u_study,q_ ∼ N(0, τ²) was also included alongside within-paper scatter ε ∼ N(0, σ²). This lets the multi-pH series determine curve shapes (which can float up or down by the random offset) while allowing each study to contribute fairly to the overall consensus level. Because only the Iowa and Hull groups reported active-site-normalized turnover numbers in the Tier A core, consensus V₁ and V₂ levels rest primarily on those two laboratories, whereas K_m_ and K_i_ draw from a broader multi-laboratory set.

Between-paper (τ) and within-paper (σ) scatter are estimated directly from the data, and down-weighting large residuals prevents isolated outlier points from pulling the consensus curves (statistical details in **Supplementary Text S8**). Finally, K_eq_ (25 °C) and ΔH° = 47 kJ mol⁻¹ are included as thermodynamic priors (SD = 0.035 log₁₀ units and 3 kJ mol⁻¹), coupling K_ia_ to the remaining constants via the Haldane relation throughout the fit. Half of all measurements fall within 18% of the resulting curves (constant-level vs. rebuilt rate-level comparison in **Supplementary Table S9**; spline coefficients in **Supplementary Table S10**; **Figures 5 and 6**; unadjusted pH profiles in **Supplementary Figure S11**).

#### 2.4.3 Post-normalization inter-study agreement, consensus parameters, and buffer effects

Once the active-site scale factor, pH spline, and Arrhenius temperature adjustments were applied to shift studies onto a common reference condition (pH 7.3, 30 °C, titrated active-site basis), the apparent multi-order-of-magnitude disagreement of **Figure 4** was substantially reduced (**Figure 7**; **Table 5**; full study-by-study breakdown in results/all_sources.csv and results/parameter_ranges.csv). Across Tier A and Tier B sources, total inter-study spreads were reduced from 125-fold to 3.5-fold for K_iq_, 26-fold to 3.9-fold for V₁, 12-fold to 2.1-fold for V₂, 21-fold to 3.0-fold for K_b_, 19-fold to 3.3-fold for K_q_, 9.3-fold to 2.9-fold for K_p_, 19-fold to 8.7-fold for K_a_, and 39-fold to 7.8-fold for K_ia_ (with geometric SDs falling from 1.58–3.04 before normalization to 1.21–1.56 afterward). On this normalized scale, maximum rates (V₁, V₂) and NADH/acetaldehyde constants (K_p_, K_q_, K_iq_) agree within 1.3- to 1.8-fold (95% inter-study ranges), while K_b_ (ethanol) and the NAD⁺ constants (K_a_, K_ia_) agree within ∼1.9- to 2.0-fold. For K_ia_ and K_iq_, competitive product inhibition (NAD⁺ vs. varied NADH, or NADH vs. varied NAD⁺) is much more reliable than initial-velocity fits alone (B. V. Plapp, personal communication). On this normalized scale, the Tier C outliers from Section 2.3.2 (**Supplementary Table S7**, D06–D07, D10–D11) stand out clearly against the tight Tier A/B consensus band (**Figure 7**).

**Figure 7.**
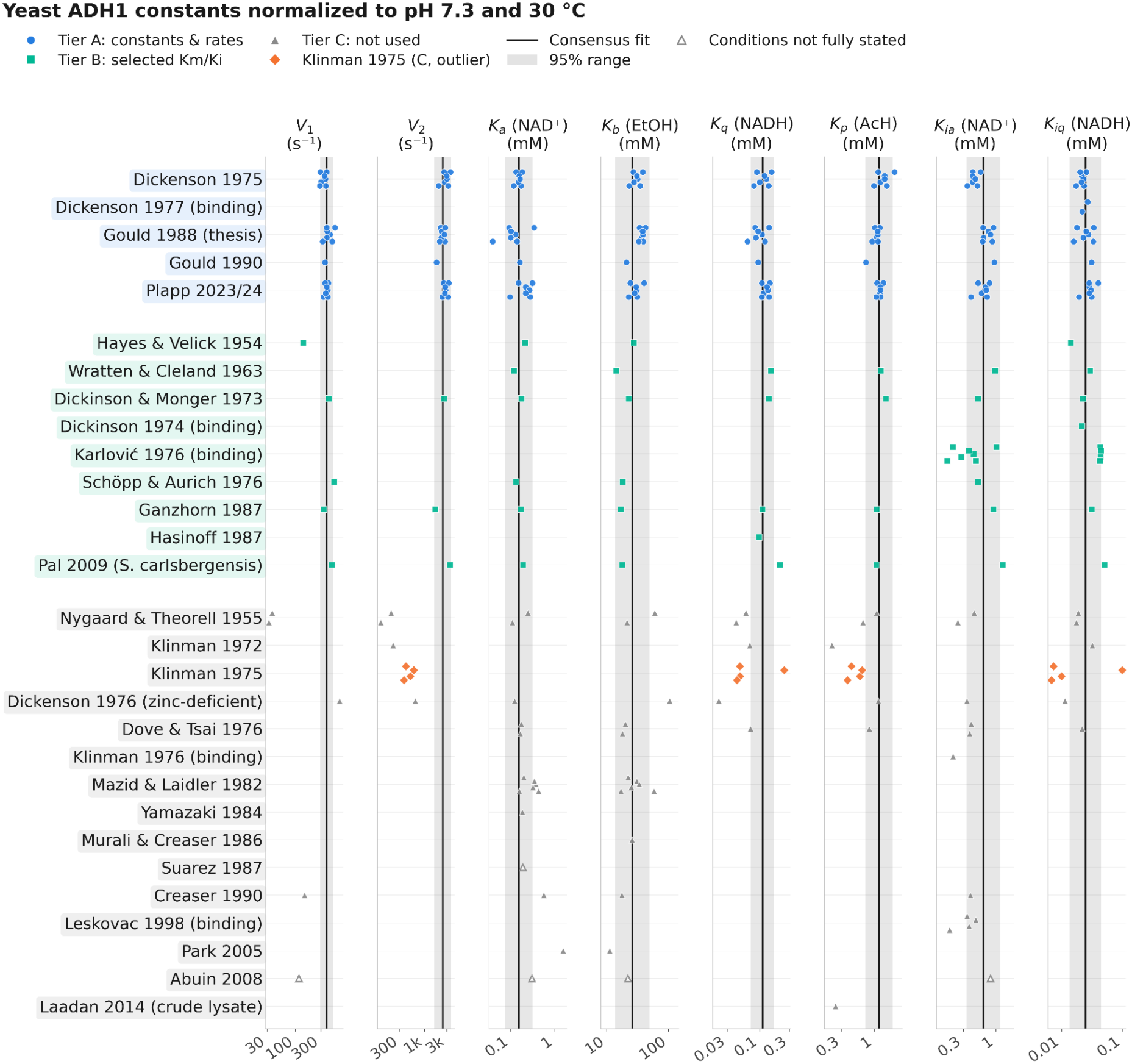
Literature steady-state constants for wild-type yeast ADH1 normalized to pH 7.3 and 30 °C (compare unnormalized published values in Figure 4). After normalization, rows are grouped by quality tier with light blue (Tier A), light green (Tier B), and light grey (Tier C) shading behind study labels; vertical black lines mark consensus values and grey vertical bands show 95% inter-study ranges. Orange diamonds mark Klinman (1975; plotted alongside Klinman 1972 [24,25] and Nygaard & Theorell 1955 [13]), and open triangles mark studies with incompletely stated conditions. [typesetting note: 2-column width]

**Table 5.** Consensus steady-state kinetic constants for yeast ADH1 at pH 7.3 and 30 °C and normalized individual study values.*

| **Constant (pH 7.3, 30 °C)** | **Consensus** | **95% Inter-study range (factor)** | **Dickenson 1975\*** | **Ganzhorn 1987‡** | **Gould 1988** | **Gould 1990** | **Pal 2009‡** | **Plapp 2023/24** |
|---|---|---|---|---|---|---|---|---|
| V<sub>1</sub>, ethanol ox. (s<sup>−1</sup>) | **384** | 293–502 (1.31×) | 335 | 340 | 421 | 360 | 480 | 380 |
| V<sub>2</sub>, acetaldehyde red. (s<sup>−1</sup>) | **2460** | 1620–3740 (1.52×) | 2830 | 1700 | 2420 | 1800 | 3500 | 2760 |
| K<sub>a</sub>, NAD<sup>+</sup> (mM) | **0.153** | 0.076–0.309 (2.02×) | 0.151 | 0.17 | 0.112 | 0.160 | 0.19 | 0.206 |
| K<sub>b</sub>, ethanol (mM) | **26.1** | 13.7–49.6 (1.90×) | 30.3 | 17 | 37.5 | 21.0 | 18 | 29.2 |
| K<sub>ia</sub>, NAD<sup>+</sup> (mM)† | **0.635** | 0.337–1.20 (1.89×) | 0.447 | 0.92 | 0.744 | 0.950 | 1.30 | 0.617 |
| K<sub>p</sub>, acetaldehyde (mM) | **1.20** | 0.72–1.99 (1.66×) | 1.41 | 1.1 | 1.10 | 0.74 | 1.08 | 1.24 |
| K<sub>q</sub>, NADH (mM) | **0.111** | 0.072–0.171 (1.54×) | 0.113 | 0.11 | 0.097 | 0.094 | 0.21 | 0.123 |
| K<sub>iq</sub>, NADH (mM) | **0.0246** | 0.014–0.044 (1.80×) | 0.0215 | 0.031 | 0.0242 | 0.031 | 0.050 | 0.0279 |

*\*Dickenson 1975 rates divided by the fitted 1.9-fold active-site convention factor (so the 1.3–1.5-fold V<sub>1</sub> and V<sub>2</sub> inter-study ranges reflect agreement after applying this fitted Hull–Iowa scaling factor); all studies shifted to pH 7.3, 30 °C using the consensus spline/Arrhenius model.*
*†Computed from the Haldane relation in the consensus model.*
*‡Held out from the hierarchical consensus fit (independent cross-check studies; **Supplementary Text S8**). Consensus values are on a titrated active-site basis with 95% inter-study reasonable ranges. Constants-only inhibition defaults (ADH1\_Sc\_constants\_only in ADH1\_Sc.ant): K<sub>ip</sub> = 1.5 mM [36], K<sub>ib</sub> = 70 mM and K<sub>ib2</sub> = 200 mM [22]; globally refitted inhibition parameters in the primary recommended model (ADH1\_Sc.ant, Section 2.5): K<sub>ip</sub> = 5.37 mM, K<sub>ib</sub> = 49.6 mM at pH 7.3 (log<sub>10</sub> slope −0.143 per pH unit), K<sub>ib2</sub> = 181 mM, and phenomenological high-ethanol term K<sub>eb</sub> = 874 mM.*

Checking the consensus model against independent studies not used during fitting confirms that pH, temperature, and active-site normalization substantially reduces apparent inter-laboratory scatter: excluded wild-type studies typically agree within 1.2–1.9-fold of the consensus prediction, distinguishing normal laboratory variation from genuine outliers such as Klinman (1975) [25] (2.6–3.4-fold; full per-study checks in results/held_out_check.csv and **Supplementary Text S8**).

Buffer and ionic strength effects (analysis/03_buffer_and_stability/compare_buffers.py, results/direct_tests.csv, **Supplementary Figure S12**): The Tier A and core comparison studies span three main buffer systems: (i) 83 mM potassium phosphate + 40 mM KCl [33,36,46], which tends to give lower K_b_ (17–21 mM) and higher K_ia_ (0.92–1.3 mM); (ii) pyrophosphate + sodium phosphate at I = 0.1 [35,43,45], which gives higher K_b_ (29–38 mM) and lower K_ia_ (0.62–0.74 mM); and (iii) KCl-free sodium phosphate at I = 0.1 used by the Dickinson/Hull group [18], which similarly gives K_b_ = 30.3 mM and K_ia_ = 0.45 mM. Across all three buffer systems, however, no consistent buffer effect exceeds ∼1.5-fold, and buffer identity alone does not explain why wild-type V₂ is 1800 s⁻¹ in phosphate + KCl [36] versus 2910 s⁻¹ in pyrophosphate [45] (in fact, for the H45R/H49Q mutant (H44R/H48Q in mature numbering), phosphate raised V₂ relative to pyrophosphate [44]). Because buffer, ionic strength, K⁺, and laboratory covary in the published literature, only a controlled factorial experiment can decouple them, representing a useful direction for future experimental work.

#### 2.4.4 Steady-state versus elementary-step models

The consensus model presented in Sections 2.2.4 and 2.4.3 is a steady-state model: it expresses reaction velocity as a closed-form algebraic function of metabolite concentrations parameterized by macroscopic Cleland constants (V₁, V₂, K_a_, K_b_, K_p_, K_q_, K_ia_, K_iq_, K_ip_, K_ib_, K_ib2_, K_eb_), which are the summary quantities most often reported in the yeast ADH1 literature. An elementary-step model instead represents each binding, dissociation, and chemical transformation explicitly with forward and reverse microscopic rate constants (k₁–k₁₈, **Figure 2A**) and tracks each enzyme intermediate (E, E·NAD⁺, E·NADH, ternary complexes, and dead-end species) as its own state variable. Although both formulations describe the same catalytic mechanism, they differ fundamentally in how thoroughly they synthesize experimental knowledge, what physical constraints they enforce, and what primary data they require.

#### 2.4.5 Why elementary-step models provide a stronger framework for quantitative synthesis

From a mechanistic standpoint, elementary-step models are superior vehicles for synthesizing biochemical knowledge across a field for several reasons:

##### 1. Integration of diverse experimental modalities

A steady-state rate law can only ingest steady-state initial-velocity constants. An elementary-step model can be fitted jointly to and tested against multiple data types: equilibrium coenzyme binding (measuring k₂/k₁ and k₇/k₈ directly, which gives a Haldane-independent estimate of K_ia_; **Table 5**), stopped-flow binding and displacement kinetics (resolving k₇ and k₈ separately), pre-steady-state bursts and single-turnover traces, primary deuterium isotope effects [24,29], measured equilibrium ternary-complex distributions ([E·NADH·acetaldehyde]/[E·NAD⁺·ethanol] ≈ 0.11; [23]), and dead-end/product-inhibition dissociation constants [22]. Much of this data already exists for yeast ADH1, but remains scattered across studies that report no steady-state constants and therefore cannot enter a steady-state consensus fit.

##### 2. Direct connection to underlying chemistry and mechanism

In the steady-state consensus model, pH and temperature enter empirically via fitted kinetic constants and apparent Arrhenius energies (**Supplementary Table S10**). In an elementary model, pH enters directly through protonation equilibria of specific enzyme states, such as the weak (∼4-fold across pH 7–9) pH dependence of NAD⁺ binding in yeast ADH1 (apparent pK = 8.1 ± 0.2 in free enzyme shifting to 9.1 in E·NAD⁺, with limiting K_ia_ = 0.54–4.9 mM; [35,43]) alongside the catalytic proton-relay ionizations (pK ≈ 7.3–7.8) that govern turnover, with proton release occurring after hydride transfer [23]. A small set of physical pK_a_ values then places the pH dependence of K′_eq_ on the right step automatically. Similarly, the temperature dependence of individual elementary steps automatically obeys the overall reaction enthalpy (ΔH° = 47 kJ mol⁻¹ [54]). Effects of ionic strength and competing buffer anions enter directly at coenzyme-binding steps rather than appearing as unexplained shifts in K_a_ or K_q_, and single-site mutations map onto one or two altered rate constants rather than shifting all eight steady-state constants at once [40]. Extra reactions, such as acetaldehyde hydration [15], slow acetate formation [81], or high-ethanol inhibition [22], can be added directly as new species and steps without re-deriving a closed-form rate law.

##### 3. Built-in thermodynamic and mechanistic consistency

Detailed balance holds automatically across pH and temperature, and mechanistically inconsistent combinations of steady-state constants are automatically excluded whenever elementary rate constants remain positive.

##### 4. Validity away from steady state

Because bound coenzymes are tracked as distinct pools, elementary models remain accurate when enzyme concentrations approach or exceed [NAD⁺], [NADH], or K_iq_ (such as in concentrated cell extracts, in vitro cascades, and stopped-flow transients), where steady-state equations misstate both velocity and free coenzyme levels.

#### 2.4.6 Practical limitations of elementary-step models today

Despite their conceptual advantages, elementary-step models face certain practical obstacles for yeast ADH1 at present: (i) most microscopic rate constants around the central complex (k₃– k₆, or additional isomerization and proton-release steps) are non-identifiable from steady-state initial velocities alone; (ii) direct transient measurements are unusually difficult because yeast ADH1 is ∼100-fold faster than horse liver ADH (with microscopic rates ≥ 1,000 s⁻¹ approaching stopped-flow dead times; B. V. Plapp, personal communication); (iii) consequently, far fewer primary papers report elementary rate constants than steady-state constants, so a purely elementary consensus would rest on a tiny fraction of the literature; (iv) compiled steady-state sets generally cannot be inverted without refitting or extending the mechanism; and (v) elementary ODEs introduce six or more enzyme species with rate constants spanning 10² to 10⁸ M⁻¹ s⁻¹, increasing stiffness during parameter estimation and requiring users to supply (or estimate) a conserved active-site concentration E_t_ (Section 2.4.1).

#### 2.4.7 Why archiving primary experimental data is essential: the Gould (1988) example

These limitations point directly to a critical weakness in traditional enzymology publishing: when a study reports only fitted steady-state parameters, valuable experimental information is irreversibly lost. Publishing only summary tables discards the full parameter covariance structure, obscures mechanistic-bound violations (until someone attempts to invert the constants), and prevents future researchers from testing alternative kinetic schemes or fitting elementary-step models directly to the underlying measurements.

Preserving primary initial-velocity measurements (or better yet, the progress curve data these initial-velocity measurements are derived from) resolves this bottleneck because the same raw dataset can be used to fit both steady-state and elementary-step models on an equal footing. Gould’s [35] pH 7.3 dataset of 192 raw initial velocities across 6 wild-type experiments at 30 °C (Figs. 5A–D, 7A, and 9, covering both directions, all four product-inhibition patterns, and ethanol saturation; Section 2.5) provides a concrete illustration. Because per-experiment active-site concentrations were unknown and floated freely across Gould’s six experimental blocks, absolute velocity scale is mathematically unidentifiable. This was resolved by anchoring V₁ = 360 s⁻¹ (Gould & Plapp’s published value) to set the overall rate units for V₂ and the elementary k values without constraining the dimensionless mechanistic ratios k₂/V₂ or k₇/V₁. This also fixed K_eq_ = 2.81 × 10⁻⁴ to enforce thermodynamic consistency rather than letting compensatory shifts among K_m_ and K_i_ drift away from equilibrium. This left 8 free steady-state parameters (V₂, K_a_, K_b_, K_p_, K_q_, K_iq_, K_ip_, K_ib_) versus 6 free minimal elementary-step parameters (k₁, k₂, k₃, k₄, k₇ − V₁, k₈, with k₅ fixed by V₁ and k₆ by detailed balance). Fitting both forms directly to these 192 rates (analysis/05_elementary_vs_ss/fit_elementary_vs_ss.py) yielded virtually identical in-sample goodness of fit (7.7% vs. 7.8% RMS error per rate) and closely recovered Gould & Plapp’s (1990) published constants (V₂ = 1,735–1,816 s⁻¹, K_ia_ = 1.06–1.09 mM; **Table 6**), with comparable out-of-sample accuracy (13.0% steady-state vs. 13.9% elementary-step leave-one-experiment-out error) using two fewer free parameters while obeying all mechanistic bounds by construction (k₂/V₂ = 1.68, k₇/V₁ = 1.07, placing NADH release near rate-limiting). Had only summary constants survived, this direct side-by-side comparison of steady-state and elementary-step formulations on the underlying velocities would not have been possible.

**Table 6.** Direct comparison of steady-state and minimal elementary-step fits to Gould’s (1988) primary pH 7.3 wild-type ADH1 initial velocities.

| **Model Form Fitted to Raw Rates\*** | **RMS Error (LOO)** | **V<sub>2</sub> (s<sup>−1</sup>)** | **K<sub>ia</sub> (mM)** | **K<sub>iq</sub> (mM)** | **Mechanistic Bounds Met?** |
|---|---|---|---|---|---|
| Steady-state rate law (unconstrained) | 7.7% (13.0%) | 1,735 | 1.06 | 0.024 | Yes (k<sub>7</sub>/V<sub>1</sub> = 1.21) |
| Minimal elementary mechanism | 7.8% (13.9%) | 1,816 | 1.09 | 0.022 | Yes (k<sub>7</sub>/V<sub>1</sub> = 1.07) |

*\*6 experiments from R. Gould thesis. Thesis Figs. 5A–D, 7A, and 9; pH 7.3, 30 °C, corrected K<sub>eq</sub>, V<sub>1</sub> fixed at 360 s<sup>−1</sup>*

The existing ADH1 literature consists predominantly of steady-state constants, and most genome-scale or central-carbon pathway models [60,62] expect closed-form rate laws. I have therefore provided the primary consensus model in steady-state form (ADH1_Sc.ant) for routine pathway simulations at low enzyme concentrations. However, when enzyme concentrations approach coenzyme levels, or when simulating fast transients, elementary-step models (such as ADH1_Gould1988_elementary in the ADH1_Sc.ant file) are recommended. Furthermore, elementary-step formulations also offer the cleanest long-term framework for integrating future multi-modal kinetic datasets (Sections 3.1–3.2).

### 2.5 Validation and global refitting against primary and digitized literature rate data

Published summary constants alone cannot verify how accurately a consensus rate law reproduces raw experimental velocity curves across laboratories, substrates, and product-inhibition regimes. To test and refine the consensus model directly against primary experimental observations (using published literature data), two complementary rate datasets were assembled (extraction, digitization, calibration, and fitting methods in Section 4.2 and **Supplementary Text S8**): (i) wild-type initial velocities across 38 thesis-matched experiments (pH 6.0–9.2, 30 °C) from R. M. Gould’s 1988 PhD thesis rmg.std archive (supplied by B. V. Plapp, retaining all wild-type datasets matched to figures and tables in the published thesis; block-by-block mapping in data/sources/ADH375_Gould1988/Gould1988_rmg_raw_rates.csv) [35,36], whose raw velocities were never fitted (since Gould’s summary constants entered Stage 1, this tests curve-level prediction; rebuilding Stage 1 without Gould gives nearly identical results, Section 2.5.1); and (ii) digitized rate and ethanol-inhibition panels from Wratten & Cleland [14] (Figs 1–3), Dickinson & Monger [16] (Figs 1 and 3), Dickenson & Dickinson [22] (Figs 2a, 3a, 4–7, up to 1.08 M ethanol across four pH values), and Abuín et al. [80] (Fig. 2).

#### 2.5.1 Direct prediction of raw rates and nested global refinement

Single-experiment enzymology studies traditionally choose the simplest rate law that fits one dataset to avoid overfitting, which can leave small systematic deviations unmodeled. Fitting datasets from multiple laboratories together allows extra mechanistic and empirical terms to be tested rigorously. I compared the constants-only consensus (M0), nested empirical inhibition refinements (M1–M4; Eqs. 10–12), the full **Figure 2A** King–Altman rate law (M4_KA; Eqs. 6–9), and a full joint constants-plus-rates fit (M5) with thermodynamic K_eq_ fixed at 10.3 pM (25 °C, ΔH° = 47 kJ mol⁻¹) and one free enzyme scale per panel (fitting protocol in Section 4.2 and **Supplementary Text S8**), scoring each variant on digitized fit error, leave-one-paper-out cross-validation, and Gould’s unfitted raw initial velocities (**Table 7**).

**Table 7.** Comparison of the constants-only consensus (M0), nested global inhibition refits (M1–M4), the full King–Altman model (M4_KA; Eqs. 6–9), and a full joint constants-plus-rates fit (M5) across the digitized historical panels, leave-one-paper-out cross-validation, and Gould’s unfitted raw initial velocities (pH 6.0–9.2).

| **Model Variant** | **Free Refitted Parameters** | **Digitized Fit Error** | **Leave-One-Paper-Out Error** | **Gould Raw Rates (Not Fitted)** |
|---|---|---|---|---|
| M0 (ADH1_Sc_constants_only) | None (K<sub>ib</sub> = 70, K<sub>ib2</sub> = 200, K<sub>ip</sub> = 1.5 mM) | 20.6% | 16.8% | 9.9% |
| M1 | K<sub>ib</sub>, K<sub>ib2</sub>, K<sub>ip</sub> | 19.8% | 18.0% | 9.5% |
| M2 | M1 + pH slope of K<sub>ib</sub> | 19.5% | 18.1% | 9.4% |
| M3 | M2 + uncompetitive K<sub>si</sub> (≈35 M, unsupported) | 19.5% | 18.1% | 9.4% |
| M4 (ADH1_Sc, final model) | M2 + phenomenological high-EtOH term (K<sub>eb</sub> = 874 mM) | 15.6% | 15.6% | 8.9% |
| M4_KA (Fig. 2A King–Altman; Eqs. 6–9) | Minor EB loop + abortive EQB (K<sub>IB</sub> ≈ 3.0 M) + pH slope | 17.9% | 25.3% | 9.2% |
| M5 (joint fit, N<sub>eff</sub> = 5) | All core spline/Arrhenius params + M4 | 14.4% | 16.3% | 9.2% |

##### Direct prediction by the constants-only consensus (M0)

Without fitting any raw or digitized rate curves, the Section 2.4 consensus model (K_ib_ = 70 mM, K_ib2_ = 200 mM, K_ip_ = 1.5 mM) predicted published rate curves across five laboratories to 6–18% typical fold error, and predicted absolute velocities within 0.77–1.17× whenever active-site concentration was known. Residual diagnostics showed that systematic misfits were concentrated in the inhibition terms: ethanol inhibition of acetaldehyde reduction strengthens at alkaline pH, and ethanol above ∼0.5 M weakly inhibits ethanol oxidation.

##### Nested global refit of inhibition terms (M1–M4)

Holding the multi-study consensus core fixed and refitting only inhibition terms showed that adding a pH slope on K_ib_ plus a weak high-ethanol inhibition term K_eb_ (M4; Eqs. 10–12) performed best, lowering digitized-panel error from 20.6% to 15.6%, leave-one-paper-out error from 16.8% to 15.6%, and unfitted Gould rate error from 9.9% to 8.9% (**Table 7**). By contrast, adding uncompetitive ethanol binding to E·NADH (M3) had no statistical support, and replacing empirical M4 with the full **Figure 2A** King–Altman equation (M4_KA; Eqs. 6–9) worsened both fit and generalization (17.9% digitized, 25.3% leave-one-paper-out; **Table 7**) because its shared minor-branch factor tightly couples high-ethanol curvature across terms. In M4, the globally refitted inhibition constants are K_ib_ = 49.6 mM at pH 7.3 (falling 0.143 log₁₀ units per pH unit, from 76 mM at pH 6 to 28 mM at pH 9, matching Dickenson & Dickinson’s K_i2_ trend), K_ib2_ = 181 mM, K_ip_ = 5.37 mM, and K_eb_ = 874 mM (±0.08 log₁₀ SE). The upward shift of K_ip_ from the constants-only default (1.5 mM) to 5.37 mM reflects accommodation of the digitized acetaldehyde-inhibition curves alongside partial compensation with the refitted ethanol-inhibition parameters. Including K_eb_ reduced error on Dickenson & Dickinson (1978) Fig. 4 (φ′₁ vs. ethanol) from 42% to 13%, Fig. 2a from 18% to 10%, Fig. 3a from 13% to 7%, and Abuín et al. (2008) Fig. 2 from 13% to 10% (with a minor trade-off on Wratten & Cleland Fig. 1, 6% to 8%).

##### Comparison with a full joint fit of constants and rates (M5)

Releasing all core spline and Arrhenius parameters jointly with the digitized panels (M5) lowered in-sample error slightly (14.4%) but worsened leave-one-paper-out generalization (16.3%) and agreement with published constants (rebuilding Stage 1 without Gould’s constants yielded virtually identical M0/M4 Gould errors of 10.2%/9.5%). I therefore adopted M4 as the final ADH1_Sc model, keeping the multi-study consensus core intact while capturing high-ethanol and pH-dependent inhibition (fitting details in Section 4.2).

#### 2.5.2 Direct visual overlays on published figures and remaining limitations

Projecting the refined M4 curves directly back onto the original scanned figure pages in each publication’s native coordinate system provides a visual indication of agreement between model and experiment (**Figure 8** for selected literature panels; **Supplementary Figure S13** for the full set of calibrated literature panels). Across double-reciprocal initial-velocity plots (1963–2008) and high-ethanol sweeps up to 1.08 M, the unified model reproduced the original curves to 8– 14% error across key panels. Four limitations remain: (i) Dickenson & Dickinson (1978) Figs 5 and 6 (φ′₂ and φ′₁₂ vs. ethanol) still show 31–33% residuals governed solely by core constants; (ii) Abuín et al. (2008) omitted assay temperature (assumed 25 °C); (iii) per-panel scaling evaluates curve shape rather than absolute turnover except where active-site concentration is stated; and (iv) Müller-Hill & Wallenfels’s [15] time courses were excluded because they require explicit integration of acetaldehyde hydration kinetics.

**Figure 8.**
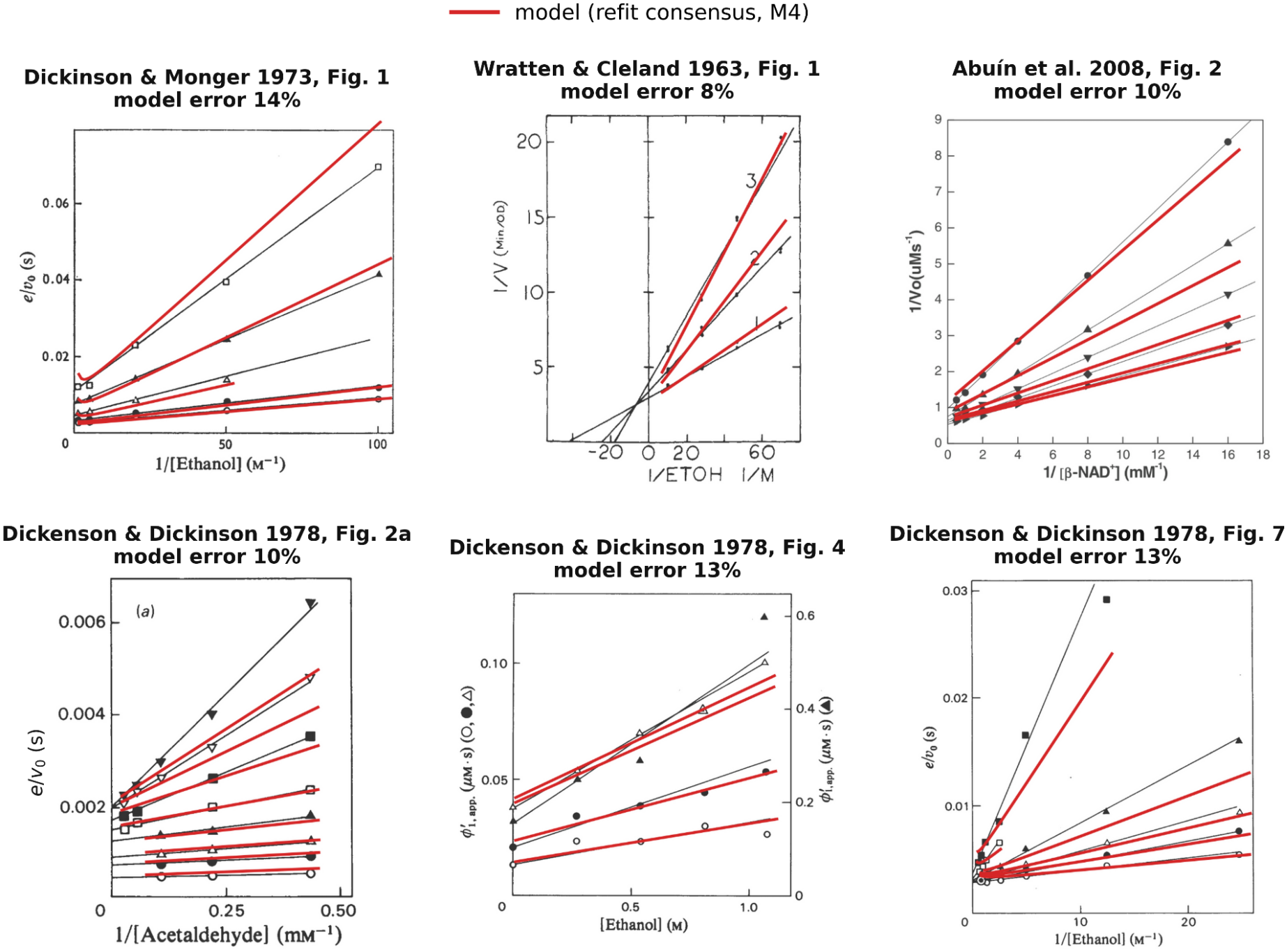
Direct overlays of the globally refitted consensus model (M4, red curves) onto six original published yeast ADH1 kinetic figures spanning 1963–2008. Model curves are projected into each figure’s native coordinates using tick-mark calibrations (one free enzyme-concentration scale per panel or pH series; printed markers are original published data; calibration details in Supplementary Text S8). Top row: ethanol oxidation from Dickinson & Monger (1973, Fig. 1; 14% error) [16], acetaldehyde product inhibition from Wratten & Cleland (1963, Fig. 1; 8% error) [14], and ethanol oxidation from Abuín et al. (2008, Fig. 2; 10% error) [80]. Bottom row: high-ethanol product inhibition of acetaldehyde reduction up to 1.08 M ethanol from Dickenson & Dickinson (1978, Fig. 2a, 10% error; Fig. 4, φ′₁,app across four pH values, 13% error) and acetaldehyde inhibition of ethanol oxidation (Fig. 7, 13% error) [22]. All fitted literature panels and calibrated Gould (1988) thesis panels [35] appear in Supplementary Figure S13. [typesetting note: 2-column width]

### 2.6 Benchmarking the consensus model against existing yeast ADH1 kinetic models

Demonstrating that a kinetic model reproduces the data used to construct it is necessary but not sufficient: a consensus model should also outperform existing models across all types of historical data (equilibria, initial velocities, product inhibition, and pH/temperature series) and generalize when an entire paper is held out. The consensus models developed in this work (ADH1_Sc and ADH1_Sc_constants_only) were compared against six representative published models: Gould & Plapp [36], the Teusink [60] BioModels family, Smallbone et al. [62], Dickenson & Dickinson [18], Leskovac et al. [2], and Hynne et al. [68]. All models were scored across the verified literature datasets spanning 1954 to 2024 (**Figure 9**; analysis/07_model_matrix/).

**Figure 9.**
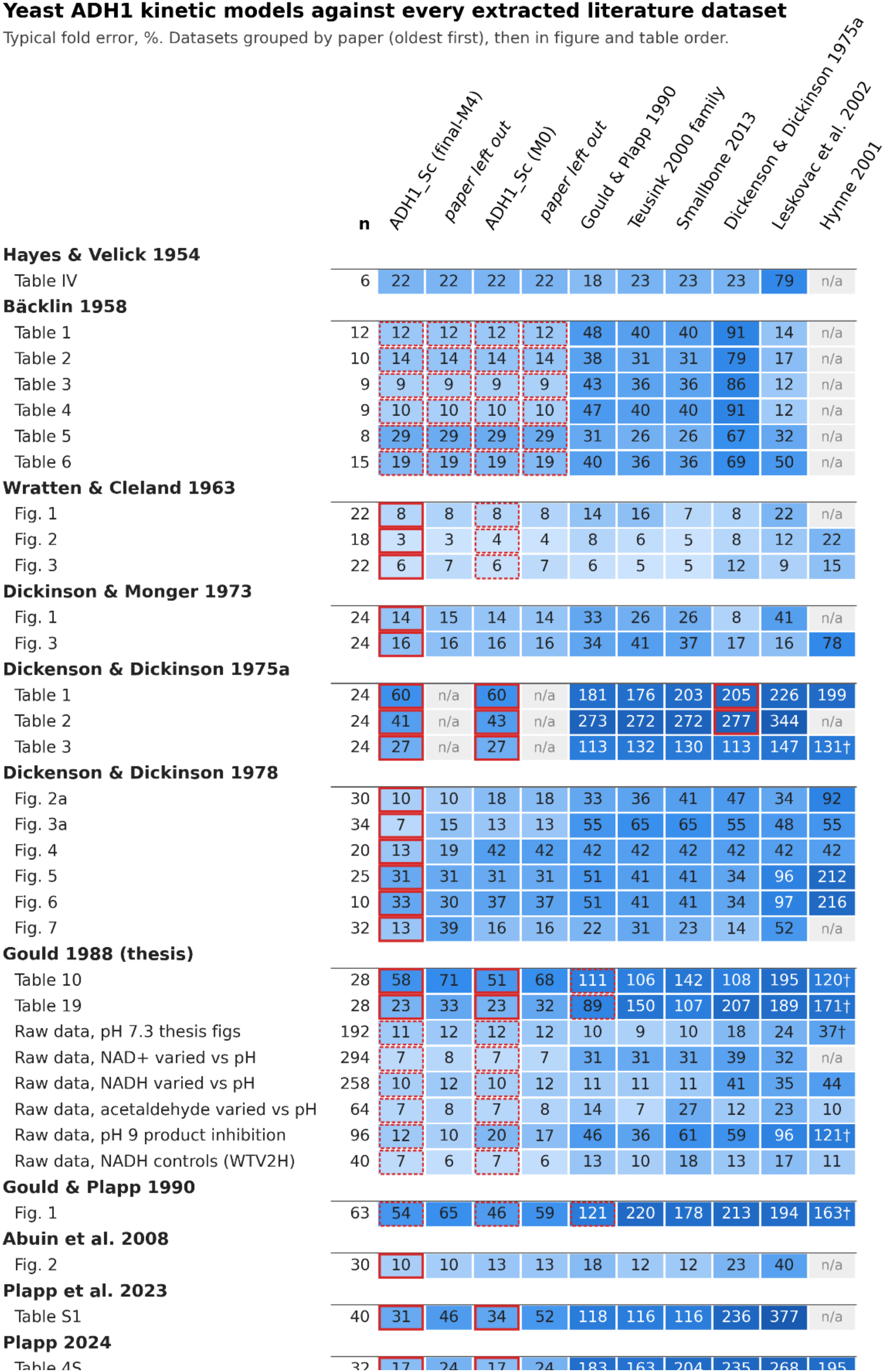
Head-to-head benchmark of yeast ADH1 kinetic models across the verified literature benchmark datasets (1954–2024). Column n gives the number of data points in each dataset (initial rates, Dalziel coefficients, kinetic constants, or K_eq_ values). Each cell gives the typical fold prediction error (%) with all model parameters fixed and only a single enzyme/unit scale per rate experiment, pH series, or turnover-containing table (leaving K_m_, K_i_, K_eq_, and V₂/V₁ unscaled; n/a marks datasets outside a model’s domain, and † marks partial coverage by Hynne et al.’s irreversible equation). Columns compare the final refitted consensus (ADH1_Sc (final-M4)), the constants-only consensus (ADH1_Sc (M0)), leave-one-paper-out cross-validated versions of both (one paper left out per row, refitted from scratch without that target paper; Dickenson & Dickinson (1975a) cannot be left out as the sole multi-temperature series), and six representative published models (the Teusink 2000 family represents [60,61,63–65], which share identical K_m_, K_i_, and K_eq_ constants). Solid red borders indicate data fitted directly by a model; dashed red borders indicate datasets whose derived constants entered the fit. Bottom row: dataset-equal RMS fold error across all benchmark datasets. [typesetting note: 2-column width]

Each published model was scored using its published rate law and parameters without refitting; only a single enzyme-concentration or unit scale factor was allowed per rate experiment, pH series, or turnover-containing table (shared across V₁ and V₂ so the V₂/V₁ ratio remains tested, with no free scaling on K_m_, K_i_, or K_eq_), and each model–dataset pair was summarized by its typical fold prediction error (E_fold_, Eq. 14, comparing predicted y_pred,i_ and observed y_obs,i_ values across the n data points in a dataset), with overall scores computed as the dataset-equal RMS across all benchmark datasets. Because per-panel enzyme scaling removes overall rate-level offsets, this benchmark evaluates curve shapes, K_m_/K_i_ ratios, and V₂/V₁ rather than absolute turnover magnitude (for example, masking Smallbone et al.’s low absolute k_cat_ in **Figure 9**). To separate in-sample fits from genuine out-of-sample generalization, cells used directly or indirectly during fitting are outlined in **Figure 9**, and both consensus models were additionally evaluated under leave-one-paper-out cross-validation (paper left out), refitting the consensus from scratch without the target study before predicting it.

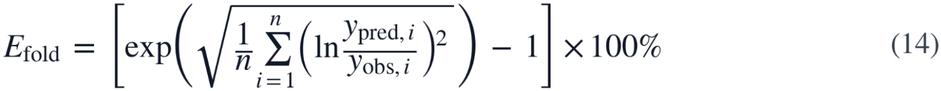

Across all benchmark datasets (weighted equally), ADH1_Sc achieved an overall RMS fold error of 23% (24% with each target paper left out), compared with 67–108% for existing models **(Figure 9)**. This 3- to 5-fold improvement comes mostly from ADH1_Sc’s wider operating range across pH, temperature, equilibria, and high ethanol. Near neutral pH and 25–30 °C (<200 mM ethanol), reversible published models perform much closer to ADH1_Sc (∼10% vs. ∼13–22%, such as 9–18% on Gould’s pH 7.3 thesis figures and 3–16% on Wratten & Cleland’s (1963) pH 7.15 curves). Outside that narrow window, fixed-condition published models break down across varying pH, temperature, and high-ethanol regimes (commonly 100–377% error on pH-spanning tables and 33–65% on Dickenson & Dickinson’s (1978) ethanol-inhibition panels). In addition, the refitted inhibition terms in ADH1_Sc outperformed ADH1_Sc_constants_only specifically where ethanol or alkaline product inhibition was tested, including on Gould’s unfitted pH 9 raw product-inhibition rates. This confirms that the refinement generalizes beyond the digitized panels.

## 3. Discussion

### 3.1 Key open questions and discriminating experiments

This analysis identified several discrepancies, errors, and unresolved conflicts across the yeast ADH1 literature (cataloged in **Supplementary Table S7**, D01–D31). In some cases, these discrepancies could be resolved or bounded by cross-referencing with other sources. However, a few substantive experimental gaps affecting kinetic model accuracy remain unresolved (**Table 8**). Three major gaps stand out: (1) missing D₂O solvent isotope data for natural substrates (**Supplementary Figure S14**), (2) unresolved high-ethanol kinetics above 200 mM–1.9 M (Sections 2.2.1 and 2.5; **Table 7**), and (3) unmeasured working-enzyme inactivation rates at 25–37 °C despite rapid dilution loss at nanomolar concentrations (**Supplementary Figure S15**). Although D₂O effects are not needed to simulate aqueous fermentation directly, characterizing them allows operando ¹H NMR datasets (collected in D₂O to suppress the water peak while tracking all species simultaneously) to be combined with H₂O kinetic data in a single model, instead of building separate models for H₂O and D₂O.

**Table 8.** Key open questions in yeast ADH1 kinetics and discriminating experiments designed to resolve them.

| **Importance** | **Unresolved Conflict / Gap** | **Proposed Discriminating Experiment** | **Quantitative Deliverable** |
|---|---|---|---|
| Allowing the ability to incorporate operando<sup>1</sup>H NMR datasets (in D<sub>2</sub>O) alongside non-D<sub>2</sub>O data during kinetic model fitting | Solvent isotope effects (D<sub>2</sub>O) missing for natural substrates [**Table S7**: D17]: zero measurements for acetaldehyde reduction; only one pH (7.0) for ethanol oxidation [35]; aromatic D<sub>2</sub>O effects [27] may reflect ~3% ADH2. | Measure V and V/K in both directions with recombinant SceADH1 across 0–100% D<sub>2</sub>O (4–5 mole fractions) at pH/pD 6.5, 7.3, and 8.5, including a matched viscosity control (glycerol/sucrose) and NMR check of residual H<sub>2</sub>O. | A D<sub>2</sub>O-fraction scaling term for ADH1_Sc that predicts reaction velocity accurately at any D<sub>2</sub>O:H<sub>2</sub>O ratio (including operando<sup>1</sup>H NMR assays). |
|  | Primary [4A-<sup>2</sup>H]NADH isotope effect on V<sub>2</sub> disagrees [**Table S7**: D16]: 0.6–0.8 [45], ~1.0 [18], vs. 1.7–2.6 [25]. | Measure acetaldehyde reduction with NADH vs. [4A-<sup>2</sup>H]NADH across pH 6.0–9.0 using one purified recombinant SceADH1 batch and enzymatically standardized acetaldehyde. | Definitive separation of intrinsic hydride-transfer vs. solvent/D<sub>2</sub>O effects on V<sub>2</sub> for joint fitting of operando<sup>1</sup>H NMR and aqueous datasets. |
| Accurate k<sub>cat</sub> calculation | Active-site stoichiometry and Δε<sub>293</sub> unsettled [**Table S7**: D06]: 2 sites/tetramer [17] vs. 50–90% titrating subunits [3]; published Δε<sub>293</sub> spans 9, 10.9, and 12 mM<sup>−1</sup> cm<sup>−1</sup> (±15% shift on all k<sub>cat</sub>; reflecting variable inactive-protein composition, cuvette matching, and baseline corrections; ~10 mM<sup>−1</sup> cm<sup>−1</sup> is a practical interim value; B. V. Plapp, personal communication). | Titrate a single homogeneous recombinant SceADH1 batch by three orthogonal methods in parallel: NAD<sup>+</sup> + pyrazole (with calibrated ε), NADH + acetamide fluorescence, and native ESI-MS ligand stoichiometry to directly count bound coenzyme molecules per tetramer. | Unified absolute k<sub>cat</sub> value and calibrated Δε<sub>293</sub> for community standardization. |
|  | Working-enzyme inactivation at 25–37 °C unmeasured [**Table S7**: D09]: dilution loss at 2 nM is rapid (57% lost in 6 min without stabilizer [73]); 50–55 °C half-lives vary >10-fold; NAD<sup>+</sup> protects [82]. | Perform Selwyn's test (varying enzyme concentration and comparing progress curves; [83]) and pre-incubation decay curves at 25, 30, and 37 °C (pH 7.0–8.5) at realistic assay enzyme concentrations (0.5–10 nM) with and without NAD<sup>+</sup>/NADH, BSA, and 0.2 mM DTT. | First-order inactivation rate law kd(T, pH, [coenzyme]) to separate true k<sub>cat</sub> from inactivation in progress-curve and cascade models. |
| Accurate measurement of K<sub>m</sub> and K<sub>i</sub> parameters | Acetaldehyde concentration standardization [Table S7: D12]: volatile stock losses and polymerization bias apparent K<sub>p</sub> and K<sub>ip</sub> across laboratories when acetaldehyde concentrations are not independently verified. | Measure acetaldehyde reduction and product inhibition using verified acetaldehyde concentrations (daily redistillation, enzymatic endpoint titration with ADH + excess NADH, or<sup>1</sup>H-NMR). | Accurate, independently verified K<sub>p</sub> and K<sub>ip</sub> values free of stock-concentration bias. |
|  | Acetaldehyde hydration equilibrium and kinetics [Table S7: D12]: ~58% of aqueous acetaldehyde is hydrated at 25 °C [21], and dehydration relaxation occurs on the ~1–5 min timescale, leaving unclear whether free vs. total acetaldehyde should be modeled explicitly in fast or variable-temperature assays. | Pair<sup>1</sup>H-NMR measurements of acetaldehyde hydration equilibrium and dehydration relaxation rates across 15–40 °C and pH 6–9 with fast vs. slow ADH1 progress-curve assays. | Quantitative criteria determining when acetaldehyde hydration must be modeled explicitly versus when it equilibrates fast enough to fold into apparent K<sub>p</sub> and E(K<sub>p</sub>). |
|  | Temperature dependence rests on one baker's-yeast study [**Table S7**: D15] [18]: K<sub>ia</sub> rises 15-fold from 15 to 43 °C kinetically vs. only 2-fold by direct fluorescence binding [75]; pH × T independence untested. | Measure recombinant SceADH1 in both directions at 15, 25, 30, 37, and 42 °C at pH 6.5 and pH 8.0, paired with direct coenzyme K<sub>d</sub> measurements across temperature (ITC or fluorescence). | Validated functions adjusting kinetic parameters across temperature and pH (and resolution of the K<sub>ia</sub> temperature-slope conflict). |
| Using ADH1 in multi-enzyme cascades and coupled assays (Good's buffers / Tris) | Good's-buffer and Tris effects unquantified [**Table S7**: D12, D13]: several sources advise against Good's buffers or Tris (acetaldehyde adducts at alkaline pH [21] and was reported to act as a weak substrate [2], although apparent Tris and Good's-buffer background activity often reflects trace alcohol contamination in buffer stocks (B. V. Plapp, personal communication). | Compare wild-type oxidation and reduction kinetics in phosphate, PIPES/MOPS, TAPS, and Tris at matched pH (7.3 and 8.5) and ionic strength (I = 0.1 M), including enzyme + NAD<sup>+</sup> (no-ethanol) blank controls to detect trace alcohol contamination. | Determine the magnitude of buffer effects, how to control for them, and whether and where corrective buffer terms are needed in ADH1_Sc. |
| Predicting transient kinetics and high-enzyme-concentration regimes outside steady state | Elementary-step kinetic model incomplete [Section 2.4.4]: microscopic rate constants around the central catalytic complex (k<sub>3</sub>–k<sub>6</sub>) are only partially constrained by steady-state rates, limiting predictions when [E] approaches substrate or coenzyme concentrations or during rapid transients. Moreover, yeast ADH1 is ~100-fold more active than horse liver ADH (rate constants ≥ 1,000 s<sup>−1</sup>), making direct stopped-flow resolution technically challenging (B. V. Plapp, personal communication). | Combine stopped-flow transient progress curves (across substrate and coenzyme concentrations, pH 6–9) with archived full progress curves and steady-state data sets on one recombinant SceADH1 batch, fitted globally to the elementary-step scheme (k<sub>1</sub>–k<sub>18</sub>; **Figure 2A**). | Identifiable microscopic rate constants (k<sub>1</sub>–k<sub>18</sub>) and a validated elementary-step ODE model for non-steady-state, transient, and high-[E] simulations. |
| Simulating industrial, beer, and wine fermentations (>0.2–1.9 M ethanol) mechanistically | Unresolved high-ethanol behavior (>200 mM–1.9 M): the standard mechanistic extensions (minor ethanol-first binding plus an abortive E·NADH·ethanol complex) do not simultaneously fit partial inhibition of acetaldehyde reduction and weak inhibition of ethanol oxidation, and published reports of high-ethanol activation vs. inhibition conflict. | Collect bidirectional initial-velocity and product-inhibition data sets from 0 to 1.5 M ethanol on a single recombinant SceADH1 batch, paired with matched non-substrate cosolvent/dielectric controls (3–11% v/v glycerol, DMSO, or tert-butanol) to separate specific binding/randomness (EB, EQB) from bulk solvent effects on domain opening (k<sub>16</sub>/k<sub>2</sub>). | Mechanistic separation of specific ethanol binding/randomness versus bulk cosolvent effects, enabling a physics-based replacement for the empirical K<sub>ib2</sub> and K<sub>eb</sub> parameters in ADH1_Sc. |

### 3.2 Best practices for ADH assays and kinetic data fitting

#### 3.2.1 Experimental best practices for yeast ADH1 assays

Synthesizing the most-conserved methodological elements of the Tier A studies alongside STRENDA reporting guidelines [84] and recent measurement-science recommendations for reproducible analytical biochemistry [85] yields a practical, reproducible assay protocol aligned with STRENDA reporting requirements (full buffer inventory in **Supplementary Table S16**):

1. **Enzyme provenance and active-site titration:** Use genetically defined recombinant *S. cerevisiae* ADH1 whenever possible; if commercial enzyme (e.g., Sigma A3263) is used, explicitly report lot/supplier and recognize that it is *S. carlsbergensis ADH1 containing ∼3% ADH2 [46]. This ∼3% ADH2 impurity has little effect on ethanol and acetaldehyde kinetics (****Table 1****), but can dominate assays with aromatic or long-chain alcohols such as benzyl alcohol.* Always quantify working active sites by NAD⁺ + 10 mM pyrazole difference titration at 292–293 nm (using ∼20 µM enzyme with A₂₈₀/A₂₆₀ ≈ 1.8 free of bound coenzyme, matched cuvette controls, and reporting the chosen Δε₂₉₃, which varies across 9, 10.9, and 12 mM⁻¹ cm⁻¹ in the literature [3,33,35]; a practical working value of 10 mM⁻¹ cm⁻¹ has been proposed until orthogonally calibrated, B. V. Plapp, personal communication; see **Supplementary Table S7**, D06 for details).
2. **Enzyme stabilization and degradation controls:** Dilute enzyme on ice into pH 8 phosphate buffer with 0.25–0.5 mM EDTA and 1 mg mL⁻¹ BSA (preventing glass wall adsorption; diluted enzyme kept on ice at 10 µL per 1 mL cuvette remains stable for several hours; B. V. Plapp, personal communication). EDTA is essential to scavenge trace heavy-metal contaminants that rapidly inactivate yeast ADH1 by targeting its exposed active-site and structural cysteine thiolates (for example, low-micromolar Cu²⁺ inhibits yeast ADH1 with IC₅₀ = 6.2 ± 2.5 µM at 17 nM enzyme [86], and trace Ag⁺ or mercurials rapidly inactivate the enzyme via mercaptide formation). Reducing agents are optional for routine assays at 25– 30 °C: Plapp’s laboratory omits 2-mercaptoethanol and DTT in cold EDTA/BSA dilutions as unnecessary, whereas low thiol levels (1 mM 2-mercaptoethanol or 0.2–1 mM DTT) are commonly used at 25–30 °C without rapid activity loss (e.g., 0.2 mM DTT in [79]). Avoid >1 mM DTT (especially 10 mM at ≥37 °C): it reduces the inter-subunit Cys278–Cys278 disulfide bond (Cys277 in mature numbering), drops t₅₀ from 58 °C to 38 °C in MOPS, and dissociates the tetramer within 30 min at 37 °C [3,87,88]. Run a standard reference assay before and after each round of experiments (preparing fresh enzyme dilutions if activity drifts by >5– 10%), randomize substrate order [73], and apply Selwyn’s test (plotting product vs. [E] × t at two enzyme concentrations) on long progress curves [83].
3. **Buffer selection:** To compare directly against the consensus model, use 83 mM K-phosphate + 40 mM KCl + 0.25 mM EDTA (pH 7.3) [36] (preferred by the Iowa group as a more physiological buffer, though specific anion effects from Cl⁻, SO₄²⁻, or pyrophosphate, known in horse liver ADH, have not been systematically tested in yeast ADH1; B. V. Plapp, personal communication) or 10 mM Na-pyrophosphate + Na-phosphate at constant I = 0.1 M for pH series (pH 5.5–9.2), verifying final pH at the assay temperature. Use caution with Tris and high (>10 mM) glycine in assays involving acetaldehyde at alkaline pH: complete loss of acetaldehyde carbonyl absorbance was reported in excess Tris at pH 10 [21], and Tris itself is slowly oxidized by yeast ADH [2] (though apparent slow Tris turnover may reflect trace alcohol contamination in buffer stocks rather than Tris itself acting as a true substrate; B. V. Plapp, personal communication). Because Tris is largely protonated at pH 7.0–7.5 and no study has quantified acetaldehyde-reduction distortion in Tris near neutral pH (**Table 8**), Tris can still be a practical compromise buffer in multi-enzyme cascades (and is widely used as an ADH storage/dilution buffer) as long as free-acetaldehyde and enzyme + NAD⁺ blank controls are included. Commercial Good’s buffers (such as HEPES, ACES, PIPES, MOPS, and MES) and premixed Tris buffers can contain trace ethanol left over from industrial recrystallization. Gas chromatography of 50 mM commercial Sigma buffers measured 0.0002–0.004% (v/v) residual ethanol (0.04–0.72 mM, highest in HEPES at 0.72 mM), which can be removed by lyophilizing the solubilized buffer [89]. Always run an enzyme + NAD⁺ (no-ethanol) blank when using organic buffers to check for background alcohol. Avoid borate buffers, which react with nicotinamide coenzymes, and note that high acetaldehyde can react with active-site lysine residues and alter coenzyme binding (B. V. Plapp, personal communication). MES has also been reported to interfere with acetaldehyde assays ([90]; **Supplementary Table S16**).
4. **Substrate (acetaldehyde) and coenzyme handling and degradation:** Because acetaldehyde boils at 20.2 °C and degrades during storage, three preparation options are viable depending on workflow: (i) daily bulb-to-bulb redistillation on ice with chilled volumetric dilution (recommended by B. V. Plapp, personal communication); (ii) small fresh sealed aliquots standardized by enzymatic endpoint titration with excess ADH and NADH (often easier for plate readers, though the titration adds its own assay error); and (iii) ¹H-NMR free/hydrate measurements for specialized mechanistic work. Avoid simply trusting gravimetric dilutions [15,24]. Explicitly state whether K_p_ refers to total or free acetaldehyde. Quantify coenzyme stocks spectrophotometrically using established extinction coefficients as source of truth (NADH ε₃₄₀ = 6.22 mM⁻¹ cm⁻¹, where apparent deviations reflect cofactor impurity or pathlength rather than true extinction changes; NAD⁺ ε₂₆₀ = 17.6 mM⁻¹ cm⁻¹ [75]), prepare fresh daily coenzyme stocks (LiNAD, Na₂NADH). Non-enzymatic NADH breakdown becomes significant in acidic solutions (pH < 7.0), at 30–37 °C, and in phosphate buffers, while NAD⁺ degrades above pH 8–9. For pH-profile series, two stock strategies work well: (a) dissolving both LiNAD and Na₂NADH in pure water on ice and mixing 1:1 with 2× buffered substrate just before starting the assay (recommended by B. V. Plapp, personal communication, so one neutral stock covers all pH values with minimal pre-assay pH exposure), or (b) dissolving NAD⁺ in water and preparing NADH in a light buffer (5–10 mM, pH 7–7.5 since unbuffered water can have a slightly acidic pH from dissolved CO₂). Clean cuvettes with water and acetone, verify temperature inside the water-cooled cuvette holder, and remember that non-enzymatic NADH breakdown can drift over time, so subtract matched enzyme-free blank drift during longer progress curves.
5. **Experimental design, optics, and thermodynamic self-check:** Collect 5 × 5 substrate concentration data sets spanning ∼0.3–3× K_m_ (∼9-fold range) in duplicate (near pH 7: 20– 200 mM ethanol, 0.2–2 mM NAD⁺; 1–10 mM acetaldehyde, 20–190 µM NADH) [41,45] (preliminary experimentation may be needed to dial in optimal substrate concentration ranges). Adjust enzyme concentration (typically 0.3–2 nM sites) to capture the first ∼10% of the reaction (e.g., ΔA₃₄₀ ≈ 0.1 over 1–2 min, or faster on instruments with sub-second read intervals). Two distinct experimental artifacts require separate controls. First, incomplete mixing introduces random noise into initial-rate estimates (and increases global-fit error, though random noise is partially tolerated); initiate rapidly with a disposable cuvette stirrer (curved plastic “plumper” spoon) or pipette mixing (5–10 aspirate/dispense cycles at >20% of assay volume), verifying smooth traces without oscillations. Second, optical nonlinearity at high absorbance (>0.2 mM NADH at 340 nm) introduces systematic bias that can skew kinetic fits; prevent it by using shorter-pathlength cuvettes (0.5 cm, 0.1 cm) [36], or monitoring an off-peak wavelength (e.g., 360–370 nm) after experimentally calibrating NADH extinction at that wavelength. Keep ethanol-oxidation windows brief (<30 s): at 20 mM ethanol and 0.2 mM NAD⁺ (pH 7.3), equilibrium is reached at only ∼30 µM NADH and NADH inhibits from ∼25 µM, which is why early investigators used fluorescence [13,16], although careful A₃₄₀ initial-rate recording reproduces fluorescence constants accurately [36]. Estimate initial rates from curved fits (such as parabolic or first-order exponential fits evaluated from the derivative at t = 0) or by fitting full progress curves, rather than simple linear fits that underestimate initial velocity as product accumulates. Running a standard reference assay at the start, middle, and end of a 5 × 5 assay block, and repeating the block, confirms both enzyme stability and constant substrate levels (B. V. Plapp, personal communication). Measure K_ia_ and K_iq_ with dedicated competitive product-inhibition data sets (NAD⁺ vs. varied NADH for K_ia_; NADH vs. varied NAD⁺ for K_iq_) and fit all bidirectional and inhibition data globally to ADH1_Sc (initial velocities alone poorly constrain K_iq_ [40]), test ethanol inhibition at least up to 1 M (and possibly higher) to capture partial inhibition [22], and always verify the Haldane K_eq_ across both directions on one preparation (target: within 2-fold of 14 pM at 30 °C).

#### 3.2.2 Global kinetic fitting and primary-data reporting

##### Prefer global, multi-experiment fitting

Fitting a kinetic model (e.g. Ordered Bi-Bi mechanism) to isolated progress curves or single-direction datasets often leaves parameters strongly coupled (for example, substrate depletion, reverse reaction, and product inhibition can mimic one another). Fitting multiple substrate and product conditions together (either across initial-velocity data sets or by numerically integrating full progress curves in both directions) gives much tighter parameter estimates. Reliability improves further when thermodynamic K′_eq_ is held fixed and parameter uncertainty and competing model variants are evaluated quantitatively (e.g., via confidence intervals and model-comparison tests; see **Supplementary Text S8**) in dedicated fitting tools such as KINSIM/FITSIM [91,92], DynaFit [93], KinTek Global Kinetic Explorer [94], COPASI, or EnzymeML/ODE workflows [95]. When fitting full progress curves for yeast ADH1, verify enzyme stability with Selwyn’s test (comparing progress curves across enzyme concentrations; [83]), verify stable acetaldehyde concentrations with start- and end-of-block reference checks, subtract enzyme-free NADH drift, and keep in mind (as a theoretical caution on very fast reactions) that acetaldehyde dehydration has a finite relaxation time (∼1 min at 0 °C in phosphate buffer [15], faster at 25–30 °C with buffer catalysis, though its practical impact on routine assays has not been systematically tested).

##### Publish primary experimental data alongside fitted constants

Historically, biochemistry journals did not allow authors to publish raw progress curves, and often disallowed raw initial-velocity tables alongside figures. Furthermore, analog strip-chart recorders made digital archiving impractical (B. V. Plapp, personal communication). Modern publishing has moved in the opposite direction, with community standards such as STRENDA DB and EnzymeML [95] explicitly designed for structured reporting alongside open repositories such as Zenodo or Dryad (which assign permanent DOIs to raw CSV/EnzymeML time-course files and scripts). Following STRENDA guidelines, kinetic studies should report enzyme identity (UniProt accession, EC number, modifications, purity), a balanced reaction equation, temperature, pH, buffer/salt concentrations, explicit rate equations, replicate counts, fitting software, and complete progress-curve or stopped-flow traces (with enzyme-free blanks and Selwyn controls), or at minimum the full table of measured initial velocities with substrate, product, coenzyme, and active-site concentrations. Although EnzymeML v2 supports storing raw signals (such as data_type = ABSORBANCE, FLUORESCENCE, or PEAK_AREA), its core schema does not yet encode the first step of converting raw signals to concentrations (such as Beer–Lambert pathlength and extinction, nonlinear plate-reader meniscus corrections, or NMR peak-area calibration). Because those conversions depend on the instrument and technique, authors should archive raw absorbance alongside explicit conversion formulas and calibration parameters. As illustrated by the archived raw initial rates and digitized rate curves extracted across the literature in this study (Sections 2.4.4 and 2.5; e.g., [35]), publishing only fitted steady-state parameters irreversibly discards parameter covariance and prevents subsequent investigators from fitting elementary-step models, or testing alternative kinetic mechanisms.

#### 3.2.3 Expected data reproducibility and benchmarking new measurements

A common practical question, especially for students and researchers measuring yeast ADH1 kinetics for the first time, is how closely new rates and constants should match published values before suspecting an artifact. Because this study audited raw velocities and fitted across different studies from different groups, it provides empirical benchmarks for both normal inter-laboratory variation and diagnostic warning signs:

##### Within-laboratory initial-rate repeatability (∼8–15%)

Under tightly controlled conditions on a single enzyme preparation (such as Gould’s pH 7.3 experiments; Section 2.4.4), initial-velocity data sets typically fit the Ordered Bi-Bi rate law with 8–13% RMS residual, and replicate parameter determinations within the same laboratory generally agree within 10–25%.

##### Normal between-laboratory agreement on kinetic constants (1.3–2.0-fold)

Across the Tier A– B literature benchmark at pH 7.3 and 30 °C (**Table 5** and parameter_ranges.csv), the empirical 95% between-paper range is 1.3–1.5-fold for active-site-normalized turnover numbers and 1.5– 2.0-fold for Michaelis and inhibition constants. At the curve level across independent laboratories, the ADH1_Sc consensus model predicts raw rates with ∼23–24% RMS error after normalizing enzyme-concentration scale (**Figure 9**). Similarly, bidirectional assays on one preparation should satisfy the Haldane relation within ∼1.5–2-fold of the thermodynamic K_eq_ (10.3 pM at 25 °C, 14.1 pM at 30 °C, and 21.5 pM at 37 °C). This ∼2-fold inter-study spread accords directly with single-laboratory bench experience: even within the same lab, independent workers and runs routinely differ by up to 2-fold. For example, K_ia_ or K_iq_ estimated from initial-velocity data sets alone can differ ∼2-fold from direct NAD⁺/NADH competitive product inhibition, even when single-experiment fits report ∼10% standard error (B. V. Plapp, personal communication). Because within-paper standard errors (typically 10–15%) greatly understate true inter-laboratory uncertainty (30–100%, or 1.3–2.0-fold in **Table 5**), modelers should propagate the 95% inter-study ranges in **Table 5** instead of single-experiment fit errors.

##### When new measurements are in normal agreement

Results can generally be considered consistent with the literature if fitted K_m_ and K_i_ constants fall within ∼2-fold of the ADH1_Sc consensus values at the matched pH and temperature, active-site-titrated V₁ and V₂ fall within ∼1.5-fold (or up to ∼2-fold lower when normalized only by total protein mass such as A₂₈₀ or Bradford), initial-rate curves match ADH1_Sc within ∼20–25% RMS after scaling [E], and the kinetic Haldane ratio agrees with thermodynamic K_eq_ within 2-fold.

##### Diagnostic warning signs (>2–3-fold deviations)

Larger discrepancies usually indicate a specific, fixable assay issue rather than novel enzymology:

##### 1. V₁ or V₂ >2–3-fold low (or drifting downward across a run)

Check for unmeasured inactive enzyme (perform pyrazole active-site titration), adsorption of enzyme to cuvette or microplate walls (include 1 mg mL⁻¹ BSA and run Selwyn’s test), or tetramer dissociation from >1 mM DTT (e.g., 10 mM at ≥37 °C).

##### 2. K_p_ >2–3-fold high (or increasing over the day)

Check acetaldehyde evaporation (b.p. 20.2 °C), stale or unredistilled stocks (verify via daily redistillation or enzymatic titration), or Schiff-base adduct formation with alkaline amine buffers.

##### 3. Haldane K_eq_ off by >3-fold

Most commonly reflects a stock-concentration error (especially acetaldehyde or NADH), optical nonlinearity at high NADH, approach to equilibrium or NADH product inhibition during slow ethanol-oxidation reads (>30 s), or mismatched pH/temperature between oxidation and reduction assays.

##### 4. Poorly constrained or >3-fold shifted K_iq_

Initial velocities alone weakly constrain K_iq_; confirm with dedicated NADH product-inhibition data sets.

## 4. Materials and Methods

### 4.1 Literature selection and data extraction

#### 4.1.1 Systematic discovery and screening

To avoid selection bias and database-transcription errors, biochemical databases were treated as indices rather than primary parameter sources. An initial bibliography of candidate publications (ADH_merged_references.csv) was assembled from three complementary streams: (i) UniProtKB/Swiss-Prot curated references for P00330, (ii) BRENDA entries for EC 1.1.1.1 filtered to *Saccharomyces cerevisiae*, and (iii) backward and forward citation searching from foundational mechanistic and thermodynamic papers. Candidate references were triaged by title and abstract to exclude non-yeast ADHs (particularly horse liver ADH and *Zymomonas mobilis* ADH-I/II, which are frequently conflated with yeast ADH), purely physiological or transcriptional studies, and ADH2/ADH3-only reports.

From this screening, kinetic parameters and other experimental details from 57 primary and secondary sources spanning 1954 to 2024 were collected and subsequently consolidated into ADH_all_values.csv. Six additional sources, namely Burton (1974) for reaction enthalpy [54] and five dedicated thermal/dilution stability papers [82,88,96–98], were added to close thermodynamic and stability gaps (all reviewed studies, assay conditions, and quality tiers are consolidated with consistent ref_id primary keys in data/summary/assay_conditions.csv; overview in **Supplementary Table S6**), alongside thermal and dilution stability studies compiled in enzyme_stability.csv.

#### 4.1.2 Primary-source extraction rules and error traps

Kinetic constants entered into the master table (ADH_all_values.csv) adhered to six curation rules designed to prevent propagation of literature errors:

##### 1. Primary-source verification only

Review articles (e.g., [2]) and database summaries were used exclusively to trace primary citations. Whenever a paper stated assay methods “as described previously,” the reference chain was traced back to the originating Methods paragraph.

##### 2. Page-image confirmation

Automated PDF text layers routinely corrupt Greek symbols (µ read as m or M), superscripts (⁻¹), and subscripts (K₁ vs. K_i_). Automated LLM-assisted extractions were checked against rendered PDF page images and deterministic algebraic/ Haldane scripts, with explicit raw-to-converted provenance (source file, original printed values/ units, and conversion formula) recorded per row in data/summary/constants.csv (resolving minor rounding differences such as Dickenson & Dickinson’s printed φ₂/φ₀ = 18.5 mM vs. recomputed 33.5 µM·s / 0.0018 s = 18.61 mM). For figure digitization, I manually reviewed calibrated QA overlays (data/sources/*/overlays/, overlaying digitized points, refitted kinetic curves, and extracted-vs.-printed parameter tables onto the source figures): digitized coordinates agreed with printed markers to ∼1% of nominal values (with occasional merging of near-coincident replicate symbols), whereas refitting kinetic parameters from those same points differed from printed summary constants by ∼1–15% on well-constrained panels (and up to ∼30% on origin-sensitive intercepts or single-run vs. multi-run averages; in some cases, such as Gould’s 1988 thesis Fig. 17C K_ia_, the refitted curve tracks the data more closely than the published curve). This contrast suggests that differences in curve-fitting methodology may contribute more parameter scatter than point digitization itself.

##### 3. Explicit recording missing details

Missing experimental details (temperature, buffer ionic strength, extinction coefficient, substrate ranges, and acetaldehyde preparation) were coded as n.s. (not stated) rather than inferred.

##### 4. Strict separation of organism, isozyme, wild type vs. mutant, and direction

Most post-1987 studies focused on site-directed mutants and reprinted wild-type parameters from earlier papers; all reprinted numbers were flagged secondary = yes so they were never double-counted. Because ethanol oxidation and acetaldehyde reduction parameters are direction-specific, constants were tagged with reaction direction.

##### 5. Independent algebraic and Haldane recomputation

Tabulated composite parameters (such as V/K_m_, k₁ = V₁/K_a_, and Haldane K_eq_) were independently recomputed from each paper’s own printed constants, uncovering printing and citation errors cataloged in **Supplementary Table S7** (D23–D31).

##### 6. Audit of acetaldehyde handling and assay blind spots

Because of questions about accuracy of acetaldehyde concentrations (described above), the acetaldehyde preparation and standardization protocol was recorded for all papers. Surprisingly, there was little agreement across studies. Many early papers redistilled it and assumed nominal concentration. Several high quality papers did not state handling at all [33,36,46]. Only a few checked the acetaldehyde concentration enzymatically [15,24,81]. No paper corrected K_m_(acetaldehyde) for hydration. All published and consensus K_p_ values represent total acetaldehyde (free plus hydrated).

### 4.2 Computational modeling, statistical fitting, and validation

All thermodynamic audits, hierarchical log-scale pH/temperature regressions, buffer and stability syntheses, primary-rate extraction and affine figure-digitization workflows, elementary-step versus steady-state comparisons, global inhibition refits, and multi-model benchmarking pipelines are implemented as reproducible Python scripts in the public repository (enzymes/ADH1_Sc/analysis/01_thermodynamics/ through 07_model_matrix/, reproducible end-to-end via run_all.py) and documented step by step in **Supplementary Text S8**. For the nested global inhibition refits (Section 2.5.1, **Table 7**), thermodynamic K_eq_ was held fixed at 10.3 pM (25 °C, ΔH° = 47 kJ mol⁻¹) with one free enzyme-concentration scale per figure panel or pH series so each comparison tested kinetic shape across substrates, products, and pH. Variants M1–M4 held the Stage 1 consensus core fixed while testing K_ib_/K_ib2_/K_ip_ (M1), a log₁₀ pH slope on K_ib_ (M2), uncompetitive ethanol binding to E·NADH (M3, K_si_ ≈ 35 M), and a high-ethanol term K_eb_ multiplying the free-enzyme terms K_ia_·K_b_, K_a_·B, and r·K_q_·P by (1 + [ethanol]/K_eb_) without altering equilibrium (M4); M4_KA tested the full **Figure 2A** King–Altman rate law (Eqs. 6–9), and M5 released all core spline and Arrhenius parameters jointly (N_eff_ = 5). Generalization was evaluated both by leave-one-paper-out cross-validation across the four digitized studies and on Gould’s unfitted raw-rate archive. All executable consensus and comparison kinetic models are consolidated in models/ADH1_Sc.ant with SBML Level 3 Version 2 exports (models/ADH1_Sc.xml and models/ADH1_Sc_constants_only.xml) verified in Tellurium via models/verify_models.py.

### 4.3 Data availability and model deposition

All curated datasets, structured factual extraction tables, digitization/calibration metadata, analysis scripts, and validated executable kinetic models are openly available under a permissive license (MIT for code; CC BY 4.0 for data and models) in the standalone multi-enzyme GitHub repository consensus-enzyme-kinetics (https://github.com/dgolson-lab/consensus-enzyme-kinetics, under enzymes/ADH1_Sc/; archived on Zenodo at https://doi.org/10.5281/zenodo.25022181 [all versions; v0.9.0: https://doi.org/10.5281/zenodo.25022182]):

#### Literature bibliography and structured extraction tables

data/screening/ (ADH_merged_references.csv; BRENDA and UniProt exports; paper_quality.csv Tier A/B/C audit), individual per-source folders under data/sources/<REF_ID>_<FIRSTAUTHOR><YEAR>/ (curated and spot-checked values.csv tables with source table/page provenance and notation-conversion notes), consolidated data/summary/ADH_all_values.csv, and the shared extraction schema (templates/EXTRACTION_TEMPLATE.md).

#### Thermodynamic, buffer, and normalization datasets

Under data/summary/: assay_conditions.csv (compiled assay conditions and quality grades for all reviewed studies), goldberg_keq.csv, equilibrator_adh_training_data.csv, constants.csv (curated steady-state constants), enzyme_stability.csv, and existing_models.csv (all keyed by consistent ref_id identifiers so tables merge cleanly for re-analysis); reproducible scripts in analysis/01_thermodynamics/, analysis/02_hierarchical_fit/ (fitlib.py, analyse.py, choose_pH_curve.py, rate_level_fit.py, plot_all_sources.py, plot_unnormalized_sources.py), and analysis/03_buffer_and_stability/ (compare_buffers.py, make_stability.py); and generated summary tables in results/ (keq_comparison.csv, all_sources.csv, parameter_ranges.csv, fit_coefficients.csv, pH_curve_choice.csv, held_out_check.csv, rate_level_fit.csv, buffer_effects.csv, direct_tests.csv).

#### Existing-model benchmark, digitized rates, and global refitting pipeline

Digitized figure CSVs (preserving both original chart coordinates/labels and standardized-unit columns with an explicit conversion_note) and affine axis-calibration JSONs (calib/*.json) in each source folder under data/sources/; benchmarking, elementary-step fitting, global inhibition refitting, and model-dataset matrix pipelines in analysis/04_existing_models/, analysis/05_elementary_vs_ss/, analysis/06_global_refit/ (adhlib.py, predict_rate_datasets.py, fit_inhibition.py, fit_joint.py), and analysis/07_model_matrix/ (with single-command reproduction via run_all.py and all summary CSVs in results/); and Gould’s curated thesis-matched raw-rate archives in data/sources/ADH375_Gould1988/ (Gould1988_rmg_raw_rates.csv and wild_type_rates_pH7.3.csv, mapped by analysis/06_global_refit/extract_gould_rmg.py).

#### Executable consensus model files

Unified, self-contained Antimony library (models/ADH1_Sc.ant, containing the consensus, published steady-state, BioModels, and elementary-step models with formal SBML units, display names, 95% inter-study confidence intervals (encoded via SBML distrib credibleInterval attributes), SBO terms, and MIRIAM annotations; default model ADH1_Sc [M4]), validated SBML Level 3 Version 2 [99] exports of the final consensus model (models/ADH1_Sc.xml) and Stage 1 constants-only core (models/ADH1_Sc_constants_only.xml), and automated Tellurium/Haldane verification (models/verify_models.py), deposited in BioModels [59] and EnzymeML [95]-compatible archival packaging.

#### Copyright and source-document scope

To respect publisher copyright and text-and-data-mining terms, full-text PDFs of copyrighted source articles and internal AI-assisted narrative reading notes are not redistributed in the supplementary materials or public repository. Only curated factual kinetic values, digitized CSV tables, axis-calibration metadata (calib/*.json), bibliographic/provenance metadata, extraction schemas, analysis scripts, and executable models are redistributed. Cropped verification overlays (data/sources/*/overlays/*.png, plotting digitized coordinates directly onto cropped source panels) are included in the public repository on a fair-use basis (and explicitly excluded from the CC BY 4.0 license, as the original figures remain copyright of their publishers): the purpose is strictly non-commercial academic research that transformatively converts previously published, human-readable plots into verified machine-readable kinetic datasets (a process requiring visual validation against the original source panels), using only the minimal cropped figure regions necessary to audit data extraction accuracy without substituting for the original publications.

The primary consensus model (ADH1_Sc.xml) is deposited in BioModels under accession MODEL2612160001 (https://www.ebi.ac.uk/biomodels/MODEL2612160001).

## Supporting information

Compiled supplement

## Acknowledgements

I am deeply grateful to Prof. Bryce V. Plapp (University of Iowa) for sharing R. M. Gould’s original 1988 PhD thesis initial-velocity archive (rmg.std), granting permission for its open public release, and providing a thorough critical review of an earlier draft of this manuscript. Prof. Plapp contributed key corrections to the catalytic mechanism and notation translations, practical suggestions on assay best practices, and valuable historical context. Funding for this work was provided by the U.S. Department of Energy, Office of Science, Office of Biological and Environmental Research, Genomic Science Program under Award Number DE-SC0022175.

## AI acknowledgement

In accordance with The FEBS Journal and Wiley policies on transparency in AI-assisted research, I disclose that large language model (LLM) coding and research assistants (Claude and Gemini via Antigravity) were used under direct human supervision during preparation of this work for the following specific tasks: (i) screening and organizing bibliographic metadata from UniProt, BRENDA, and OpenAlex; (ii) drafting private internal reading notes and preliminary parameter-extraction tables from primary PDFs (verified against source PDFs, algebraic scripts, and calibrated figure overlays as detailed in Section 4.1.2); (iii) assisting in writing Python scripts for hierarchical regression, BioModels SBML parsing, figure digitization and axis calibration, global inhibition refitting, SBML export, and figure generation; and (iv) assisting with initial drafting and editing of manuscript prose. Extracted constants, digitized points, mathematical derivations, code outputs, and statistical tests were spot-checked by a human to ensure reliability. The manuscript text, supplementary materials, all figures, references, scientific interpretations, and the final Antimony/SBML model files were thoroughly reviewed by me, and I take full responsibility for the accuracy and integrity of the published work. Internal AI-assisted reading summaries were used strictly as private working notes during literature curation and are excluded from the published manuscript, supplementary materials, and public repository; only curated factual datasets, documented extraction schemas, code, and executable kinetic models are shared.

