## Supplementary material for "A consensus kinetic model for yeast alcohol dehydrogenase ADH1": Compiled supplement


**Daniel G. Olson**[1]


---

#### Contents (Ordered by First Mention in Main Text)

Supplementary items are numbered sequentially (S1–S16) in order of first mention in the main manuscript and grouped below into Figures, Tables, and Text:


- Figure S1: Audit of equilibrator-api v0.6.0 (eQuilibrator 3.0) training data for the yeast ADH reaction (Main Section 2.1.2)
- Table S2: Parameter definitions for the full **Figure 2A** King–Altman rate law, Eqs. 6–9 (Main Section 2.2.1)
- Table S3: Complete audit of existing published yeast ADH1 kinetic models (Main Section 2.2.3)
- Table S4: Cross-validation of pH-profile curve forms (Main Section 2.2.4)
- Figure S5: Published wild-type yeast ADH1 kinetic constants vs. assay pH (Main Section 2.3.1)
- Table S6: Literature quality tiers and overview of compiled assay conditions in assay_conditions.csv (Main Section 2.3.2)
- Table S7: Catalog of literature discrepancies, errors, and unresolved conflicts, D01–D31 (Main Section 2.3.2)
- Text S8: Computational, data-extraction, algebraic, and validation workflow, S8.1–S8.8 (Main Section 2.4.1)
- Table S9: Constant-level hierarchical fit vs. rebuilt global rate-level fit (Main Section 2.4.2)
- Table S10: Fitted pH-spline and Arrhenius temperature parameters of the consensus model (Main Section 2.4.2)
- Figure S11: Unadjusted as-published steady-state kinetic constants across pH (Main Section 2.4.2)
- Figure S12: Normalized steady-state constants grouped by buffer composition and ionic strength (Main Section 2.4.3)
- Figure S13: Complete set of direct ADH1_Sc (M4) overlays on published and thesis figures (Main Section 2.5.2)
- Figure S14: Published solvent deuterium isotope effects ($D_2O$) for yeast ADH (Main Section 3.1)
- Figure S15: Summary of yeast ADH1 thermal and dilution inactivation data (Main Section 3.1)
- Table S16: Buffer inventory across audited yeast ADH1 studies (Main Section 3.2.1)

### Supplementary Figures

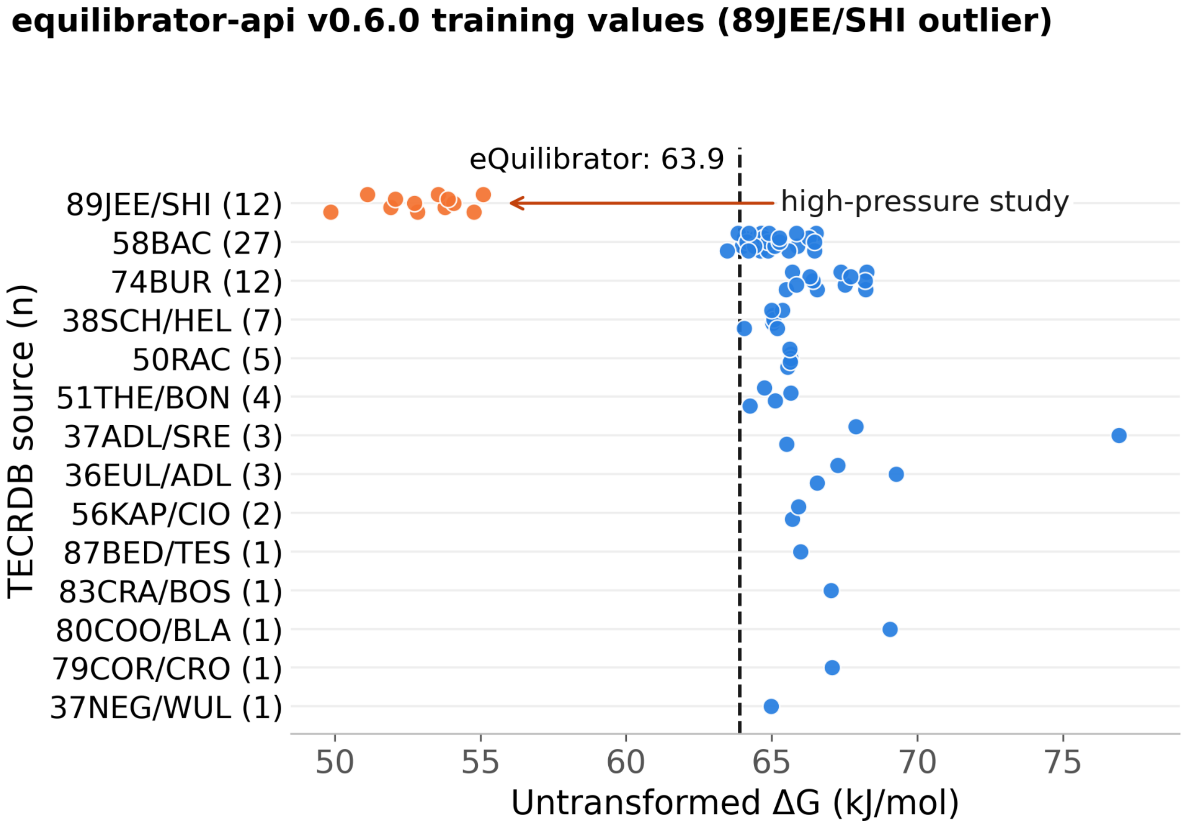


**Figure S1. Audit of equilibrator-api v0.6.0 (eQuilibrator 3.0) training data for the alcohol dehydrogenase reaction (KEGG R00754).** Points plot transformed equilibrium estimates across literature studies; red triangles mark pressurized observations in 0.1 M Tris buffer from Jee et al. (1989) (`89JEE/SHI`) [1] (measured up to 1,500 bar and graded D, "considered to be in error", by Goldberg 1999 [2]). Including this outlier cluster pulls the unweighted component-contribution average down by 1.80 kJ $mol^{-1}$, inflating the default eQuilibrator $K_{eq}$ ~2-fold above Grade-A experimental equilibria; analytically removing these points yields the 10.3 pM anchor used in ADH1_Sc. [typesetting note: 1.5-column width]

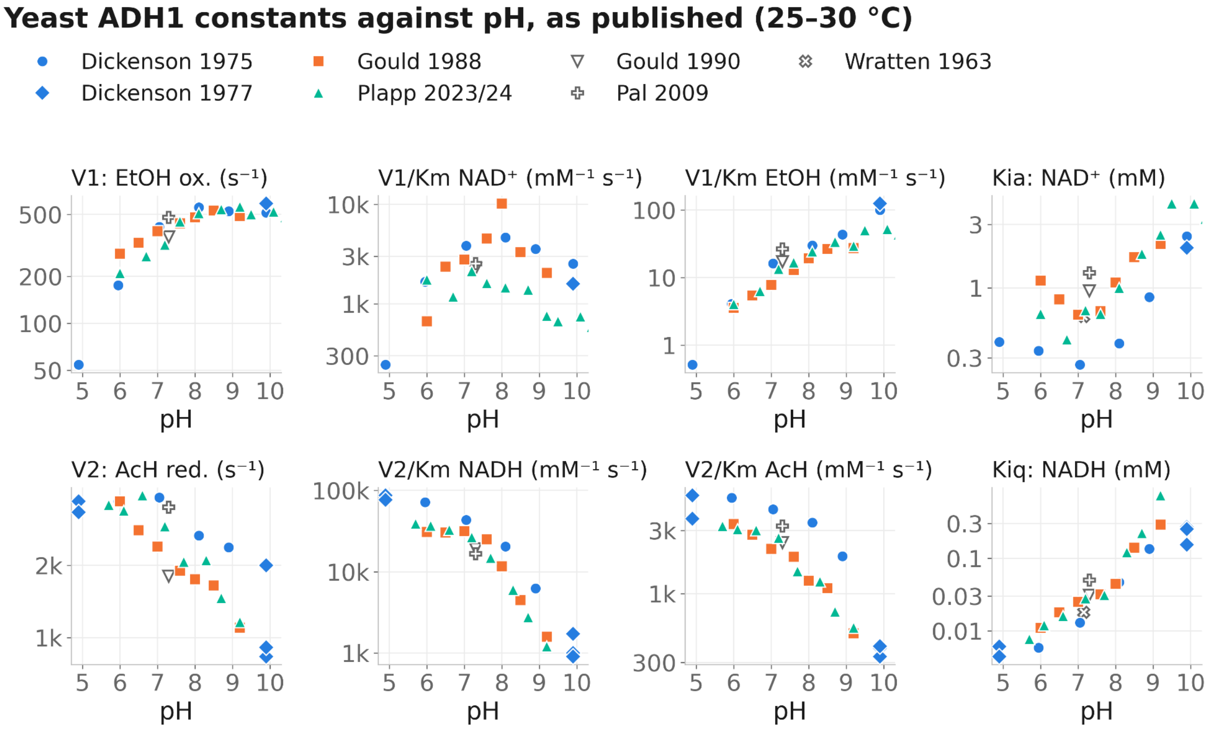



**Figure S11. Steady-state kinetic constants across pH as originally published, before temperature and active-site stoichiometry normalization.** Symbols follow **Main Figure 5**. Before normalization, Hull-laboratory turnover numbers sit systematically above Iowa titrated-site values because of the 2-vs.-4 active-site convention and lower assay temperature (25 vs. 30 °C); shifting to 30 °C and applying the fitted 1.9-fold active-site factor collapses this inter-laboratory offset (**Main Figure 5**). [typesetting note: 2-column width]

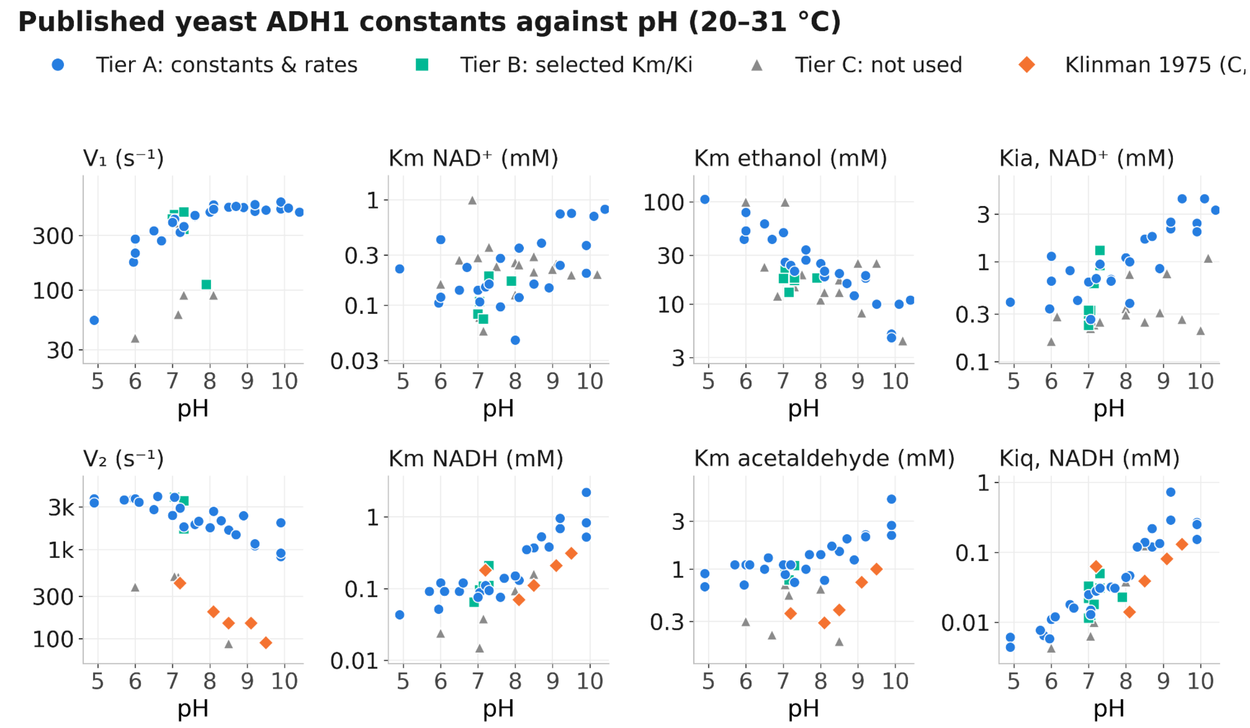



**Figure S5. Wild-type yeast ADH1 steady-state kinetic constants for ethanol and acetaldehyde plotted against assay pH as published (20–31 °C).** Symbols match **Main Figures 4 and 7**. Even before temperature or active-site normalization, organizing raw published values by pH separates true acid–base trends (rising $V_1$ and falling $K_b$ at alkaline pH) from preparation- and convention-driven offsets, motivating the joint hierarchical fit in Main Section 2.4. [typesetting note: 2-column width]

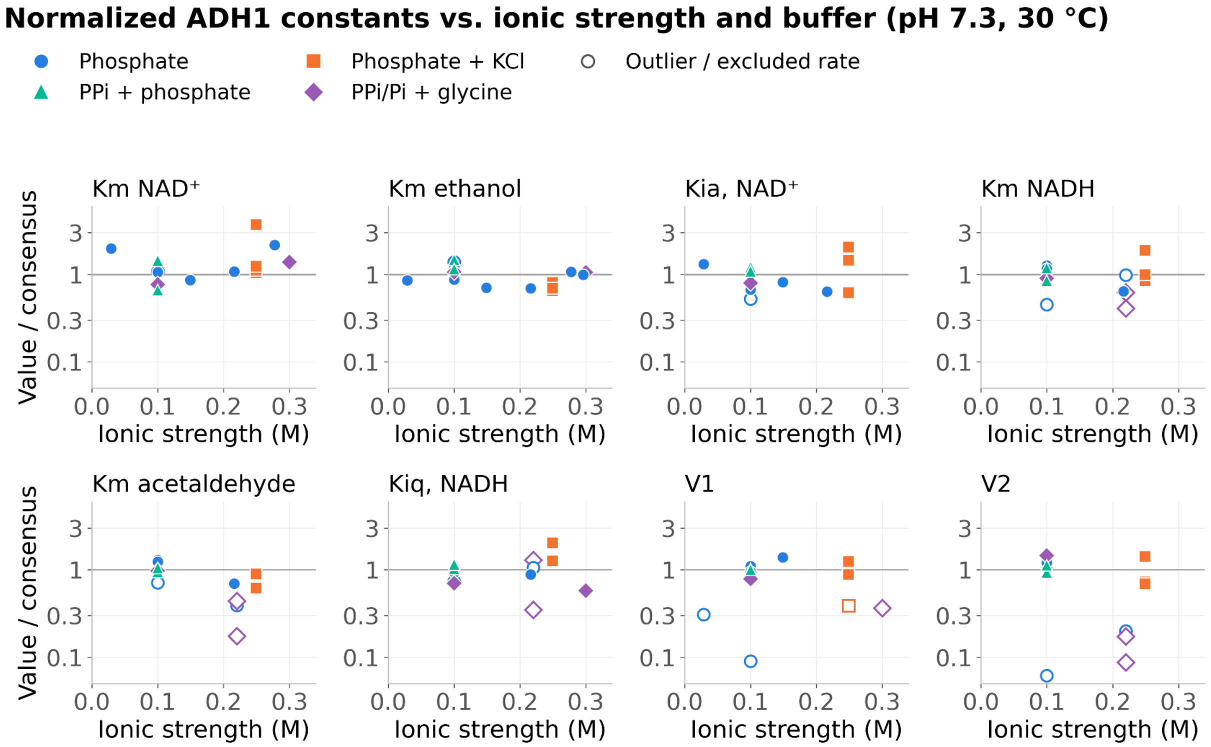



**Figure S12.** Normalized steady-state constants of yeast ADH1 grouped by buffer composition and ionic strength. Each study was shifted to pH 7.3 and 30 °C via the consensus model and divided by the consensus value (1.0 = consensus); only four buffer systems appear because no surveyed wild-type ethanol/acetaldehyde study reports constants in Tris or Good's buffers across pH 6.0–9.2 (full buffer inventory in **Supplementary Table S16**). Across available studies, no consistent buffer effect exceeds ~1.5-fold (phosphate + KCl gives slightly lower $K_b$ ~0.7× and higher $K_{ia}$ ~1.5×, confounded with laboratory), supporting the omission of an explicit buffer term in ADH1_Sc until controlled factorial data exist. [typesetting note: 2-column width]

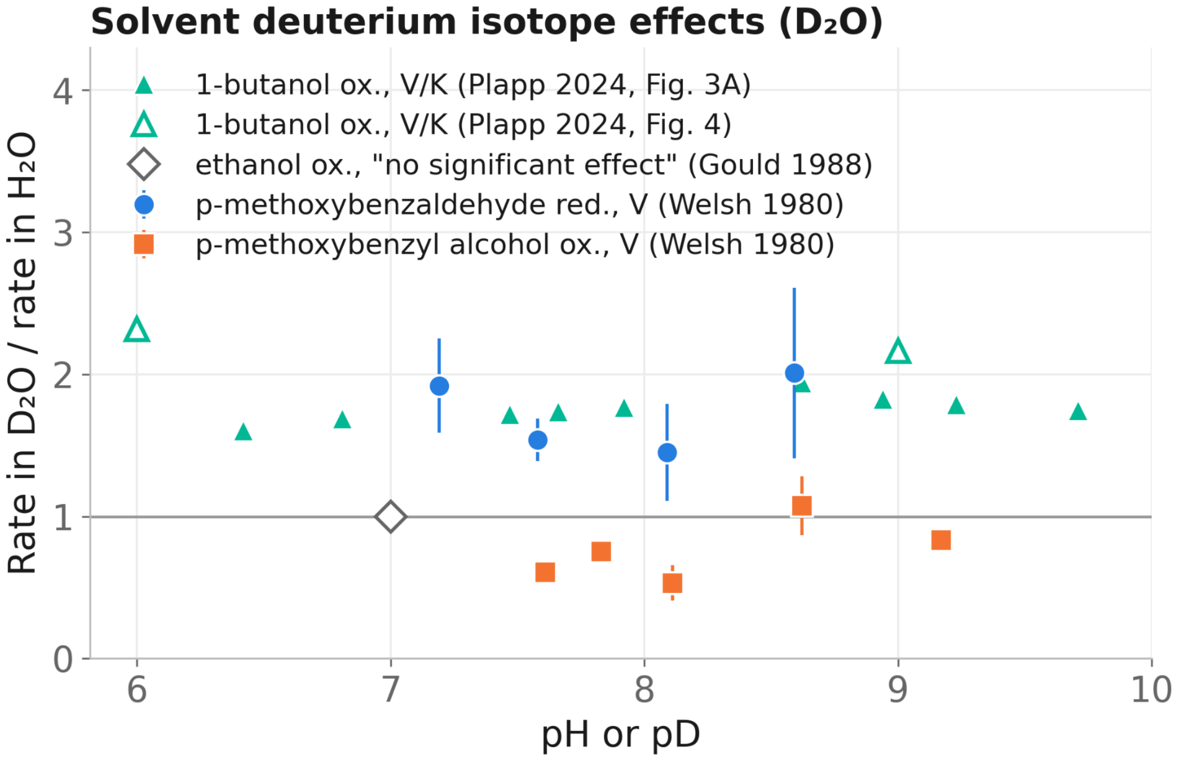


**Figure S14. Published solvent deuterium isotope effects ($D_2O/H_2O$ rate ratios and pL profiles) for yeast ADH across substrates.** Plotted markers and vertical error bars show reported rate ratios ($k_{H_2O}/k_{D_2O}$ or $V_{D_2O}/V_{H_2O}$, ± reported SE where given) relative to the dashed unity line (no isotope effect). While 1-butanol oxidation is 1.6–2.3-fold faster in $D_2O$ [3,4] and aromatic aldehyde reduction is 1.5–2.0-fold faster in $D_2O$ (using commercial enzyme where ~3% ADH2 may dominate [5,6]), ethanol oxidation has been tested at only one pH (7.0, no significant effect [3]) and acetaldehyde reduction in $D_2O$ has never been measured, justifying why $D_2O$ scaling is omitted from ADH1_Sc and prioritized as a key experimental gap for operando $^1H$ NMR workflows (**Main Table 8**). [typesetting note: 1.5-column width]

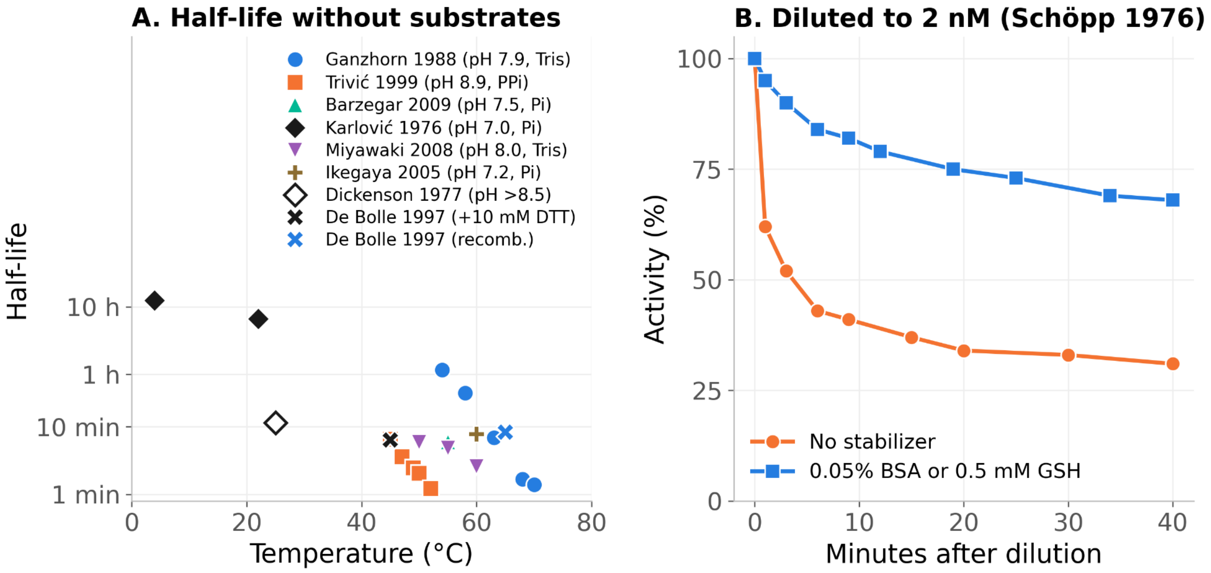


**Figure S15. Published yeast ADH1 thermal and dilution inactivation data across temperature, buffer, cofactor, and enzyme concentrations (enzyme_stability.csv).** At 2 nM without stabilizer, 57% of activity is lost in 6 min [7]. Between 50 and 55 °C, published half-lives differ by >10-fold across buffers and enzyme concentrations, $NAD^+$ stabilizes the enzyme [8], and 10 mM DTT destabilizes the tetramer [9]. Because no study measures working-enzyme inactivation rates at 25–37 °C despite rapid nanomolar dilution loss, ADH1_Sc omits a time-dependent inactivation term and users should verify stability with reference controls and Selwyn's test (Main Section 3.2). [typesetting note: 2-column width]

---

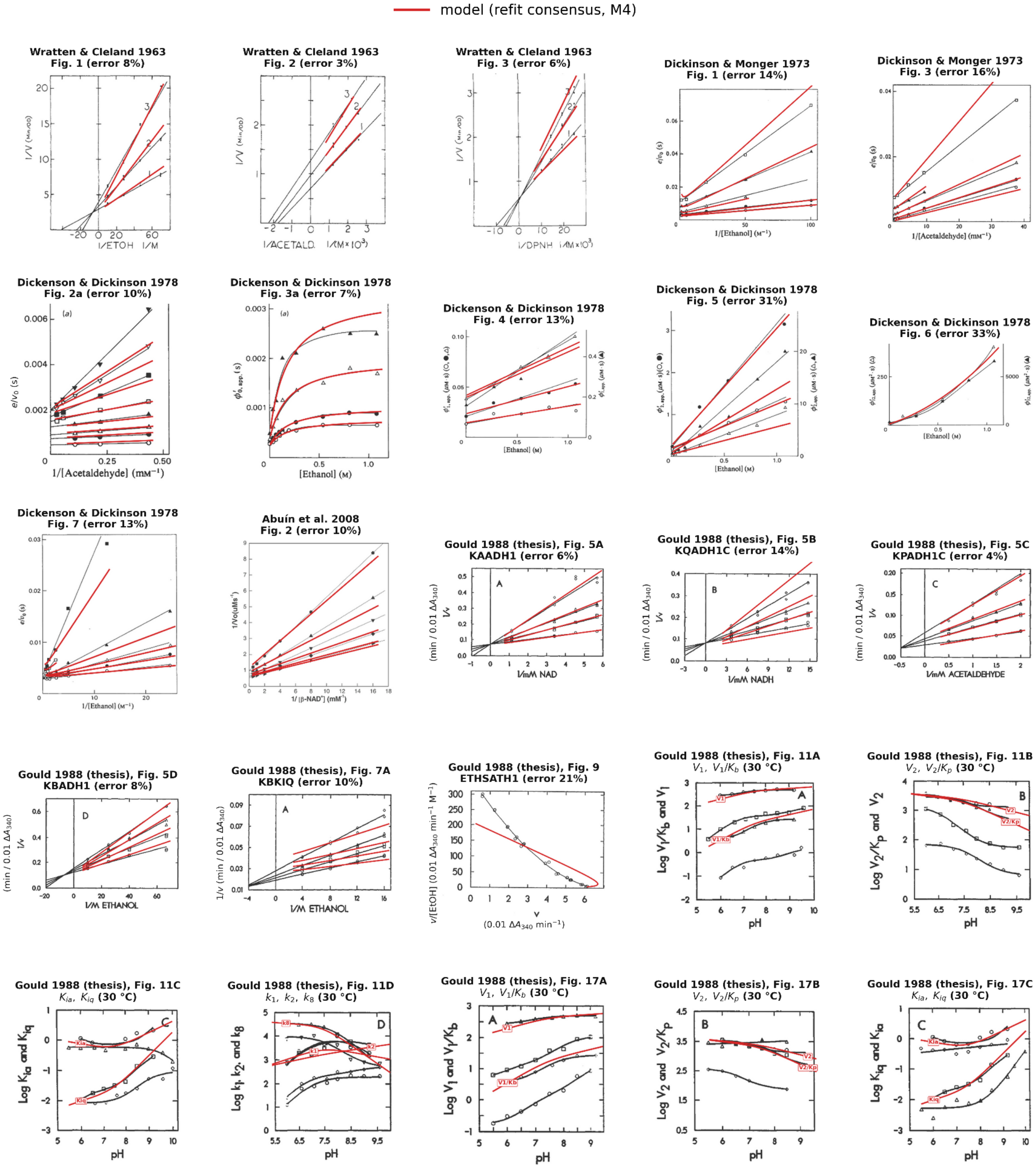



**Figure S13. Complete set of direct ADH1_Sc (M4, red curves) overlays projected onto original published and thesis figures across five studies.** Generated from analysis/06_global_refit/ and data/sources/*/calib/*.json. Rows 1–3 show the digitized literature panels used in the global inhibition refit: Wratten & Cleland (1963; Figs 1–3, 3–8% error), Dickinson & Monger (1973; Figs 1 and 3, 14–16% error), Dickenson & Dickinson (1978; Figs 2a, 3a, 4, 5, 6, and 7, 7–33% error), and Abuín et al. (2008; Fig. 2, 10% error). Rows 3–5 (last 13 panels): calibrated overlays on Gould's (1988) thesis figures: six unfitted raw-rate panels (Figs. 5A–D, 7A, 9; 4–21% error) and seven wild-type pH-profile panels (Figs. 11A–D, 17A–C, 30 °C; printed Arg-47 and Gln-51 mutant markers are not modeled). Together, these overlays show that one unified rate law reproduces primary rate curves across five laboratories and five decades with 3–16% error on most panels, while exposing remaining high-ethanol residuals on Dickenson & Dickinson Figs. 5–6 (extraction and calibration details in **Supplementary Text S8**).

On Gould's Fig. 9 (ETHSATH1, plotting v/[ethanol] vs. v from 2 mM to 1 M ethanol), the shallower red slope reflects the higher multi-lab consensus $K_b$ (26.1 mM) relative to Gould's K-phosphate + KCl buffer (~15–17 mM; Supplementary Table S7, D13), while the leftward hook at the bottom right reflects M4's empirical high-ethanol inhibition term ($K_{eb}$ = 874 mM) versus the modest substrate activation observed in Gould's experiment. This divergence reflects an unresolved conflict in the literature over how yeast ADH1 behaves above 200 mM ethanol (Supplementary Table S7, D14; Main Table 8). [typesetting note: 2-column width]

### Supplementary Tables

#### Table S2. Parameter definitions for the full Figure 2A King–Altman rate law (Eqs. 6–9)

Companion to **Main Table 2** (which covers the 5-species Ordered Bi-Bi core of **Figure 2B** and Eqs. 3–5). Retaining the $EA_{open} \rightleftarrows EA_{closed}$ domain-closure isomerization ($k_{15}/k_{16}$), the minor ethanol-first EB branch ($k_{11}$–$k_{14}$), and the proposed abortive EQB complex ($k_{17}/k_{18}$) in **Figure 2A** yields the additional numerator and denominator terms in Eqs. 6–9 (verified symbolically in analysis/05_elementary_vs_ss/verify_cleland_algebra.py; algebraic derivation in **Supplementary Text S8.8**).

| Figure 2A Feature | Eqs. 6–9 Symbol / Term | Elementary-Step Definition (Figure 2A) | Effect When Omitted (Fig. 2B / Eqs. 3–5) |
| --- | --- | --- | --- |
| EA domain-closure isomerization ($k_{15}/k_{16}$) | Absorbed into $V_2$, $K_a$, $K_{ia}$ | $EA_{open} \rightleftarrows EA_{closed}$: $K_{iso} = k_{15}/k_{16}$; $V_1 \cdot K_{ia}/(E_t \cdot K_a) = k_2k_{15}k_{16}/[(k_2+k_{15})(k_{15}+k_{16})] < V_2/E_t \le k_2k_{16}/(k_2+k_{16})$ | Collapses $EA_{open}$ and $EA_{closed}$ into one EA state; imposes strict $k_2 > V_2$ bound (Supplementary Text S8.8) |
| Minor EB escape factor (numerator) | $(1 + B / K_{esc})$ | Under rapid EB equilibration ($k_{12} \gg k_{13}A$), $K_{esc} = k_{12} \cdot k_2/(k_{11} \cdot k_{14})$ (general King–Altman form preserves equilibrium) | Sets $k_{11} = k_{14} = 0 \rightarrow K_{esc} \rightarrow \infty$; factor reduces to 1 |
| Minor EB high-ethanol plateau ($V_2$, $B \rightarrow \infty$) | $k_{14} / k_2$ (via $K_{esc}$ / $K_{esc}'$) | As $B \rightarrow \infty$, $V_2(B \rightarrow \infty) = k_{14}$; because $k_4 \gg k_2$, ~2–3% minor-branch flux ($k_{14}/k_4$) still yields ~25% $V_2$ plateau ($k_{14}/k_2$) | Eliminates partial ethanol inhibition; ethanol inhibits $V_2$ completely |
| Minor EB denominator factor | $(1 + B / K_{esc}')$ on EB-linked terms | Adds $B^2$-dependent terms in the steady-state denominator coupling $\varphi'_0$ and $\varphi'_2$ curvature at high ethanol (M4_KA in Main Table 7) | Replaced in ADH1_Sc (Eqs. 10–12) by decoupled empirical $K_{ib2}$ and $K_{eb}$ |
| Abortive EQB complex ($k_{17}/k_{18}$) | $(1 + B / K_{IB})$ on Q, BQ, and $f_{EQ} \cdot AB$ | $K_{IB} = k_{18}/k_{17}$ (true dead-end dissociation constant of E·NADH·ethanol); $f_{EQ} = V_1 \cdot K_q/(V_2 \cdot K_{iq}) = V_1/k_7 \approx 0.70$ is EQ's share of AB | Sets $k_{17} = 0 \rightarrow K_{IB} \rightarrow \infty$; factor reduces to 1 (no abortive EQB) |
| Product-inhibition | $H_2/K'eq$, $H_3/K'eq$ | Strict 4-species Ordered Bi-Bi | Supplementary Text S8.8 |

| | | | |
|---|---|---|---|
| Haldane identities | (Supplementary Text S8.8) | requires $(V_1/V_2)^2 \cdot K_{ip} \cdot K_q/(K_a \cdot K_{ib}) = K'_{eq}$ and $K_{ip} \cdot K_{iq}/(K_{ia} \cdot K_{ib}) = K'_{eq}$; Figure 2A relaxes both via $k_{11}$–$k_{18}$ | quantifies deviations from minimal 4-species identities |

#### Table S6. Literature quality tiers (A, B, C) and compiled assay conditions overview (data/summary/assay_conditions.csv)

| Tier | Count | Sources (ref_id) | Selection Rationale |
|---|---|---|---|
| Tier A | 7 | Dickenson & Dickinson 1975a (ADH010), 1977 (ADH026), 1978 (ADH377); Gould 1988 (ADH375); Gould & Plapp 1990 (ADH067); Plapp et al. 2023 (ADH351), 2024 (ADH357) | Primary wild-type ethanol/acetaldehyde steady-state pH, temperature, or product-inhibition datasets passing Haldane checks within 1.2–3-fold. |
| Tier B | 24 | Hayes & Velick 1954 (ADH001), Wratten & Cleland 1963 (ADH003), Müller-Hill & Wallenfels 1964 (ADH373), Dickinson & Monger 1973 (ADH008), Dickinson 1974 (ADH379), Dickenson & Dickinson 1975b (ADH011), Karlović 1976 (ADH020), Schöpp & Aurich 1976 (ADH022), Leskovac 1978a/b (ADH033/034), Dickinson & Dickenson 1978 (ADH374), Welsh 1980 (ADH381), Cook & Cleland 1981a–c (ADH382–384), Ganzhorn 1987 (ADH057), Hasinoff 1987 (ADH060), Ganzhorn & Plapp 1988 (ADH064), Goldberg 1993 (ADH385), Rogniaux 2001 (ADH111), Pal 2009 (ADH190), Raj 2014 (ADH245), Plapp 2016 (ADH264), Guntupalli 2021 (ADH320) | High-value specialized sources ($K_{eq}$, direct binding, mechanism, stoichiometry, structure, isotope effects, *S. carlsbergensis*); four independent Tier B papers (ADH001, ADH003, ADH022, ADH060) contribute $K_m/K_i$ values to the fit. |
| Tier C | 26 | Nygaard & Theorell 1955 (ADH380), Klinman 1972/1975/1976 (ADH007/015/021), Dickenson 1976 (ADH018, Zn-deficient), Dove & Tsai 1976 (ADH019), Wills & Jörnvall 1979 (ADH035, sequence), Mazid & Laidler 1982 (ADH043), Yamazaki 1984 (ADH050), Murali & Creaser 1986 (ADH053), Suarez 1987 (ADH062), Creaser 1990 (ADH066), Fan 1991/1999 (ADH071/099), Green 1993 (ADH079), Leskovac 1998/2002 (ADH097/114), Trivić 1999 (ADH376), Park 2005 (ADH136), Abuin 2008 (ADH162), Roston & Kohen 2010 (ADH199), Plapp 2013 (ADH233), Laadan 2014 (ADH242), Kim & Plapp 2019 (ADH299), Pal & Plapp 2021 (ADH328), Jacobi 2024 (ADH354) | Excluded from wild-type steady-state fitting due to severe rate outliers (4–17× low), mutant-only kinetics quoting wild type second-hand, missing temperature/units, crude lysates, or alternate enzyme forms. |

*The complete 57-study assay-conditions and grading table is provided in the repository as data/summary/assay_conditions.csv (alongside data/screening/paper_quality.csv with citation counts and screening notes). Each row is keyed by a consistent ref_id primary key (matching goldberg_keq.csv, existing_models.csv, constants.csv, and ADH_merged_references.csv for clean table joins) and tabulates citation, quality grade (A/B/C), laboratory, enzyme source, wild-type vs. mutant scope, reaction directions, substrates, temperature (°C), pH range, buffers, ionic strength (M), active-site turnover convention, kinetic mechanism fitted, internal consistency check, and model use.*

##### Table S4. Cross-validation of pH-profile curve forms (pH_curve_choice.csv)

| pH Curve Form | Typical Fold Error (One pH Point Left Out) | Typical Fold Error (pH < 6.3 or > 8.8 Left Out) | Selected? |
| --- | --- | --- | --- |
| Straight line (linear in pH) | 1.52× | 1.75× | No |
| Quadratic polynomial | 1.43× | 1.51× | No |
| Cubic polynomial | 1.44× | 1.99× | No (poor boundary extrapolation) |
| **Natural cubic spline, 3 knots (6.2, 7.4, 8.8)** | **1.43×** | **1.49×** | **Yes (best interior & boundary performance)** |
| Natural cubic spline, 4 knots | 1.44× | 1.62× | No |
| Natural cubic spline, 5 knots | 1.44× | 1.76× | No (overfits) |

##### Table S9. Constant-level hierarchical fit vs. rebuilt global rate-level fit (rate_level_fit.csv)

| Paper Left Out | Rates: Typical Error (Constant Fit) | Rates: Typical Error (Global Rate Fit) | $K_m$ & $K_i$: Typical Error (Constant Fit) | $K_m$ & $K_i$: Typical Error (Global Rate Fit) |
| --- | --- | --- | --- | --- |
| Gould 1988 [3] | 1.13× | 1.13× | 1.6× | 2.0× |
| Gould & Plapp 1990 [10] | 1.06× | 1.06× | 1.4× | 1.4× |
| Plapp 2023/2024 [4,11] | 1.25× | 1.19× | 1.4× | 1.7× |

*Conclusion: Published papers agree substantially better on reaction velocities (6–25%) than on individual kinetic constants (40–60%) due to compensating $K_m/K_i$ covariance; rebuilding synthetic rate data sets from published constants adds no new information beyond hierarchical constant fitting.*

##### Table S3. Audit of existing published yeast ADH1 kinetic models (data/summary/existing_models.csv)

| Model | Repository / Source | $K_a$ (mM) | $K_b$ (mM) | $K_{ia}$ (mM) | $K_p$ (mM) | $K_q$ (mM) | $K_{iq}$ (mM) | $K_{ip}$ (mM) | $K_{ib}$ (mM) | $K'_{eq}$ (ox) | Implied $V_2/V_1$ |
| --- | --- | --- | --- | --- | --- | --- | --- | --- | --- | --- | --- |
| Consensus (pH 7.3, 30 °C) | ADH1_Sc (M4 refit) | 0.153 | 26.1 | 0.635 | 1.20 | 0.111 | 0.0246 | 5.37 | 49.6 ($K_{ib2}=181$, $K_{eb}=874$) | $2.81 \times 10^{-4}$ | 6.41× |

| | | | | | | | | | | | |
|---|---|---|---|---|---|---|---|---|---|---|---|
| [10] | ADH1_Gould1990.ant | 0.160 | 21.0 | 0.950 | 0.74 | 0.094 | 0.031 | 1.5 | 120 | $2.30×10^{-4}$ | 5.00× |
| [12] (pH 7.05, 25 °C) | ADH_Scer_Dickenson1975 | 0.108 | 26.0 | 0.270 | 0.84 | 0.084 | 0.013 | ∞ | ∞ | $1.69×10^{-4}$ | 9.23× |
| Teusink 2000 [13] | BIOMD0000000064 | 0.170 | 17.0 | 0.920 | 1.11 | 0.110 | 0.031 | 1.1 | 90 | $6.90×10^{-5}$ | 31.89× |
| Pritchard & Kell 2002 [14] | BIOMD0000000172 | 0.170 | 17.0 | 0.920 | 1.11 | 0.110 | 0.031 | 1.1 | 90 | $6.90×10^{-5}$ | 31.89× |
| Conant & Wolfe 2007 [15] | BIOMD0000000176 | 0.170 | 17.0 | 0.920 | 1.11 | 0.110 | 0.031 | 1.1 | 90 | $6.90×10^{-5}$ | 31.89× |
| Bruck et al. 2008 [16] | MODEL1011010000 | 0.170 | 17.0 | 0.920 | 1.11 | 0.110 | 0.031 | 1.1 | 90 | $6.90×10^{-5}$ | 31.89× |
| van Eunen 2012 [17] | MODEL1403250001 | 0.170 | 17.0 | 0.920 | 1.11 | 0.110 | 0.031 | 1.1 | 90 | $6.90×10^{-5}$ | 31.89× |
| Smallbone 2013 / Messiha 2013 [18,19] | MODEL1303260014 / BIOMD0000000503 | 0.170 | 17.0 | 0.920 | 0.4622 | 0.110 | 0.031 | 1.1 | 90 | $6.90×10^{-5}$ | 13.28× |
| Hynne 2001 [20] | BIOMD0000000061 | – | – | – | 0.71 | 0.100 | – | – | – | 0 (irrev.) | ∞ |
| Leskovac 2002 (Table 4) [21] | Unpublished KINSIM/FITSIM | 0.109 | 21.7 | 0.300 | 0.90 | 0.096 | 0.0138 | – | – | $7.25×10^{-5}$ | 7.84× |

#### Table S16. Buffer inventory across the audited yeast ADH1 studies, sorted by frequency of use (total papers descending)

| Buffer | Approx $pK_a$ | pH Used | Total Papers (of 57) | Grade A (of 7) | Compatibility with Acetaldehyde | Key Practical Notes & Standardized Assays |
|---|---|---|---|---|---|---|
| Phosphate | 7.2 | 5.9–9.5 | 25 | 3 | Safe | Best-studied reference buffer (also used for enzyme dilution in the Sigma-Aldrich QC ADH assay); weak buffering above pH 8 |
| Phosphate + KCl | 7.2 | 7.3 | 15 | 2 | Safe | Iowa reference (83 mM K-phosphate + 40 mM KCl, chosen as a physiological yeast-like buffer); slightly lower $K_b$ |
| Pyrophosphate / Pyrophosphate + phosphate | 6.7, 9.4 | 5.5–9.2 | 14 | 5 | Safe | Sigma-Aldrich QC ADH assay (50 mM Na-pyrophosphate, pH 8.8; [22]); single wide-pH buffer; chelates $Zn^{2+}$/$Mg^{2+}$ weakly; weakest near pH 8 |

| | | | | | | |
|---|---|---|---|---|---|---|
| Carbonate | 10.3 | 8.5–10.7 | 10 | 5 | Safe | Used above pH 9.2; pH drifts with atmospheric $CO_2$ exchange |
| Tris | 8.1 | 7.2–10.2 | 9 | 0 | Caution at high pH (adduct; untested at pH 7–8) | Complete loss of acetaldehyde carbonyl absorbance seen in excess Tris at pH 10 [23], where Tris is ~99% unprotonated; magnitude at pH 7–8 is unmeasured (possible practical compromise in multi-enzyme cascades with acetaldehyde controls). Widely used as an ADH diluent/stability buffer [8,24] and can aid stability in some preparations; $dpK_a/dT \approx -0.03\ °C^{-1}$; reported weak ADH substrate (possibly trace alcohol contamination; B. V. Plapp, personal communication) |
| Glycine (incl. PPi + glycine) | 9.8 | 8.5–11.0 | 7 | 2 | Keep ≤10 mM (adduct) | Forms UV-absorbing adduct with acetaldehyde [25] (minor at ≤10 mM); used with pyrophosphate/semicarbazide in standardized ethanol assays |
| TAPS | 8.4 | 8.0–9.1 | 6 | 0 | Possibly slight (hindered) | Used for crystallization [26] and mutants; Good's-buffer trace alcohol risk (run enzyme + $NAD^+$ blank; B. V. Plapp, personal communication) |
| Acetate | 4.8 | 4.5–5.9 | 4 | 2 | Safe | NADH degrades rapidly in acid; add NADH last |
| MES | 6.1 | 5.0–6.0 | 4 | 0 | Avoid (acetaldehyde interference + alcohol risk) | Used for mutants and 2-propanol; no wild-type ethanol/acetaldehyde data yet; reported acetaldehyde interference [27] and Good's-buffer trace alcohol risk (B. V. Plapp, personal communication) |
| CHES / CAPSO / CAPS | 9.3–10.4 | 8.8–11.0 | 4 | 0 | Uncertain (secondary amines) | Used with 2-propanol/acetone [28] and mutants |
| PIPES | 6.8 | 6.5–7.5 | 2 | 0 | Caution (trace alcohol contamination) | Minimal $dpK_a/dT$; no wild-type ethanol/acetaldehyde data yet; Good's buffers often contain trace alcohol contaminants (run enzyme + $NAD^+$ blank; B. V. Plapp, personal communication) |
| MOPS | 7.2 | 7.0 | 2 | 0 | Caution (trace alcohol contamination) | Used for mutants and thermal stability (less stabilizing than phosphate in [9,29]); no wild-type ethanol/acetaldehyde data yet; Good's buffers often contain trace alcohol contaminants (run enzyme + $NAD^+$ blank; B. V. Plapp, personal communication) |
| Pyrophosphate + glycine + | 9.4 | 7.9–9.0 | 2 | 0 | Ethanol oxidation only | Worthington / Bergmeyer / Iowa standard activity assay (and Sigma |

| | | | | | | |
|---|---|---|---|---|---|---|
| semicarbazide | | | | | | ethanol-quantification assay, pH 8.8–9.0); semicarbazide traps acetaldehyde to pull oxidation forward |
| Collidine | 7.4 | 6.85 | 1 | 0 | Safe (tertiary amine) | Pressure-insensitive pH; high-pressure assays [30] |

*Note: Total paper counts reflect unique sources among the audited kinetic/mechanistic studies in **Supplementary Table S6** (multi-pH studies appear in each buffer they used); Grade A counts reflect wild-type ethanol/acetaldehyde kinetic assays among Tier A sources (Plapp et al. [4,11] also used phosphate + KCl, MES, MOPS, TAPS, AMPSO, and a MES/Tris/AMP cocktail for active-site mutants).*

#### Table S7. Catalog of literature discrepancies, errors, and unresolved conflicts

| ID | Category | Description of the discrepancy | Treatment in this work |
|---|---|---|---|
| D01 | Thermodynamics | **eQuilibrator 2-fold $K_{eq}$ error**: equilibrator-api v0.6.0 (eQuilibrator 3.0) predicts $\Delta_r G'^{\circ}$ = 18.1 kJ $mol^{-1}$ ($K_{eq}$ ≈ 21 pM at 25 °C, I = 0.25 M) vs. Bäcklin's [31] Grade-A 19.7 kJ $mol^{-1}$ (11 pM), pulled down by NIST Grade-D points from Jee et al. (1989) [1] (0.1 M Tris, up to 1,500 bar; 200–700× too high; [2]). | Removed the 12 [1] points analytically from the eQuilibrator training weights, yielding 19.9 kJ $mol^{-1}$ ($K_{eq}$ = 10.3 pM at 25 °C, I = 0.25 M) as the model anchor, and reported the issue to eQuilibrator maintainers, who confirmed it is fixed in upcoming eQuilibrator 4.0 alongside entropy-based temperature scaling ($\Delta_r H^{\circ}$ = 37 ± 6 kJ $mol^{-1}$; E. Noor, personal communication; Main Section 2.1.2; Figure S1). |
| D02 | Thermodynamics | **eQuilibrator temperature scaling**: equilibrator-api holds $\Delta_r G^{\circ}$ constant at 25 °C and varies only RT, implying an apparent van 't Hoff enthalpy of ~70 kJ $mol^{-1}$ instead of the measured 47 kJ $mol^{-1}$. | Used eQuilibrator only for the 25 °C reference $K_{eq}$ and applied Burton's $\Delta H^{\circ}$ = 47 kJ $mol^{-1}$ in ADH1_Sc.ant; future versions should compare against eQuilibrator 4.0's 37 ± 6 kJ $mol^{-1}$ estimate once released (Main Section 2.1.3; **Figure 1A**). |
| D03 | Thermodynamics | **Reaction enthalpy $\Delta H^{\circ}$ conflict**: Bäcklin (1958) [31] derived $\Delta H^{\circ}$ ≈ 30 kJ $mol^{-1}$, vs. Burton (1974) [32] 46.9 ± 1.0 kJ $mol^{-1}$, Brattlie (1983) [33] calorimetry 49.8 kJ $mol^{-1}$, and formation enthalpies. Burton's buffer-correction hypothesis is unsupported by Bäcklin's text; progressive acetaldehyde/NADH loss during sequential heating is a plausible untested cause. | Adopted $\Delta H^{\circ}$ = 47 kJ $mol^{-1}$ (reasonable range 44–50 kJ $mol^{-1}$) and excluded Bäcklin's 30 kJ $mol^{-1}$ temperature slope (Section 2.1.3; Fig. 1). |
| D04 | Thermodynamics | **Apparent Haldane pH drift & Bäcklin unprinted pH**: Earlier studies appeared to show a ~3-fold drop in Haldane $K_{eq}$ from pH 7 to 9; separately, Bäcklin (1958) [31] computed $K_{eq}$ using measured pH values not printed in Tables 1–6. | Verified that Plapp et al. (2023, 2024) [4,11] wild-type supplements yield a pH-invariant Haldane $K_{eq}$ (10–18 pM, constant within 25–60% error); fixed $K_{eq}$ thermodynamically across pH and fitted Bäcklin's printed $K_{eq}$ rather than recalculating from unprinted pH (Sections 2.1.1, 2.1.3). |
| D05 | Isozyme & preparation | **Enzyme primary sequence identity**: Commercial crystalline yeast ADH is *S. carlsbergensis* ADH1 | Kept *S. carlsbergensis* ADH1[6] out of the *S. cerevisiae* fit as a held-out check |

| | | | |
|---|---|---|---|
| | | (V59T, Q128E, Q148E, I152V in UniProt P00330 numbering; V58T, Q127E, Q147E, I151V in mature numbering) containing ~3% ADH2 [6], which supplies ~75% of benzyl-alcohol activity and confounds aromatic/$D_2O$ studies [5,34–36]. | (1.43× typical difference on ethanol/acetaldehyde), documented sequence identity in **Main Table 1**, flagged commercial aromatic-substrate studies as ADH2-confounded, and noted that future precision studies should use purified recombinant S. cerevisiae ADH1 (Main Section 1.2). |
| D06 | Isozyme & preparation | **Active-site stoichiometry & $\Delta\varepsilon_{293}$ uncertainty**: Turnover numbers use 2 sites/tetramer (Hull; [37]), 2.7 sites [7], 4 subunits total protein [38–40], per tetramer [41,42], 100/300 U $mg^{-1}$ rescaling (Klinman; Welsh), or 50–90% titrated sites (Iowa). Published $NAD^+$–pyrazole $\Delta\varepsilon_{293}$ spans 9 [3], 10.9 [43], and 12 $mM^{-1}$ $cm^{-1}$ [26]; [44] (±15% on all $k_{cat}$; reflecting uncharacterized inactive-protein fractions, concentration and pipetting error, reference-cuvette matching, and baseline corrections, with 10 $mM^{-1}$ $cm^{-1}$ proposed as a practical working value until orthogonally calibrated; B. V. Plapp, personal communication). | Anchored consensus rates to Iowa $NAD^+$–pyrazole titrated sites, fitted a single 1.9-fold scale factor for Hull rate quantities, excluded untitrated V values from rate regression, and flagged unified titration / $\Delta\varepsilon_{293}$ calibration as an open experiment (Section 2.4.1; Main Table 8). |
| D07 | Isozyme & preparation | **Non-standard enzyme preparations**: Dickenson & Dickinson (1976) [45] characterized a distinct ~72 kDa zinc-deficient enzyme form; Laadan et al. (2014) [46] assayed crude yeast lysates. | Graded Tier C and excluded from wild-type consensus parameterization; shown only in the all-sources comparisons (**Main Figures 4 and 7**; **Supplementary Table S6**). |
| D08 | Isozyme & preparation | **Subunit asymmetry vs. symmetry & target-size mismatch**: X-ray structures [26,47] show asymmetric open/closed pairs, whereas cryo-EM of *S. carlsbergensis* ADH1 [48] shows symmetric subunits and disputes the monomer-active radiation-inactivation claim of [49] (whose own text prints 67 ± 3 kDa vs. Fig. 3A 64 ± 3 kDa). | Treated the four active sites as kinetically equivalent and independent in the steady-state rate law (no cooperativity term supported by steady-state velocities); logged structural asymmetry as an open research question. |
| D09 | Isozyme & preparation | **Unmeasured working-enzyme inactivation at 25–37 °C & stability scatter**: Nanomolar ADH1 loses 57% activity in 6 min without stabilizer [7], 50–55 °C half-lives vary >10-fold across papers, 10 mM DTT dissociates tetramers ($T_{50}$ 58 → 38 °C; [9,29]), and zero inactivation rates exist for working enzyme at 25–37 °C. | Omitted an inactivation term from ADH1_Sc.ant (documented as a model limit), compiled stability data in enzyme_stability.csv and **Supplementary Figure S15**, and recommended BSA + EDTA + 1 mM 2-ME (or 0.2 mM DTT) plus Selwyn's test (Sections 3.1–3.2). |
| D10 | Methodological outliers | **Severe reduction-rate outliers**: Klinman (1975) [50] sits ~5-fold low on $V_2$ and ~2.4-fold low on $K_p$ (possibly reflecting rescaling to an assumed 300 U $mg^{-1}$ (~300 $s^{-1}$) ethanol standard without active-site titration, whereas the Iowa standard ethanol assay yields ~400 $s^{-1}$ (B. V. Plapp, personal communication), and 61–140 mM glycine buffer at pH ≥ 8.5; the origin of the ~2.4-fold lower $K_p$ even in phosphate at pH 7.2–8.1 remains unclear), while Klinman (1972) [34] (20% glycerol, rescaled to 100 U $mg^{-1}$, superseded by 1975) and Nygaard & Theorell (1955) [41] fall >10-fold below modern studies. | Graded Tier C and excluded from the consensus fit (retained in Figs. 4 and 7 for transparency; only [50] isotope ratios noted separately). |
| D11 | Methodological | **Untitrated total-protein $V_1$ underestimates &** | Excluded turnover numbers from the |

| | | | |
|---|---|---|---|
| | outliers | **omitted temperature**: Hayes & Velick (1954) [38], [40] (Creaser et al. 1990; 0.37× consensus $V_1$), and Abuín et al. (2008) [42] (per tetramer, assay temperature not stated) show low $V_1$ due to total-protein normalization, though normalized $K_m$ values agree. | consensus regression; retained Tier B $K_m/K_i$ values where conditions were defined [38] and assumed 25 °C with free enzyme scale when validating curve shape on [42] Fig. 2 (Sections 2.4.2, 2.5.1). |
| D12 | Buffer & reagent effects | **Acetaldehyde concentration uncertainty**: Only free acetaldehyde is a substrate [51] and ~58% is hydrated at 25 °C [25], yet no Tier A study standardized acetaldehyde enzymatically or corrected $K_p$ for hydration; Trivić et al. (1999) [52] Table 2 hydration constant appears inverted; Tris and >10 mM glycine form acetaldehyde adducts [25] and Tris is slowly oxidized [21]; slow acetaldehyde oxidation to acetate is reported at 2.3 $s^{-1}$ by [52] vs. absent in [53]. | Defined model $K_p$ explicitly on a total acetaldehyde basis (matching all source papers), excluded [51] single-turnover traces from steady-state refitting, noted slow acetate formation as negligible for initial-rate models, and flagged enzymatic standardization and hydration-corrected $K_p$ as an open experiment (Main Sections 2.5.2, 3.1–3.2, 4.1.2). |
| D13 | Buffer & reagent effects | **Confounded buffer, ionic strength, $K^+$ & lab effects ($V_2$ gap & $K_b/K_{ia}$ trade-off)**: Within the same lab near pH 7.2–7.3 (30 °C), $V_2$ = 1800 $s^{-1}$ in K-phosphate + KCl [10] vs. 2910 $s^{-1}$ in Na-pyrophosphate + phosphate [4] while $V_2/K_p$ agrees (2400 vs. 2600 $mM^{-1}$ $s^{-1}$). Phosphate + KCl also gives lower $K_b$ (17–21 mM) and higher $K_{ia}$ (0.9–1.3 mM) than pyrophosphate/Na-phosphate ($K_b$ 29–38 mM, $K_{ia}$ 0.45–0.74 mM), and zero wild-type ethanol/acetaldehyde constants exist in Good's buffers. Specific anion and ionic-strength effects ($Cl^-$, PPi, $SO_4^{2-}$, known in horse liver ADH) have not been systematically tested in yeast ADH1, and K-phosphate + KCl is preferred by the Iowa group as a more physiological buffer (B. V. Plapp, personal communication). | Included no explicit buffer-ion term because no consistent effect exceeds ~1.5× and variables are confounded across studies; captured inter-study spread in the 95% confidence ranges (Table 5) and proposed a controlled 2×2 factorial + Good's-buffer test (Main Section 2.4.3; Main Table 8; **Supplementary Figure S12**). |
| D14 | Mechanistic conflicts | **Effect of high ethanol concentrations on kinetics (>200 mM)**: Modest substrate activation during ethanol oxidation above 200 mM is reported by [43] and [10] but absent up to 1 M in [53]. For acetaldehyde reduction, [54] observed partial inhibition plateauing near ~0.25× $V_2$, whereas Iowa models fitted complete inhibition at lower ethanol. | Incorporated partial ethanol inhibition ($K_{ib}$, $K_{ib2}$, plus pH slope on $K_{ib}$) and a phenomenological high-ethanol term ($K_{eb}$ = 874 mM) via global refitting (M4 in ADH1_Sc.ant); omitted unverified high-ethanol activation (Sections 2.2.1, 2.5.1). |
| D15 | Mechanistic conflicts | **Kinetic $K_{ia}$ vs. direct-binding $K_d(NAD^+)$ & temperature-slope paradox**: Steady-state $K_{ia}$ (~640–950 µM) exceeds direct fluorescence $K_d$ (~300 µM; [55,56]) . Across temperature, kinetic $K_{ia}$ rises 15-fold from 15 to 43 °C (110 → 1670 µM; [12]) vs. only ~2-fold directly (200 → 390 µM, 0–41 °C; [56]). All steady-state Arrhenius data come from one baker's-yeast paper at pH 7.05 (pH × T independence untested). | Derived $K_{ia}$ dynamically via the Haldane relation to guarantee thermodynamic consistency, plotted [56] as an explicit held-out check in Fig. 6, documented temperature scaling of $K_{ia}$ as a known limitation, and proposed multi-temperature recombinant kinetics + direct binding (Sections 2.4.2, 3.1). |
| D16 | Mechanistic conflicts | **Primary $[4A\text{-}^2H]$NADH isotope effect on $V_2$**: Disagrees sharply across labs: 0.6–0.8 (inverse; [4]), ~1.0 [12], vs. 1.7–2.6 [50]. | Noted unresolved conflict ([50] is also a severe $V_2$ outlier, D10); did not constrain steady-state kinetics with primary KIEs and proposed a single-batch recombinant re-measurement (Main Table 8). |

| | | | |
|---|---|---|---|
| D17 | Mechanistic conflicts | **Solvent isotope effects ($D_2O$) missing or substrate-confounded**: Zero $D_2O$ measurements for acetaldehyde reduction; only one pH (7.0, no significant effect) for ethanol oxidation [3]; butanol oxidation is 2.3× faster in $D_2O$ [3,4] whereas aromatic alcohol oxidation shows little effect (1.2×; [5], possibly reflecting ~3% ADH2). | Excluded $D_2O$ scaling from ADH1_Sc.ant, summarized available $D_2O$ data in **Supplementary Figure S14**, and prioritized natural-substrate proton inventories in Main Table 8. |
| D18 | Mechanistic conflicts | **Obligatory ordered-mechanism coenzyme-release bound violations ($k_2 > V_2$, $k_7 > V_1$)**: Inverting steady-state constants reveals $k_2/V_2 < 1$ for [12] (0.39) and the unconstrained consensus (0.64). | Documented in Supplementary Text S8.8 and resolved algebraically by the **Figure 2A** $EA_{open} \rightleftarrows EA_{closed}$ isomerization (**Supplementary Text S8**); retained the steady-state rate law for routine low-[E] modeling and recommended elementary-step models when high [E] or transient kinetics matter. |
| D19 | Published model errors | **Teusink (2000) BioModels family $V_2/V_1 = 31.9$ distortion**: Teusink et al. (2000) [13] (BIOMD0000000064) and descendants pair [43] pH 7.3 constants with a pH 6.8 $K'_{eq}$ ($6.9 \times 10^{-5}$) in a single-$V_{max}$ equation, inflating $V_2/V_1$ to 31.9 (6.4× above Ganzhorn's 5.0). | Eliminated by retaining independent $V_1$ and $V_2$ and solving Haldane for $K_{ia}$ across pH and temperature; quantified the improvement in Sections 2.2.3 and 2.6 (Figs. 3 and 9). |
| D20 | Published model errors | **Smallbone et al. (2013) & Messiha et al. (2013) low $k_{cat,red}$**: MODEL1303260014 [18,19] pairs re-measured $k_{cat,red} = 176\ s^{-1}$ (~14–18× below consensus $V_2$) and $K_p = 0.4622$ mM with seven [43] constants, forcing implied $V_1 = 13.3\ s^{-1}$ ($V_2/V_1 = 13.3$). | Replaced Smallbone's constants with the multi-study consensus while preserving its Cleland Ordered Bi-Bi SBML framework (Sections 2.2.3–2.2.4, 2.6; **Table 3**). |
| D21 | Published model errors | **Complete ethanol inhibition & irreversibility in BioModels**: All BioModels Ordered Bi-Bi models use complete ethanol inhibition ($K_{ib}$ = 90–120 mM, predicting 9–13× drop at 1 M vs. measured 3.4×); [20] (BIOMD0000000061) is irreversible with zero product inhibition. | Replaced complete inhibition with partial ethanol inhibition ($K_{ib}$, $K_{ib2}$) plus $K_{eb}$ in ADH1_Sc.ant and benchmarked against both classes (Sections 2.2.3, 2.5–2.6; Figs. 3B and 9). |
| D22 | Published model errors | **Leskovac et al. (2002) Table 4 unverified elementary constants**: Main column of Table 4 in [21] cites 'unpublished results,' violates both obligatory ordered bounds ($k_7 = 388 < V_1 = 454\ s^{-1}$; $k_2 = 2100 < V_2 = 3850\ s^{-1}$), yields $K_{eq}$ 2.8× off from its own Tables 2–3, and misprints footnote c. | Excluded as a secondary/unverified parameter source; benchmarked in **Table 3** and Fig. 9 (108% RMS error) and contrasted with the primary [57] set (Section 2.4.4). |
| D23 | Printing & citation errors | **Misquoted wild-type $K_m$(NADH) in Kim & Plapp (2019)**: [58] prints wild-type $K_q$ = 190 µM citing [10], where the actual value is 94 µM. | Flagged secondary = yes in ADH_all_values.csv and used only the verified primary [10] value (94 µM). |
| D24 | Printing & citation errors | **Misquoted wild-type $K_m$(ethanol) in Fan et al. (1991) & Fan & Plapp (1999)**: [59] and [60] both attribute $K_b$ = 17 mM [43] to [10], which actually reports 21 mM (recomputing Haldane with 21 mM reproduces their printed 12 pM). [60] also prints $K_q$ = 0.095 (vs. 0.094 mM) and misprints column header $^{D}K1/K_a$ for $^{D}V1/K_a$. | Flagged all reprinted wild-type rows secondary = yes and used primary [10] values exclusively. |
| D25 | Printing & citation errors | **Swapped fold-change statement in Gould & Plapp (1990) abstract**: The abstract of [10] states H47R turnover fell 4-fold for ethanol | Extracted directly from the primary Results table rather than the abstract; wild-type constants unaffected. |

| | | | |
|---|---|---|---|
| | | oxidation and 6-fold for acetaldehyde reduction, whereas Results (p. 5465) and the data table show 6-fold for oxidation and 4-fold for reduction. | |
| D26 | Printing & citation errors | **10-fold internal contradiction in $K_i$(trifluoroethanol) within Plapp et al. (2016)**: Page 37 of [47] states both 2.8 mM and 0.28 mM on the same page (external evidence favors 2.8 mM). | Trifluoroethanol inhibition does not enter the ethanol/acetaldehyde model. |
| D27 | Printing & citation errors | **10-fold misprint of propan-1-ol $V_1/K_b$ & table errors in Leskovac et al. (2002)**: Propan-1-ol $V_1/K_b$ in Table 2 of [21] is off 10-fold; **Table 3** miscomputes composite entries (butan-2-one $V_2K_{iq}/K_q$, chloroacetaldehyde $V_2/K_p$); review misquotes secondary KIE (1.22 vs. 1.24) and mis-titles Dalziel's 1958 rate-equation paper [61] as a purification paper for Eq. 5. | Treated [21] strictly as a bibliography index (Rule 1, Section 4.1.2) and extracted all constants from primary papers. |
| D28 | Raw-data anomalies | **Gould (1988) rmg.std header unit typos and Fig. 5D block label**: In the [3] raw-rate archive, several experimental headers contain unit typos (µM mislabeled as mM, or ethanol in M), and overlay calibration shows thesis Fig. 5D displays block KBADH1 rather than the filename implied by its caption. | Resolved unit typos by cross-checking uninhibited $K_m$ values against Gould's thesis Table 10 and included only the 38 blocks matched to figures and tables in the final published thesis (mapping documented in data/sources/ADH375_Gould1988/Gould1988_rmg_raw_rates.csv and analysis/06_global_refit/extract_gould_rmg.py; Main Section 4.1.1; **Supplementary Text S8**). |
| D29 | Printing & citation errors | **Hayes & Velick (1954) Table III unit misprint & Table IV 10× row**: Table III of [38] misprints $NAD^+$ concentration units; in Table IV row [ADH] = 0.21 µM, printed concentrations compute to $K' = 0.149 \times 10^{-11}$ M vs. printed $1.49 \times 10^{-11}$ M (possible ethanol transcription error). | Verified against text/figures for Tier B $K_m$ extraction; excluded the erroneous concentration row and relied on [31] and corrected eQuilibrator for $K_{eq}$. |
| D30 | Printing & citation errors | **Plapp (2024) Figs 3A vs. 4 rate mismatch & Table 4 rate-equation assignment**: In [4], absolute rates differ 2–2.5-fold between Figs 3A and 4; Table 4's printed $K_1/K_2$ assignments contradict its footnote and do not directly reproduce the Fig. 3A $H_2O$ curve. | Used only the verified wild-type Supplement Table 4S steady-state constants (which satisfy Haldane across pH 6.7–9.2) and isotope ratios from Table 2. |
| D31 | Printing & citation errors | **Additional minor print/citation errors in secondary or mutant tables**: (a) [62] misquotes ADH3 $K_b$ = 17 mM ([43]: 12 mM) and prints 'sodium' vs. potassium phosphate; (b) [57] Table 2 heading prints 'pH 7.05 and 25 °C' though columns span pH 7.05–8.9 and Methods/Fig. 1 specify 17 °C; (c) [63] abstract says H44R decreases coenzyme affinity (contradicting table/text); (d) [64] Table 1 footnote a swaps $K_p/K_q$ labels and Eq. 4 prints linear $[H^+]$ for a log–pH slope; (e) [44] Table 2 prints $K_q$ (pM) (typo for µM); (f) [11] Table 7 prints butanol $V_1$/EtKb in $mM^{-1}$ $s^{-1}$ vs. $M^{-1}$ $s^{-1}$ in Table 6; (g) [40] and [65] contradict 10–100× on W93A mutant $K_m$. | Flagged in per-source extraction tables (data/sources/*/values.csv); none of these mutant or secondary rows entered the wild-type consensus fit. |

**Table S10.** Fitted pH-spline and Arrhenius temperature parameters of the consensus model (shared core of ADH1_Sc and ADH1_Sc_constants_only, reference pH 7.3 and 30 °C; knots at pH 6.2, 7.4, and 8.8; results/fit_coefficients.csv).

| Quantity (units: mM, s) | Intercept $a_0$ ($\log_{10}$) | Linear pH slope $a_1$ | Spline curvature $a_2$ | Apparent Energy E (kJ $mol^{-1}$, ±8–12 SE) |
| --- | --- | --- | --- | --- |
| $V_1$ ($s^{-1}$) | 2.584 | +0.2465 | −0.1310 | 67.0 |
| $V_1 / K_a$ ($mM^{-1} s^{-1}$) | 3.400 | +0.3605 | −0.4018 | −2.2 |
| $V_1 / K_b$ ($mM^{-1} s^{-1}$) | 1.168 | +0.5139 | −0.2131 | 39.7 |
| $V_2$ ($s^{-1}$) | 3.391 | −0.0848 | −0.0989 | 48.0 |
| $V_2 / K_q$ ($mM^{-1} s^{-1}$) | 4.346 | −0.0782 | −0.4974 | 6.2 |
| $V_2 / K_p$ ($mM^{-1} s^{-1}$) | 3.313 | −0.1095 | −0.2070 | −23.3 |
| $K_{iq}$ (mM) | −1.609 | +0.2524 | +0.3562 | 51.8 |

### Supplementary Text S8. Computational, data-extraction, algebraic, and validation workflow

This section documents the computational, data-curation, algebraic, and validation workflow archived in the standalone multi-enzyme repository (github.com/dgolson-lab/consensus-enzyme-kinetics, under enzymes/ADH1_Sc/; licensing and BioModels accession MODEL2612160001 in Main Section 4.3). Core analyses and figures reproduce from a single entry point (python enzymes/ADH1_Sc/run_all.py), and all Antimony models (consensus and published comparison models; Rizzi et al. 1997 is audited in **Table 3** only) and SBML Level 3 Version 2 files are validated automatically in Tellurium by python enzymes/ADH1_Sc/models/verify_models.py.

#### S8.1 Literature screening, quality grading, and per-source data curation

Bibliographic records from UniProt (P00330), BRENDA (EC 1.1.1.1), OpenAlex, and backward citation chasing are archived under data/screening/ (ADH_merged_references.csv, BRENDA_EC1.1.1.1_Scerevisiae_references.csv, UniProt_P00330_ADH1_references.csv). Each full-text audited source is graded into Tier A, B, or C in data/screening/paper_quality.csv and data/summary/assay_conditions.csv (**Supplementary Table S6**). Per-source factual extractions are organized into individual source folders under data/sources/<ref_id>_<FirstAuthor><Year>/, each containing curated tabulated constants (values.csv) following the shared schema in templates/EXTRACTION_TEMPLATE.md, with consolidated cross-study tables stored under data/summary/ (assay_conditions.csv, ADH_all_values.csv, constants.csv, goldberg_keq.csv, equilibrator_adh_training_data.csv, enzyme_stability.csv, existing_models.csv; all keyed by consistent ref_id primary keys).

Each digitized figure CSV in data/sources/*/ preserves full two-stage provenance: (i) original chart-axis coordinates and labels (plot_x, plot_x_label, plot_y, plot_y_label) so extracted numbers can be checked directly against the source figure; (ii) separate standardized-unit columns (ethanol_mM, acetaldehyde_mM, NAD_mM, NADH_mM, rate, rate_units, or value/units); and (iii) an explicit conversion_note column documenting the algebraic transformation from chart coordinates to standardized units.

#### S8.2 Thermodynamic equilibrium audit and van 't Hoff scaling

Equilibrium measurements from Goldberg et al. (1993) [66] (data/summary/goldberg_keq.csv) and the equilibrator-api v0.6.0 (eQuilibrator 3.0) training set for KEGG reaction R00754 (data/summary/equilibrator_adh_training_data.csv and equilibrator_adh_estimation_report.csv) were audited in analysis/01_thermodynamics/ (compare_keq.py, make_fig1_keq.py, plot_equilibrator_outlier.py -> Main Figu**re 1, Supplementary Figure S1**, results/keq_comparison.csv). As detailed in Main Sections 2.1.2–2.1.3, analytic outlier removal ([1] points) yields the consensus 25 °C anchor ($K_{eq}$ = 10.3 pM at I = 0.25 M), consistent with Bäcklin's [31] Grade-A direct equilibria. Temperature scaling of $K_{eq}$ applies Burton's $\Delta H° = 47$ kJ $mol^{-1}$ [32].

#### S8.3 Hierarchical log-scale pH/temperature regression, cross-validation, and rate-level check

Curated wild-type constants (data/summary/constants.csv) were fitted jointly on a $\log_{10}$ scale in analysis/02_hierarchical_fit/ (fitlib.py, analyse.py -> **Main Figures 5–6**, **Supplementary Figure S11**, **Main Tables 4–5**, results/fit_coefficients.csv, parameter_ranges.csv, held_out_check.csv). Independent quantities ($V_1$, $V_1/K_a$, $V_1/K_b$, $V_2$, $V_2/K_q$, $V_2/K_p$, $K_{iq}$) were modeled with 3-knot natural cubic splines in pH (knots at pH 6.2, 7.4, and 8.8; linear extrapolation outside the outer knots), shared Arrhenius activation energies anchored to Dickenson & Dickinson (1975a) [12], a single shared $\log_{10}$ active-site convention scale factor for Hull rate quantities (estimated at 1.9-fold), and paper-level random offsets with Huber robust reweighting (threshold $2\sigma$, 40 iterations), while $K_{ia}$ was fixed identically by the Haldane relation using the corrected $K_{eq}$.

Alternative pH curve forms (linear, quadratic, cubic, and 3-, 4-, and 5-knot splines) were compared by leave-one-pH-point and extreme-pH (<6.3 or >8.8) cross-validation (choose_pH_curve.py -> **Supplementary Table S4**, results/pH_curve_choice.csv). To test whether fitting directly to synthetic reaction rates improved over constant-level regression, rate_level_fit.py (**Supplementary Table S9**, results/rate_level_fit.csv) rebuilt rate data sets across the three pH-profile series and scored leave-one-paper-out predictions. Wild-type sources were projected onto pH 7.3 and 30 °C and plotted before and after normalization in plot_all_sources.py and plot_unnormalized_sources.py (**Main Figures 4 and 7**, **Supplementary Figure S5**, results/all_sources.csv).

**Active-site scaling and held-out validation details (moved from main text Sections 2.4.1–2.4.3):** In fitlib.py, the active-site scale term enters as $\delta_{Hull} \cdot I_{rate}$, where $I_{rate} = 1$ exclusively for University of Hull turnover quantities ($V_1$, $V_2$, $V_1/K_a$, $V_1/K_b$, $V_2/K_q$, $V_2/K_p$; reported assuming 2 active sites per 141 kDa tetramer) and $I_{rate} = 0$ for all $K_m/K_i$ constants and Iowa titrated active-site rates (note that only the Hull and Iowa laboratories contribute turnover values to constants.csv; all other fitted studies contribute $K_m$ and $K_i$ values only). The estimated scale is $\delta_{Hull} = 0.2743$ $\log_{10}$ units (1.88-fold, aligning Hull turnover numbers to the Iowa titrated active-site convention). In the out-of-sample held-out literature check (results/held_out_check.csv), typical fold differences between measured and consensuspredicted constants are 1.19× for [43], 1.43× for [6] *S. carlsbergensis* ADH1, 1.49× for [56] (direct coenzyme binding), and 1.30–1.92× for [67], compared with 2.6–3.4× for the [50] outlier.

#### S8.4 Buffer, ionic strength, solvent isotope, and stability syntheses

Buffer and ionic-strength effects across normalized wild-type sources were evaluated in analysis/03_buffer_and_stability/compare_buffers.py (**Supplementary Figure S12**, results/buffer_effects.csv, results/direct_tests.csv). Ionic strength was calculated from reported buffer recipes when unstated, and log-linear slopes against ionic strength (0.1 to 0.25 M) were bootstrapped with 2,000 replicates; same-laboratory two-buffer comparisons (Iowa pH 7.3 phosphate + KCl vs. pyrophosphate; Hull pH 9.9 glycine/pyrophosphate vs. carbonate) were tabulated separately in results/direct_tests.csv. Thermal and dilution inactivation kinetics were aggregated in data/summary/enzyme_stability.csv and plotted in make_stability.py (**Supplementary Figure S15**). Solvent deuterium isotope effects ($D_2O$) were plotted in analyse.py using Plapp (2024) [4] digitized pL profiles and proton inventories (data/sources/ADH357_Plapp2024/) alongside [5] and [3] (**Supplementary Figure S14**).

#### S8.5 Extraction of Gould (1988) raw rates, figure digitization, and verification overlays

Wild-type ethanol/acetaldehyde initial-velocity datasets from R. M. Gould's original text archive (rmg.std, supplied by B. V. Plapp) were parsed with analysis/06_global_refit/extract_gould_rmg.py and mapped block by block to figures and tables in the final published 1988 PhD thesis (columns in_thesis and thesis_match in data/sources/ADH375_Gould1988/Gould1988_rmg_raw_rates.csv). Only the 38 thesis-matched wild-type blocks (non-deleted rates across pH 6.0–9.2 at 30 °C: 6 pH 7.3 thesis-figure blocks [Figs. 5A–D, 7A, 9 in wild_type_rates_pH7.3.csv], 5 pH 9.0 blocks [Table 6], 23 pH 6.0–9.2 blocks [Tables 10/19, Fig. 11], and 4 deuterated-NADH [NADD] control blocks [Table 18]) were used in all analyses. Header unit typos were resolved against thesis Table 10, points flagged *DELETE by Gould were excluded, and Gould's raw rates were never included in any inhibition or joint refit, serving as an unfitted curve-level rate test set (because Gould's published summary constants entered the Stage 1 core regression; rebuilding the core without Gould yields nearly identical rate errors, Main Section 2.5.1).

Scanned PDF pages were rendered at native scan resolution using PyMuPDF (https://github.com/pymupdf/PyMuPDF) (600 dpi for Biochemical Journal scans; 300 dpi for others). Axis tick marks were located by intensity profiles and fitted with least-squares affine pixel-to-data maps (typical calibration residuals <1 px; stored in data/sources/*/calib/*.json). Isolated markers were localized by morphological centroiding (~±1.5–2 px); overlapping markers or points lying on fit lines were read manually on 4–14× zoomed gridded crops and tagged in the notes column. For [42] Fig. 2 (PDF vector graphics), marker vertices and axis ticks were extracted directly from PDF drawing commands (calibration residual <0.006 axis units). Back-projection verification overlays (data/sources/*/overlays/*.png) re-plotted digitized CSV rows onto the cropped source panel from the stored coordinates and affine calibration, confirming zero unit, column, or panel-assignment mismatches.

#### S8.6 Published-model audit, elementary-step comparison, global inhibition refitting, and literature benchmarking

Existing BioModels and literature ADH1 models (data/summary/existing_models.csv; all comparison models consolidated in models/ADH1_Sc.ant) were benchmarked on implied $V_2/V_1$ ratio, high-ethanol inhibition up to 1.1 M ethanol, and Gould's 6 pH 7.3 thesis-figure datasets in analysis/04_existing_models/compare_existing_models.py (**Main Figure 3**, **Table 3**, **Supplementary Table S3**, results/model_benchmark_summary.csv). Direct comparison of the unconstrained 8-parameter steady-state Ordered Bi-Bi rate law against the 6-parameter minimal 8-step elementary-step mechanism on Gould's pH 7.3 thesis-figure rates (with $K_{eq}$ fixed at $2.81 \times 10^{-4}$, $V_1 = 360\ s^{-1}$, and one free enzyme scale per experiment) was performed in analysis/05_elementary_vs_ss/fit_elementary_vs_ss.py (Main Table 6, results/elementary_vs_ss_summary.csv, ADH1_Gould1988_elementary in models/ADH1_Sc.ant).

Global inhibition refitting and validation used analysis/06_global_refit/ (adhlib.py, predict_rate_datasets.py, fit_inhibition.py, fit_joint.py -> Main Table 7, results/inhibition_params.csv, inhibition_scores.csv, joint_scores.csv). The rate law evaluates Dalziel inhibition coefficients [54] (Figs. 3a, 4–6) on a 2 × 2 acetaldehyde/NADH data set at each ethanol concentration and tests nested inhibition variants (M1: $K_{ib}$, $K_{ib2}$, $K_{ip}$; M2: M1 + log-linear pH slope on $K_{ib}$; M3: M2 + uncompetitive $K_{si}$ on E·NADH; M4: M2 + phenomenological high-ethanol term $K_{eb}$ multiplying the three free-enzyme denominator terms [$K_{ia} \cdot K_b$, $K_a \cdot B$, $r \cdot K_q \cdot P$] by $1 + [\text{ethanol}]/K_{eb}$) using equal weight per panel, soft-L1 loss, weak 1-$\log_{10}$ priors, and leave-one-paper-out cross-validation across the digitized panels (excluding Dickenson Figs. 2b/3b replots, Müller-Hill & Wallenfels [51] hydration time courses, and Gould's unfitted raw rates). Because M4 outperformed both M0 and the full joint constants-plus-rates fit ($N_{eff}$ = 2, 5, 20) in leave-one-paper-out validation (15.6% vs. 16.3%) and on unfitted Gould rates (8.9% vs. 9.2%) without shifting core constants, M4 was adopted as ADH1_Sc. Direct overlays of M4 onto the original figure coordinate frames are presented in **Main Figure 8** (representative panels) and **Supplementary Figure S13** (all panels). Finally, analysis/07_model_matrix/model_dataset_matrix.py benchmarked ADH1_Sc, ADH1_Sc_constants_only, their strictly paper-left-out cross-validated variants, and six published model families across the literature benchmark datasets (**Figure 9**, results/matrix_by_dataset.csv, matrix_by_paper.csv).

#### S8.7 Executable Antimony/SBML models and automated validation

All Antimony models (the final consensus model ADH1_Sc, the Stage 1 constants-only core ADH1_Sc_constants_only, and published steady-state, BioModels, and elementary-step comparison models) are consolidated in one self-contained Antimony library (models/ADH1_Sc.ant), accompanied by SBML Level 3 Version 2 exports of the primary consensus models (models/ADH1_Sc.xml and models/ADH1_Sc_constants_only.xml), in consistent units (mM, s, °C, kJ $mol^{-1}$). Automated validation (models/verify_models.py) confirms in Tellurium that each Antimony and SBML Level 3 Version 2 file loads cleanly, simulates finite trajectories, round-trips to valid SBML, preserves parameter identity between shared core constants in ADH1_Sc and ADH1_Sc_constants_only, and yields zero net reaction flux ($|v| < 10^{-12}$) at Haldane equilibrium.

##### S8.8 Algebraic derivation of the Figure 2A EA-isomerization bound and high-ethanol limits

Companion to Main Section 2.4.4, verified symbolically in analysis/05_elementary_vs_ss/verify_cleland_algebra.py. Adding the $EA_{open} \rightleftarrows EA_{closed}$ domain-closure isomerization ($k_{15}/k_{16}$, **Figure 2A**) to the minimal Ordered Bi-Bi core yields the King–Altman steady-state ratio $V_1 \cdot K_{ia}/(E_t \cdot K_a) = k_2 k_{15} k_{16} / [(k_2 + k_{15})(k_{15} + k_{16})]$, which is strictly smaller than the upper limit on reverse turnover $V_2/E_t \leq k_2 k_{16} / (k_2 + k_{16})$. Observing $V_2 > V_1 \cdot K_{ia}/K_a$ (apparent $k_2/V_2 < 1$, such as 0.64 in the consensus or 0.39 in Dickenson & Dickinson 1975a) is therefore physically expected whenever $NAD^+$ binding triggers a conformational isomerization.

Extending the same King–Altman analysis to full **Figure 2A** (retaining both the minor ethanol-first EB loop $k_{11}$–$k_{14}$ and the proposed abortive EQB complex $k_{17}/k_{18}$; Eqs. 6–9 and Supplementary Table S2) yields two further mechanistic constraints. First, when EB equilibrates rapidly ($k_{12} \gg k_{13}A$), the steady-state numerator gains a factor $(1 + B/K_{esc})$ with limiting high-ethanol acetaldehyde-reduction turnover $V_2(B \rightarrow \infty) = k_{14}$; because $k_4 \gg k_2$, even a ~2–3% minor-branch flux ($k_{14}/k_4$) leaves a ~25% $V_2$ plateau ($k_{14}/k_2$). Second, dead-end EQB formation must multiply the Q, BQ, and EQ-fraction AB denominator terms (where $f_{EQ} = V_1 \cdot K_q/(V_2 \cdot K_{iq}) = V_1/k_7 \approx 0.70$) by $(1 + B/K_{IB})$. Matching uninhibited ethanol oxidation up to 1.93 M therefore forces $K_{IB} \geq$ 2.5–3.0 M, causing the mass-action Panel A rate law (M4_KA) to fit slightly worse than empirical M4 across high-ethanol panels (Main Table 7; Section 3.1).

Finally, the minimal 4-species Ordered Bi-Bi scheme imposes two product-inhibition Haldane identities beyond the primary equilibrium relation enforced in ADH1_Sc: $H_2 = (V_1/V_2)^2 \cdot K_{ip} \cdot K_q/(K_a \cdot K_{ib}) = K'_{eq}$ and $H_3 = K_{ip} \cdot K_{iq}/(K_{ia} \cdot K_{ib}) = K'_{eq}$. Whereas Ganzhorn et al. (1987) (whose Haldane $K_{ia}$ of 1.43 mM is 1.55-fold above their printed 0.92 mM, a mismatch inherited by the BioModels lineage) and Gould & Plapp (1990) stay within 0.9–1.8-fold of both identities, the constants-only consensus (M0) deviates 1.35- and 3.0-fold and the globally refitted M4 model deviates 6.8- and 15-fold (verified in verify_cleland_algebra.py), confirming that empirical high-ethanol constants ($K_{ib}$, $K_{ib2}$, $K_{ip}$, $K_{eb}$) absorb behavior beyond the minimal 4-species scheme while preserving equilibrium detailed balance.
